# AbRank: A Benchmark for Generalizable Antibody–Antigen Binding Prediction

**DOI:** 10.64898/2026.12.21.775929

**Authors:** Aurelien Pelissier, Chu’nan Liu, Akshay Nuthanapati, Yanjun Shao, Lilian Denzler, Andrew C.R. Martin, Brooks Paige, María R. Martínez

## Abstract

Accurate prediction of antibody–antigen binding affinity can guide therapeutic design and vaccine development. Yet fragmented datasets, measurement noise, heterogeneous assays and study-specific splits make it difficult to assess how well predictors generalize to unfamiliar antibodies and antigens. We introduce **AbRank**, a unified benchmark integrating 430,636 experimental measurements across 192 antigen groups and 851 structural scaffolds. Its ranking-based framework accounts for experimental uncertainty and encompasses three complementary tasks: affinity maturation, candidate selection (including generative binder verification), and transfer across assays and antibody formats. We find that relative performance depends on the novelty of the binding partners and the experimental objective. Controlling for antibody and antigen similarity between training and test data can reverse model rankings, while predictors that excel at ranking mutations can perform near chance when selecting binders from diverse libraries. Models trained on binding affinity (*K_d_*) also transfer poorly to neutralization potency (*IC*_50_) without assay-specific supervision. We envision AbRank as a common reference for developing and evaluating generalizable antibody–antigen binding predictors.

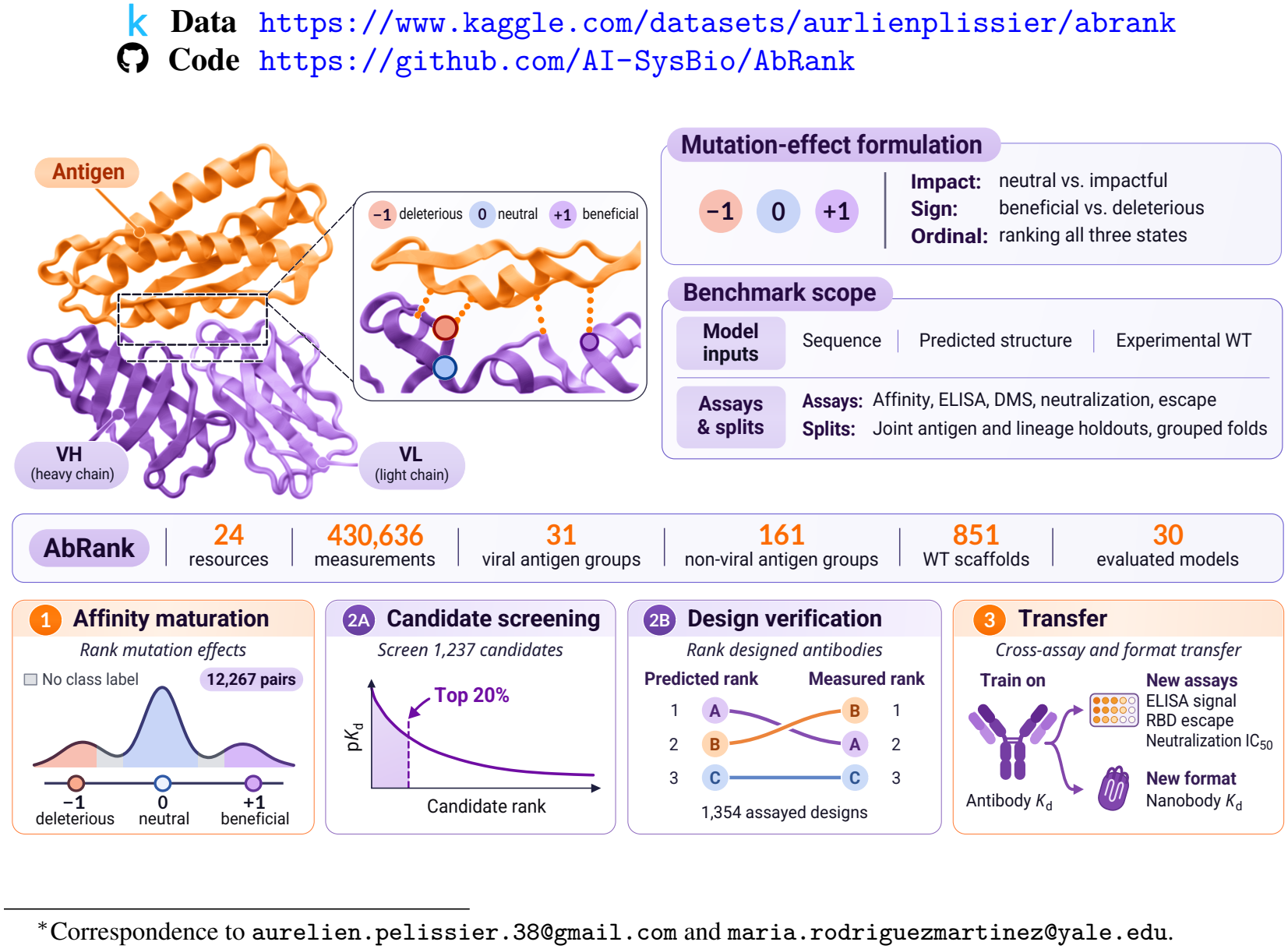

## 1 Introduction

Antibody engineering plays a central role in therapeutic development and diagnostics. In both the discovery of new antibodies and the optimization of existing ones, a major experimental challenge is identifying molecules with desirable binding properties from a vast sequence space. Machine learning can help prioritize which candidates to test, but its value depends on the ability to make reliable predictions for molecular systems that were not encountered during training.

Existing approaches differ in both their molecular representations and prediction objectives. Protein and antibody language models learn sequence representations from large collections of proteins [1–3], while structure-conditioned models use the geometry of a complex to capture interactions between the binding partners [4–7]. Some methods estimate binding affinity directly [8, 9], whereas others predict changes in affinity following a mutation [10–12]. The latter problem is particularly relevant to affinity maturation, but accurate prediction of local changes does not necessarily imply an ability to rank diverse antibody candidates. Similarly, the structural information used to evaluate a model may not be available when new molecules are being considered for experimental testing.

Many experimental decisions depend on relative binding preferences rather than absolute affinity. Yet measurement noise can obscure small effects, and equilibrium affinity (*K_d_*), neutralization potency (*IC*_50_), ELISA signals and mutational free-energy changes (ΔΔ*G*) describe distinct experimental quantities [13–15]. Reliable evaluation must respect both measurement resolution and assay identity.

The experimental literature provides a rich but fragmented foundation for developing such predictors. SKEMPI 2.0 and SAbDab link affinity measurements and mutations to molecular structures [16–18], while FLAb, AbBiBench, AbAgym and NbBench provide fitness landscapes, candidate panels and mutational scans [19–22]. These resources differ in their data curation, assay coverage and evaluation protocols (Supplementary Table S3). Moreover, study-specific train/test splits can retain related complexes or sequences across partitions, obscuring the distinction between interpolation and generalization [10, 12, 23–27]. This makes it difficult to compare methods across studies or establish their suitability for different experimental objectives.

### Our contribution

We introduce **AbRank**, a unified benchmark designed to bridge computational binding prediction and experimental antibody engineering. Rather than treating affinity prediction as a single regression or classification problem, we establish a common ranking-based framework that respects the experimental resolution and biological meaning of each assay. We curate measurements while preserving assay identity, introduce a three-state formulation for experimentally indistinguishable effects, and standardize protocols that control molecular similarity, training-set overlap and structural availability. By connecting affinity maturation, candidate selection across general and computational-design libraries, and cross-assay and molecular-format transfer, AbRank assesses complementary predictive capabilities within a common framework.

## 2 The AbRank benchmark

### 2.1 Dataset curation and biological coverage

AbRank brings together complementary sources of experimental evidence: structural and affinity archives provide broad coverage of molecular targets [16–18, 28], while high-throughput screens densely characterize individual binding landscapes [20–22]. Experimental studies of computationally designed antibodies further extend this coverage [29–32]. We curate 430,636 measurements from 24 resources, standardizing molecular sequences, harmonizing units and consolidating replicates while preserving assay identity and provenance (Supplementary Table S1).

The resulting collection spans 192 antigen groups of viral and non-viral origin. We define an antigen group by its molecular target rather than its exact sequence, grouping sequence variants of the same target while allowing separately assayed domains or peptides to have distinct designations. For example, the SARS-CoV-2 spike protein and its isolated HR2 peptide constitute distinct antigen groups.

Each task uses the subset of measurements with comparable readouts, sufficient coverage and the required molecular inputs. For structural comparisons, AbRank provides 851 parental wild-type (WT) scaffolds, including 340 experimentally resolved complexes, and predicted poses from AlphaFold 3 [33], Boltz-2 [34], Chai-1 [35] and Protenix [36]. Where experimental references exist, we assess both the accuracy of a predicted interface and its utility for ranking.

### 2.2 Ranking-based problem formulation

Although binding affinity prediction is commonly formulated as regression, many antibody-engineering decisions depend primarily on relative binding preferences: whether a modification improves binding or which candidates should be prioritized for experimental testing.

Even small sequence changes can substantially alter binding affinity, with experimental affinity maturation achieving improvements of several orders of magnitude [37, 38]. At room temperature, a binding free-energy difference of only 1.36 kcal/mol corresponds to a tenfold change in the dissociation constant. Conversely, many sequence changes produce effects that are indistinguishable from experimental variability. Predicting binding preferences therefore requires capturing both the impact and direction of affinity changes.

Let *x* = (*h, l, g*) denote an antibody–antigen complex, where *h*, *l* and *g* represent the heavy-chain, light-chain and antigen sequences, respectively, with *l* absent for single-domain antibodies. We define an assay-specific score *s*(*x*) oriented toward stronger binding or greater potency, with *s*(*x*) = 9 − log_10_(*K_d_* [nM]) for equilibrium affinity. For a pair on a common assay scale, let Δ*s* = *s*(*x*_1_) − *s*(*x*_2_). We assign the label

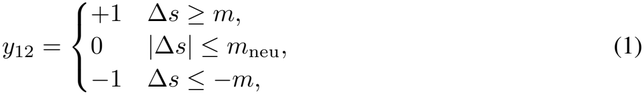

where *m*_neu_ *< m* are the neutral and impactful-effect margins. The sign compares *x*_1_ with *x*_2_, which can itself be a variant. Pairs with *m*_neu_ *<* |Δ*s*| *< m* receive no discrete label. Their measurements remain eligible for quantitative panels.

For concentration-based measurements (*K_d_*, *EC*_50_ and *IC*_50_), we adopt (*m*_neu_*, m*) = (0.30, 1.00), corresponding approximately to twofold and tenfold differences. Of 483 within-platform surface plasmon resonance (SPR) replicate summaries, 95.2% fall within the neutral margin. Neutrality denotes the resolution of this comparison. We specify margins for each readout in Appendix B.2 and assess sensitivity to the affinity margins on a separate set of panel comparisons (Supplementary Table S15).

### 2.3 Pair construction and sampling

A panel of *n* complexes can yield up to *n*(*n* − 1)*/*2 unordered comparisons. Exhaustive pairing would compound the concentration of measurements in a few targets (Fig. 1a). We therefore control how often each system contributes to training.

**Figure 1:**
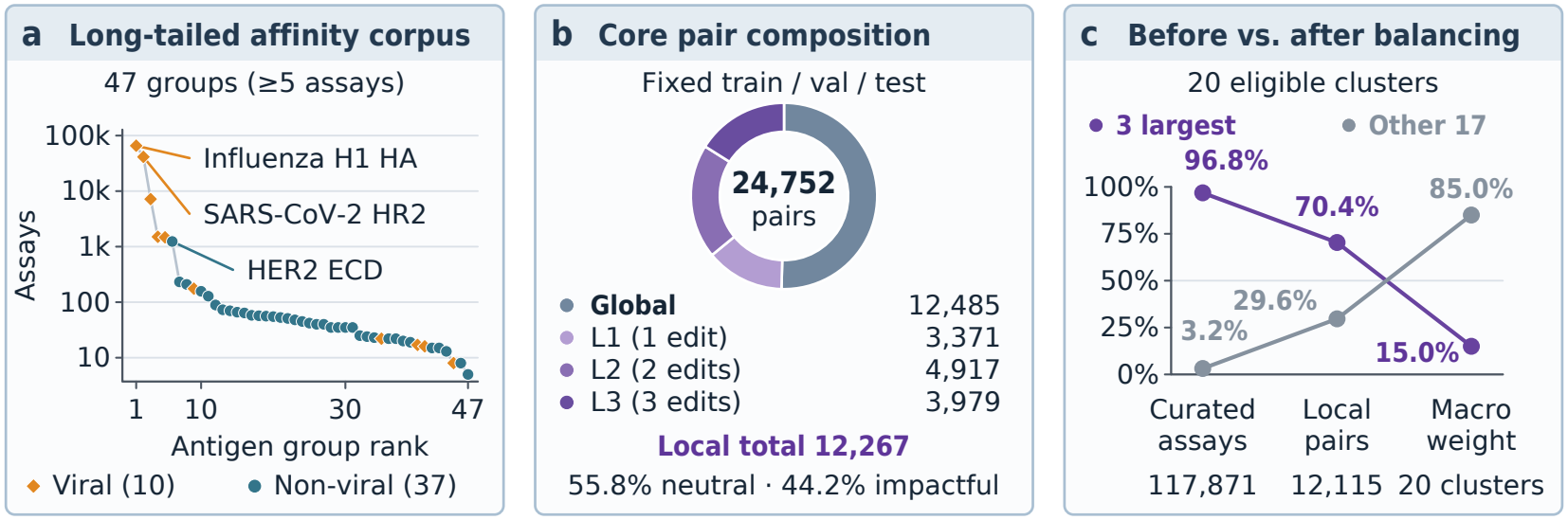
Antigen coverage, pair sampling and evaluation weights. **(a)** Paired-chain *K_d_* measurements for the 47 antigen groups with at least five observations, ranked by count (log scale). **(b)** Composition of Global and Local (L1–L3) pairs across the fixed training, validation and test partitions. Neutral and impactful fractions refer to Local pairs only. **(c)** Relative contributions of the three largest clusters by assay count and the remaining clusters, among the same 20 clusters eligible for Ordinal AUC (Section 2.5). The three stages distinguish measurement coverage, pair construction and equal-cluster evaluation weights.

To leverage both the breadth and depth of the experimental collection, we construct two complementary types of affinity comparisons using Eq. 1. *Global* pairs compare complexes from different antigen groups with at least a tenfold affinity difference, providing comparisons across diverse molecular systems. *Local* pairs instead capture fine-grained changes within the same antigen group and source dataset, varying one binding partner by one, two or three sequence edits (L1, L2 and L3) while keeping the other unchanged. Molecular partitions are established before pair construction to control training–test overlap (Section 2.5).

For Global pairs, we sample antigen groups with weights proportional to log(*N_g_* + 3), where *N_g_* is the number of distinct antibodies representing group *g* within the eligible pool. This preserves the contribution of larger experimental collections while reducing their dominance. For Local pairs, we instead apply separate caps to neutral and impactful comparisons within each antigen group and edit distance to retain both molecular and effect-size diversity. We balance the orientation of impactful pairs without imposing a fixed neutral fraction (Fig. 1b; Appendix B.4).

### 2.4 Benchmark tasks

AbRank organizes evaluation around three experimental decisions. Within each task, the tracks specify the information available to a predictor and the origin of the candidates (Table 1).

**Table 1:** AbRank tasks and evaluation tracks. Tasks 1 and 2 use joint antigen and antibody-lineage holdouts, whereas Task 3 uses task-specific grouped folds. Evaluation cohorts may overlap.

| **Task** | **Evaluation track and cohort** | **Primary metrics** |
|---|---|---|
| **1. Affinity maturation** | *1A. Local mutation ranking:* 12,267 Local pairs in total, with 20 clusters eligible for Ordinal AUC.<br>*1B. Matched structural evaluation:* 9,220 Local pairs in 19 clusters, of which 9,105 pairs in 18 clusters support Ordinal AUC. | Ordinal AUC<br>Sign AUC<br>Impact AUC |
| **2. Candidate selection** | *2A. General affinity panels:* 1,237 candidates across 25 quantitative *K<sub>d</sub>* panels. | Top-Binder AUC<br>Precision@20%<br>Regret |
|  | *2B. Generative binder verification:* 1,354 assayed designs (20 eligible panels), including 351 with structural inputs (12 panels). | Ordinal AUC<br>Precision@20%<br>Regret |
| **3. Cross-domain transfer** | Seven cross-assay and molecular-format evaluations, with and without target supervision. | Ordinal AUC<br>Sign AUC |

Track 1A uses available WT inputs. Track 1B varies the inputs on matched systems. Selection metrics are conditional on quantified candidates. Five panels in Track 2A draw on campaigns represented in Track 2B.

#### Task 1: Affinity maturation

Optimizing an existing antibody requires identifying mutations that meaningfully affect binding and correctly predicting the direction of their effects. Track 1A evaluates Local comparisons (L1–L3) using sequence-based predictors and available parental scaffolds. Track 1B compares experimentally resolved, unbound and predicted structural inputs on matched molecular systems, separating the contribution of structural availability from test-set composition.

#### Task 2: Candidate selection

Track 2A evaluates the yield of screening a fixed fraction of each quantitative affinity panel, including small and intermediate effects. Track 2B applies the same objective to experimentally tested designs. Campaign provenance determines inclusion, independently of sequence distance or the generator’s score. The structural subset permits matched comparisons across representations. We assess the influence of shared panels in Appendix H.

#### Task 3: Cross-assay and molecular-format transfer

A predictor trained on one experimental readout or antibody format may not generalize to another. We examine whether predictive information learned from paired-chain affinity measurements transfers to alternative experimental readouts and single-domain antibodies, distinguishing direct transfer from learning with assay-specific supervision.

### 2.5 Evaluation protocols and metrics

#### Generalization

Unlike antigen groups, which describe biological targets, antigen clusters are constructed to control sequence overlap between partitions. We cluster antigens at 50% sequence identity, accounting for substring containment of at least 25 residues, and antibody variable regions at 80% identity. Our primary evaluation follows a leave-one-antigen-cluster-out (LOACO) protocol, excluding the held-out antigen cluster and related antibody lineages from training and validation. Model selection is restricted to inner training and validation partitions. We additionally provide a fixed joint-holdout split for model development and task-specific grouped folds for transfer (Appendix B). These protocols control overlap within AbRank but do not exclude all structural homology or exposure during external model pretraining.

#### Structural availability

To reflect the information available before experimental testing, structure-conditioned maturation predictors use parental WT scaffolds rather than resolved mutant structures. Matched evaluations compare experimentally resolved, unbound and co-folded inputs, drawing on a collection of 34,040 predicted complex poses (Appendix C).

#### Evaluation metrics

Impact AUC separates consequential (|*y*| = 1) from neutral (*y* = 0) effects. Sign AUC measures direction among consequential comparisons, and Ordinal AUC measures ordering across the three states. A screening hit has p*K_d_* at or above the panel’s 75th percentile and at least 0.30 above its median. Top-Binder AUC measures discrimination across thresholds. Precision@20% measures the hit fraction at a nominal 20% budget. In both selection tracks, regret is the gap in p*K_d_* between the best assayed and best selected candidate.

We average scores equally over eligible clusters or panels. The three largest of the 20 clusters eligible for maturation Ordinal AUC contain 70.4% of the 12,115 eligible Local pairs but receive 15% of the weight (Fig. 1c). We bootstrap clusters for maturation and resample panels jointly across predictors for screening contrasts (Appendix B.7).

#### Reference models

The reference suite comprises 19 supervised and 11 zero-shot predictors plus a random reference (Supplementary Tables S9 and S10). Sequence-based predictors use physicochemical descriptors and amino acid composition (Biophys+AAC), *k*-mer frequencies or representations from ESM2 [1], ESMC [2], AbLang2 [3], MINT [39] and LogiCA [40]. Scalar Ridge and MLP regressors serve as additional controls. SaProt [41] encodes local geometry with structural tokens. Inverse-folding models include ProteinMPNN [5], AntiFold [6] and ESM-IF1 [4]. PRODIGY+SASA [42] uses interface descriptors and ANTIPASTI [9] uses normal modes. Graph-based predictors include GearBind [11], Node-LogiCA [43] and WALLE-Affinity, adapted from WALLE [7].

AbRank accommodates scalar regression, binary preference learning and three-state prediction. Appendix C distinguishes methods that require a complex from those that accept separate partner structures or sequences alone.

## 3 Benchmark results

We examine how molecular overlap and structural inputs affect the ranking of predictors, then assess how well those rankings carry over to candidate selection and new measurement domains.

### 3.1 Evaluation design can reverse model rankings

Random pair splits can place variants of the same complex in training and test sets. To assess the effect of overlap, we compare five partitioning strategies (R1–R5). These diagnostics average over antigens, while primary LOACO scores average over sequence clusters (Appendix D). From random pairs (R1) to joint antigen and lineage holdouts (R5), median Ordinal AUC falls from 0.803 to 0.560 across the 19 supervised predictors. The median for the 11 zero-shot predictors remains at 0.512 (Fig. 2a). The highest-ranked supervised predictor also changes with the split. WALLE-Affinity achieves the highest score under random partitioning, while Node-LogiCA leads under joint holdouts. Overall, the rankings of supervised predictors under these two protocols are nearly uncorrelated (Spearman *ρ* = −0.049).

**Figure 2:**
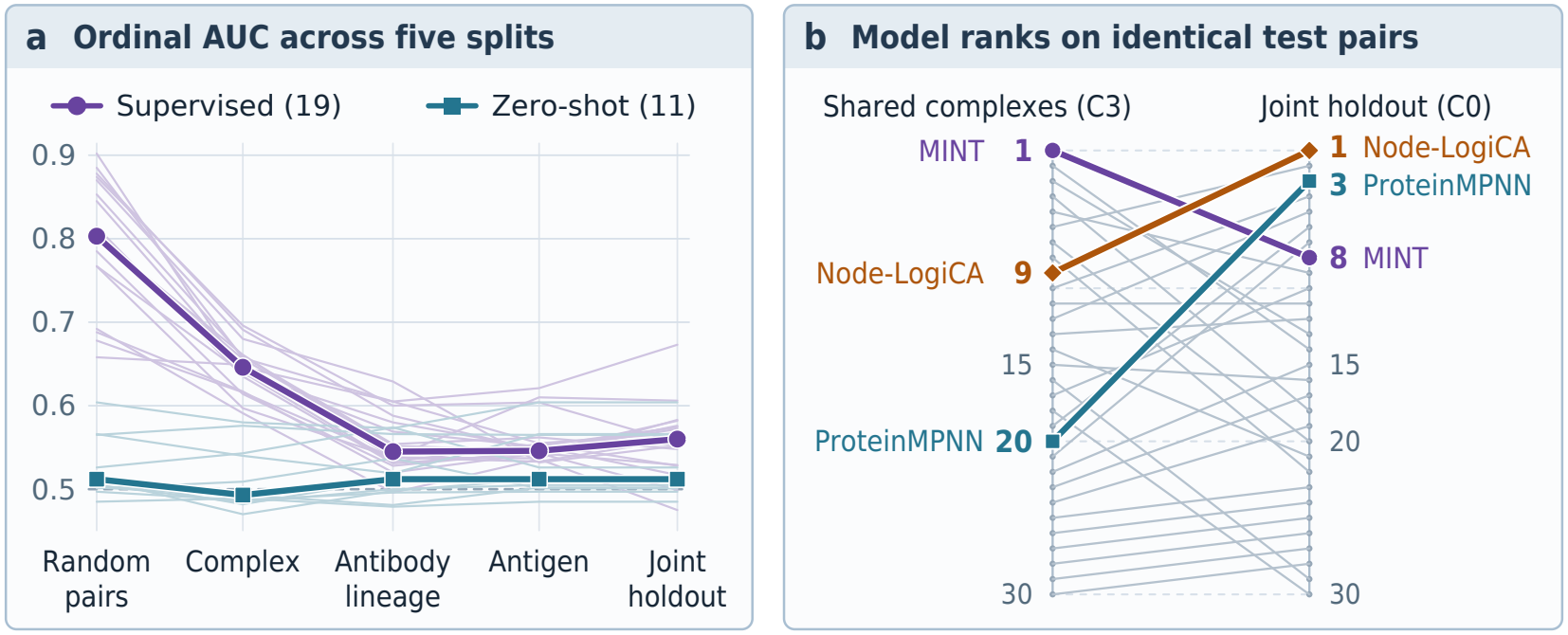
Training overlap and predictor rankings. **(a)** Antigen-macro Ordinal AUC across five splits. Thin lines show individual predictors and thick lines show group medians. Test membership can vary. **(b)** Ranks on the same 3,032 pairs under shared-complex training (C3) and joint holdout (C0). Rank 1 is best. MINT denotes the three-state predictor (Tables S12 and S13).

Because the test sets can also differ across splits, we next fix 3,032 Local pairs from 21 antigens and vary training exposure (C0–C3). Moving from shared complexes (C3) to joint holdouts (C0) reverses **132 of 435 pairwise model comparisons** (30.3%) and 71 of 171 among supervised predictors (41.5%, Fig. 2b). Three-state MINT falls from first to eighth place, while Node-LogiCA rises from ninth to first. Zero-shot ProteinMPNN moves from twentieth to third with an unchanged Ordinal AUC of 0.580. Training composition also varies, so these differences cannot isolate a mechanism of memorization.

For 16 of 19 supervised predictors, the increase from familiar scaffolds to shared complexes (C2 to C3) exceeds the increase from the joint holdout to familiar scaffolds (C0 to C2). The median increases are 0.192 and 0.102 Ordinal AUC, respectively (Table S13).

Aggregation also changes the ranking. Under LOACO, pooling pairs gives large screens more influence (Fig. 1c) and places Node-LogiCA first. ProteinMPNN leads when each eligible cluster receives equal weight. The two rankings agree only weakly (*ρ* = 0.229, Table S14). We use macro-averages in the following comparisons.

### 3.2 Structural accuracy and predictive utility can diverge

For many antibody–antigen pairs, the structures of the individual partners are available but their relative orientation in the complex is unknown. To quantify the contribution of the binding interface, Track 1B compares bound and unbound inputs on the same 9,105 Local pairs across 18 clusters eligible for Ordinal AUC. Replacing experimental complexes with unbound partners reduces ProteinMPNN’s Ordinal AUC from 0.632 to 0.529, whereas zero-shot SaProt, which encodes structural information at the individual-chain level, exhibits a considerably smaller decrease (0.530 to 0.517). Sequence-only predictors remain unchanged (Table S18).

In the controlled structural analyses, supervised predictors use Local training pairs alone. The primary evaluation uses Global and Local pairs (Table S21). On the same 18 clusters, we assess how far co-folding recovers the ranking performance obtained with experimental complexes. We compare the experimental structures with predictions from four co-folding methods (Fig. 3a). Across all ten structural predictors, the confidence-weighted ensemble of 40 predicted poses achieves an Ordinal AUC within 0.02 of the corresponding experimental-complex score at the reported precision. For instance, ProteinMPNN improves from 0.53 with unbound partners to 0.61 with co-folded complexes, approaching the 0.63 obtained with experimental structures. These results suggest that predicted complexes can recover much of the predictive information provided by experimentally determined interfaces.

**Figure 3:**
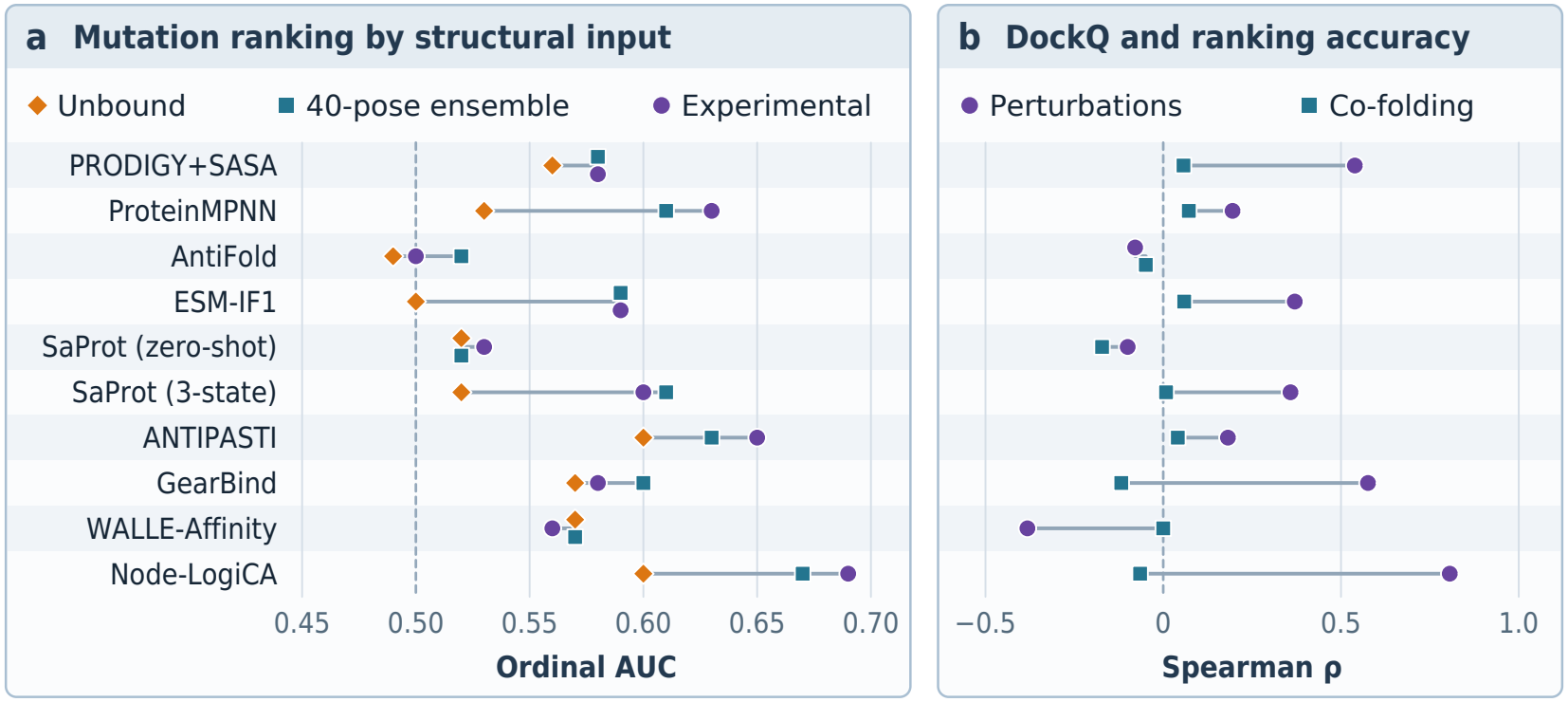
Structural accuracy and mutation-ranking performance. **(a)** Ordinal AUC of ten structural predictors evaluated on matched molecular systems using unbound partners, a confidence-weighted ensemble of 40 co-folded poses and experimentally resolved WT complexes (Table S23). **(b)** Spearman correlations between interface accuracy (DockQ) and Ordinal AUC across ten controlled perturbation regimes and across 72 combinations of 18 antigen clusters and four co-folding methods (Table S24). Both panels use matched structural inputs and, for supervised predictors, checkpoints trained exclusively on Local pairs (Appendix E).

To assess how structural errors affect mutation ranking, we perturb local geometry and the relative placement of the binding partners separately. Coordinate jitter alters local geometry, whereas rigid displacement preserves the structure of each partner. ProteinMPNN’s Ordinal AUC decreases from 0.63 to 0.48 under 1 Å coordinate jitter and to 0.51 when the antibody is displaced to an alternative antigen surface. In contrast, zero-shot SaProt remains largely insensitive to rigid displacement (Table S22).

Across controlled perturbations, DockQ correlates strongly with Ordinal AUC for some predictors, including Node-LogiCA (*ρ* = 0.806). Across four co-folding methods and 18 clusters, the association with Ordinal AUC is weak for all ten structural predictors (|*ρ*| ≤ 0.172, Fig. 3b). Correlations with Impact AUC are consistently positive (*ρ* = 0.216–0.490, Table S24). These comparisons include repeated observations of each cluster and variation across molecular systems. Interface accuracy is more closely associated with detecting a consequential change than with ordering the three states. The utility of a predicted structure therefore depends on which decision its score will inform.

### 3.3 Accurate mutation ranking does not guarantee effective candidate selection

Maturation involves two decisions. A predictor must recognize when an edit matters and identify which variant is favored. Different predictors lead on detecting an impactful change (ANTIPASTI, Impact AUC 0.635) and predicting its direction (ProteinMPNN, Sign AUC 0.678, Table S18). Across 30 predictors, maturation Ordinal AUC correlates weakly with Precision@20% on the 25 general panels (*ρ* = 0.14, Fig. 4a). ProteinMPNN has the highest observed maturation Ordinal AUC (0.616), with a cluster-bootstrap interval that overlaps that of Node-LogiCA. Its screening precision is close to the random rate (21.2% vs. 21.4%, Table 2).

**Figure 4:**
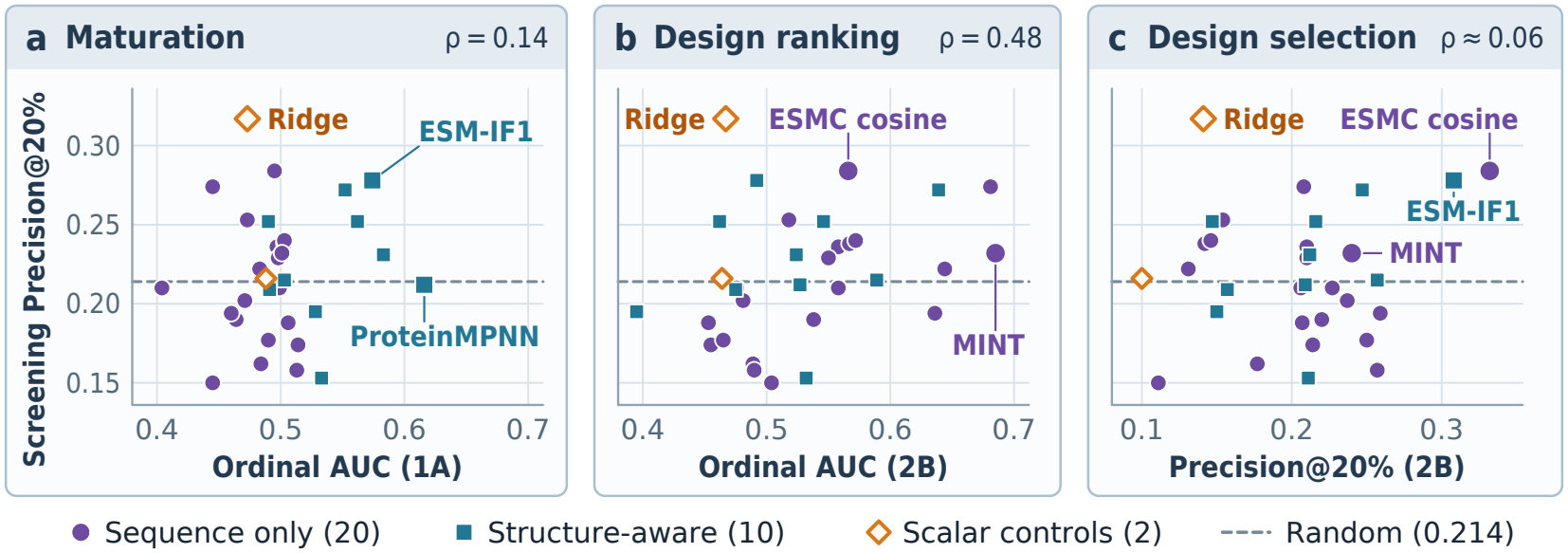
Agreement across tasks. Screening Precision@20% on 25 panels versus **(a)** maturation Ordinal AUC, **(b)** design Ordinal AUC and **(c)** design Precision@20%. Panels b and c use the same 351 designs. Spearman’s *ρ* uses the 30 predictors, excluding both scalar controls and the random reference. MINT denotes the three-state model.

**Table 2:**
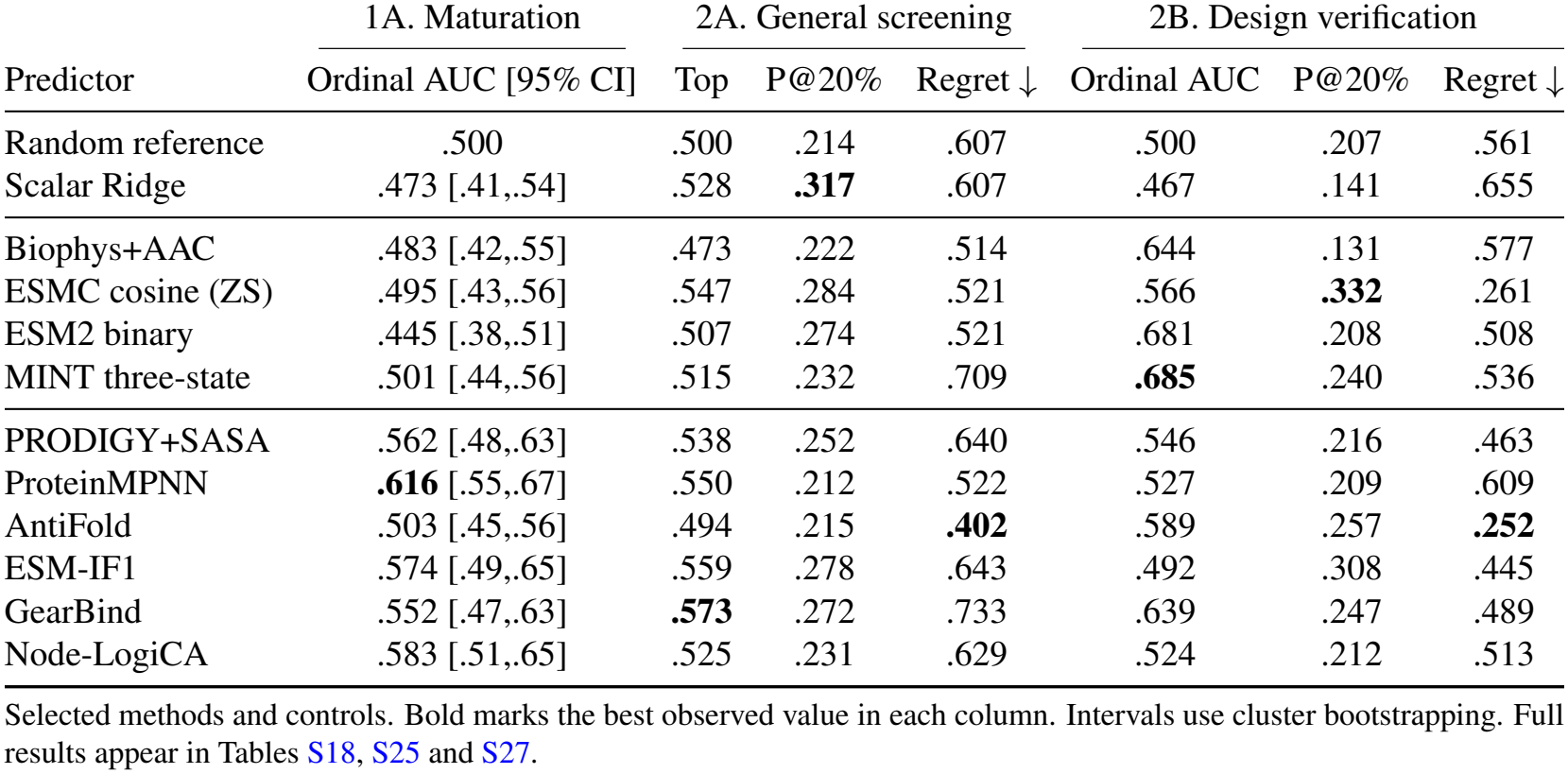
Different predictors lead on hit rate and selection regret. Track 1A covers 20 eligible antigen clusters, Track 2A covers 1,237 candidates across 25 panels and Track 2B covers 351 matched designs. Top denotes Top-Binder AUC and P@20% denotes precision at a 20% budget. Regret is the gap in p*K_d_* between the best measured and best selected candidate. See Fig. S8 for screening intervals.

|  | 1A. Maturation | 2A. General screening |  |  | 2B. Design verification |  |  |
| Predictor | Ordinal AUC [95% CI] | Top | P@20% | Regret ↓ | Ordinal AUC | P@20% | Regret ↓ |
|---|---|---|---|---|---|---|---|
| Random reference | .500 | .500 | .214 | .607 | .500 | .207 | .561 |
| Scalar Ridge | .473 [.41,.54] | .528 | **.317** | .607 | .467 | .141 | .655 |
| Biophys+AAC | .483 [.42,.55] | .473 | .222 | .514 | .644 | .131 | .577 |
| ESMC cosine (ZS) | .495 [.43,.56] | .547 | .284 | .521 | .566 | **.332** | .261 |
| ESM2 binary | .445 [.38,.51] | .507 | .274 | .521 | .681 | .208 | .508 |
| MINT three-state | .501 [.44,.56] | .515 | .232 | .709 | **.685** | .240 | .536 |
| PRODIGY+SASA | .562 [.48,.63] | .538 | .252 | .640 | .546 | .216 | .463 |
| ProteinMPNN | **.616** [.55,.67] | .550 | .212 | .522 | .527 | .209 | .609 |
| AntiFold | .503 [.45,.56] | .494 | .215 | **.402** | .589 | .257 | **.252** |
| ESM-IF1 | .574 [.49,.65] | .559 | .278 | .643 | .492 | .308 | .445 |
| GearBind | .552 [.47,.63] | **.573** | .272 | .733 | .639 | .247 | .489 |
| Node-LogiCA | .583 [.51,.65] | .525 | .231 | .629 | .524 | .212 | .513 |

Selected methods and controls. Bold marks the best observed value in each column. Intervals use cluster bootstrapping. Full results appear in Tables S18, S25 and S27.

The screening metrics distinguish three properties of a ranked list. GearBind has the highest observed Top-Binder AUC (0.573), which compares hits with non-hits across the entire list. Scalar Ridge has the highest precision (31.7%), although the paired 95% bootstrap interval for its advantage over ProteinMPNN spans zero (−1.8 to 23.7 percentage points, Appendix F).

A screen aimed at finding a single exceptional binder rewards the best candidate in the selected subset. By this criterion, Ridge’s regret matches random selection to three decimals (0.607). AntiFold achieves nearly random precision but the lowest observed regret (0.402), bringing its best selection closest to the best assayed binder.

On the 351 designs with structural inputs, three-state MINT narrowly leads binary ESM2 on Ordinal AUC (0.685 vs. 0.681). Zero-shot ESMC cosine selects a higher fraction of hits than MINT (33.2% vs. 24.0%), and AntiFold has the lowest observed regret. The 95% intervals for MINT and ESM2 overlap (Appendix F.4). MINT and ESMC cosine also lead on ranking and precision among sequence predictors on the full design cohort (Table S26).

Across 30 predictors, general screening precision correlates more strongly with design Ordinal AUC (*ρ* = 0.48) than with design precision (*ρ* = 0.06, Fig. 4b,c). Ridge illustrates the change in selection yield. It leads on the general panels but falls below the random reference on the matched designs (14.1% vs. 20.7%). Five general panels share an antigen and source with the full design inventory. Excluding them leaves 952 candidates in 20 panels and preserves the contrast in rank correlations (*ρ* = 0.43 vs. −0.04, Appendix H). These comparisons concern selection among assayed designs.

They do not measure gains over the generators’ own rankings.

### 3.4 The value of affinity pretraining depends on the target readout

Some antibody prediction studies have expressed binding affinity (*K_d_*) and neutralization potency (*IC*_50_) on a common scale [44, 45]. A shared scale does not imply that the two assays rank antibodies in the same order. By contrast, at fixed temperature, the change in binding free energy upon mutation (ΔΔ*G*) is proportional to the log ratio of mutant and wild-type *K_d_* values [16].

Task 3 evaluates transfer while keeping assay labels separate (Table 3). We compare direct transfer from paired-chain affinity (*K_d_ only*), training on target labels alone (*target only*) and adaptation of the affinity predictor to the target (*K_d_* → *target*). Comparing adaptation with direct transfer measures the benefit of target labels. Comparing it with target-only training estimates the added value of affinity pretraining.

**Table 3:** Direct transfer, target-only training and adaptation. Each row compares the same predictors on the same test folds. Bold marks the highest median. The last two columns count adapted predictors with higher AUC than the indicated baseline.

|  |  | Median Ordinal AUC |  |  | Higher AUC with adaptation |  |
| Target | Antigens | *K<sub>d</sub>* only | Target only | *K<sub>d</sub>* → target | vs. *K<sub>d</sub>* only | vs. target only |
|---|---|---|---|---|---|---|
| Nanobody *K<sub>d</sub>* | 11 | **.546** | .472 | .317 | 0/8 | 0/8 |
| ELISA (AbDesign) | 7 | .556 | **.628** | .618 | 6/8 | 3/8 |
| ΔΔ*G* (SKEMPI) | 15 | .525 | .588 | **.612** | 8/8 | 5/8 |
| ΔΔ*G* (AbDesign) | 11 | .551 | .635 | **.655** | 8/8 | 8/8 |
| DMS (AbAgym) | 11 | **.516** | .510 | .509 | 1/8 | 3/8 |
| Neutralization (*IC*<sub>50</sub>) | 2 | .444 | **.619** | .604 | 4/4 | 2/4 |
| RBD escape | 1 | .487 | **.829** | .805 | 4/4 | 1/4 |

Medians use antigen-macro scores for eight matched predictors, or four sequence models for the functional assays. Table S29 reports the broader comparison across all eligible predictors.

For nanobody affinity, the antibody format changes but the *K_d_* readout is preserved. Direct transfer achieves the highest median in this setting. For neutralization, adaptation improves on direct transfer for all four matched predictors, raising median Ordinal AUC from 0.444 to 0.604. The median reaches 0.619 with *IC*_50_ labels alone, and only two of the four predictors benefit from prior affinity training. Across the broader set of 14 eligible predictors, all score higher with target-only training than with direct transfer (Table S29). The functional evaluations cover two antigen groups for neutralization and one for escape.

Prior affinity training provides a more consistent advantage for ΔΔ*G*. On AbDesign, median Ordinal AUC rises from 0.551 with direct transfer to 0.635 with target-only training and 0.655 with adaptation. All eight adapted predictors outperform their target-only counterparts on AbDesign, as do five of eight on SKEMPI. These comparisons show that affinity data can improve prediction of mutational effects even when direct transfer is weak.

## 4 Outlook

An important challenge for antibody prediction is to develop models that generalize across unfamiliar antigens, molecular formats and experimental readouts. Extending AbRank with more diverse antigen families, replicate measurements and antibody panels characterized across multiple assays would help identify which aspects of molecular recognition transfer across these settings and which require assay-specific supervision. AbRank could also extend beyond binding to benchmark multi-property antibody selection using joint criteria for affinity, expression and thermal stability [29, 46–49].

Ultimately, the value of a predictor lies in the experimental decisions it informs. Prospective evaluations on previously unseen antigens, with predefined screening budgets and systematic reporting of unsuccessful candidates, would establish how well retrospective benchmark performance translates into experimental discovery. We envision AbRank as a growing resource for connecting advances in predictive modeling with measurable improvements in antibody discovery and optimization.

## Guide to the supplementary material

For the benchmark definition and reference implementations, start with Appendices A–C. Appendix D examines how evaluation choices affect the results. The next three appendices follow the tasks in Table 1, and Appendix H compares the same predictors across tasks.

|  | Supplementary material | Page |
|---|---|---|
| **A** | Experimental data and biological coverage | 15 |
| **B** | Benchmark construction and evaluation protocols | 20 |
| **C** | Reference predictors and molecular representations | 25 |
| **D** | Robustness of the evaluation framework | 29 |
| **E** | Task 1. Affinity maturation and structural information | 36 |
| **F** | Task 2. Candidate selection under an experimental budget | 43 |
| **G** | Task 3. Transfer across assays and antibody formats | 48 |
| **H** | Generalization across prediction tasks and molecular contexts | 52 |
| **I** | Reproducibility and limitations | 58 |

### Finding a result

Table S9 identifies each predictor’s inputs. Table S10 links each evaluation to its complete results, and Table S35 compares predictors across settings. For the assumptions that limit these comparisons, see Appendix I.2.

## A Experimental data and biological coverage

We organize experimental measurements by the quantity measured and the antibody format. This appendix describes the sources, their coverage of molecular targets and the structural information available for each system. Appendix B explains which observations support each evaluation.

### A.1 Experimental sources and harmonization

We curate four collections from 24 experimental resources. Paired-chain binding affinity measurements come from structural archives, mutagenesis screens and discovery campaigns. The AlphaSeq peptide screen distributed through AbBiBench [20, 50] reports apparent affinity. We use these measurements for within-target comparisons and exclude them from cross-antigen Global pairs (Appendix B.4).

Relative experimental readouts extend coverage to studies that report changes in binding or enrichment. Functional viral measurements capture outcomes for which binding is only one determinant of activity. Nanobody binding affinity measurements allow us to study a change in molecular format while retaining the same *K_d_* readout.

We harmonize variable regions and antigen sequences, convert concentrations to common units and consolidate replicate affinities in log space. We retain sequence-complete quantitative records with study and assay provenance. Unreported measurements and failures without a quantitative readout cannot be counted as measured negatives. Table S1 summarizes the experimental sources and their molecular coverage. Table S36 lists the access and reuse conditions reported for each source.

**Table S1:** Experimental sources and molecular coverage of AbRank. The four collections draw on 24 resources. Counts distinguish measurements, unique antibody or nanobody sequences (Abs), antigen sequences (Ag seqs.) and harmonized target groups (Ag groups). A resource can contribute to several collections. Overall sequence and group counts are deduplicated across collections.

| **Source** | **Readout** | **Records** | **Abs** | **Ag seqs.** | **Ag groups** |
|---|---|---|---|---|---|
| *Paired-chain binding affinity* |  |  |  |  |  |
| AbBiBench [20] | Mixed, incl. AlphaSeq | 115,540 | 106,976 | 6 | 6 |
| SKEMPI 2.0 [16] | SPR / ITC / KinExA *K<sub>d</sub>* | 913 | 550 | 275 | 19 |
| HER2 binders [51] | SPR *K<sub>d</sub>* | 758 | 758 | 1 | 1 |
| MAGMA-seq Kirby [14] | Fab yeast-display *K<sub>d</sub>* | 611 | 611 | 1 | 1 |
| AIntibody [29, 52] | SPR & KinExA *K<sub>d</sub>* | 550 | 550 | 1 | 1 |
| MAGMA-seq Petersen [13] | Fab yeast-display *K<sub>d</sub>* | 544 | 544 | 1 | 1 |
| Kothiwal cell-surface [53] | High-throughput SPR *K<sub>d</sub>* | 364 | 364 | 10 | 10 |
| Origin-1 [30] | Lead-optimization SPR *K<sub>d</sub>* | 354 | 354 | 4 | 4 |
| IgDesign [54] | SPR *K<sub>d</sub>* | 319 | 319 | 7 | 7 |
| Ab-CoV (*K<sub>d</sub>*) [28] | SPR / BLI *K<sub>d</sub>* | 304 | 296 | 5 | 5 |
| SAbDab [17] | Structurally resolved *K<sub>d</sub>* | 238 | 215 | 229 | 123 |
| OVA binders [55] | SPR *K<sub>d</sub>* | 89 | 89 | 1 | 1 |
| Shanker (*K<sub>d</sub>*) [56] | BLI *K<sub>d</sub>* | 62 | 57 | 2 | 1 |
| Abbate GFRAL [57] | Validated SPR *K<sub>d</sub>* | 42 | 42 | 1 | 1 |
| Porebski [58] | Ribosome-display *K<sub>d</sub>* | 26 | 26 | 1 | 1 |
| Germinal (paired) [31] | De novo BLI *K<sub>d</sub>* | 7 | 7 | 2 | 2 |
| **Subtotal** | **Paired-chain p***K<sub>d</sub>* | **120,721** | **111,743** | **543** | **148** |
| *Relative experimental readouts* |  |  |  |  |  |
| AbBiBench (Enrichment) [20] | Display log-enrichment | 38,754 | 38,220 | 4 | 4 |
| AbAgym [21] | 45-complex interface DMS | 26,883 | 848 | 20,310 | 11 |
| NbBench Galectin-3 [22] | VHH sequencing enrichment | 12,735 | 12,735 | 1 | 1 |
| AbDesign (ELISA) [59] | log<sub>10</sub> ELISA OD ratio | 672 | 672 | 13 | 7 |
| AbDesign (ΔΔ*G*) [59] | Mutational ΔΔ*G* | 490 | 455 | 22 | 13 |
| Kothiwal (*EC*<sub>50</sub>) [53] | Cell-display p*EC*<sub>50</sub> | 345 | 345 | 10 | 10 |
| **Subtotal** | **5 relative modalities** | **79,879** | **53,257** | **20,355** | **36** |
| *Functional viral measurements* |  |  |  |  |  |
| RBD Escape (Bloom) [60] | DMS escape fraction | 188,523 | 1,273 | 2,172 | 1 |
| CATNAP [61] | HIV-1 pseudovirus *IC*<sub>50</sub> | 39,779 | 596 | 2,283 | 1 |
| Ab-CoV (*IC*<sub>50</sub>) [28] | CoV neutralization *IC*<sub>50</sub> | 1,294 | 1,281 | 5 | 6 |
| Shanker (*IC*<sub>50</sub>) [56] | Pseudovirus *IC*<sub>50</sub> | 142 | 96 | 3 | 1 |
| **Subtotal** | *IC*<sub>50</sub> **& viral escape** | **229,738** | **3,140** | **4,463** | **7** |
| *Nanobody binding affinity* |  |  |  |  |  |
| Ab-CoV VHH [28] | Coronavirus VHH SPR/BLI *K<sub>d</sub>* | 146 | 146 | 2 | 2 |
| SAbDab-nano [18] | Structural VHH SPR/ITC *K<sub>d</sub>* | 70 | 67 | 47 | 34 |
| BoltzGen VHH [32] | De novo VHH SPR/BLI *K<sub>d</sub>* | 37 | 37 | 10 | 10 |
| Germinal VHH [31] | De novo VHH BLI *K<sub>d</sub>* | 20 | 20 | 4 | 4 |
| Porebski VHH [58, 62] | Synthetic VHH Octet BLI *K<sub>d</sub>* | 13 | 13 | 1 | 1 |
| SKEMPI 2.0 VHH [16] | EGFR VHH mutant SPR *K<sub>d</sub>* | 6 | 4 | 5 | 1 |
| Adaptyv EGFR VHH [63] | Competition VHH BLI *K<sub>d</sub>* | 5 | 5 | 1 | 1 |
| Bennett RFantibody VHH [64] | Cryo-EM & SPR VHH *K<sub>d</sub>* | 1 | 1 | 1 | 1 |
| **Subtotal** | **Single-domain VHH p***K<sub>d</sub>* | **298** | **293** | **70** | **50** |
| **Total** | **All four collections** | **430,636** | **167,456** | **25,395** | **192** |

### A.2 Antigen diversity and measurement coverage

Of the 192 antigen groups in AbRank, 148 have paired-chain *K_d_* measurements. Just 47 groups account for 99.88% of these measurements (Table S2). The remaining 101 groups come from SAbDab and have one to four measurements each.

**Table S2:** Antigen coverage of the paired-chain affinity collection. The 10 viral and 37 non-viral groups with at least five measurements account for 120,578 of the 120,721 curated *K_d_* records. Groups are ordered by decreasing measurement count within each category.

| **Antigen group** | *K<sub>d</sub>* **measurements** |
|---|---|
| *Viral antigens (10)* |  |
| Influenza H1 HA | 65,642 |
| SARS-CoV-2 HR2 | 41,318 |
| Influenza H3 HA | 7,185 |
| SARS-CoV-2 spike | 1,504 |
| Influenza H9 HA | 1,470 |
| HIV-1 Env | 175 |
| HCMV gB | 22 |
| Influenza NA | 17 |
| MERS-CoV spike | 16 |
| SARS-CoV-1 spike | 8 |
| *Non-viral antigens (37)* |  |
| HER2 ECD | 1,237 |
| HEWL | 232 |
| ITGA1 | 209 |
| AZGP1 | 157 |
| TSLP | 128 |
| OVA | 89 |
| IL36RA | 73 |
| IL23R | 70 |
| CHI3L2 | 66 |
| Matriptase | 64 |
| COL6A3 C5 | 58 |
| IFNGR1 | 57 |
| IL13 | 56 |
| Botulinum neurotoxin A | 55 |
| LOX1 | 53 |
| Syncytin-2 | 51 |
| FXI | 48 |
| HPr | 45 |
| GFRAL | 42 |
| IL36R | 40 |
| ROBO1 | 40 |
| C5 MG7 | 35 |
| DCC | 35 |
| PD-L1 | 35 |
| TNFRSF9 | 35 |
| EGFR | 25 |
| ACVR2B | 24 |
| PD-L2 | 23 |
| ROBO2N | 22 |
| TIGIT | 22 |
| DKK1 | 20 |
| Tissue factor | 19 |
| CCL2 | 15 |
| IL17A | 15 |
| VEGF | 13 |
| Staphylococcal enterotoxin B | 8 |
| *Plasmodium* Pfs25 | 5 |
| **Total for 47 groups** | **120,578** |

The number of antigen groups and the depth of measurement describe different aspects of coverage. Six of the 148 paired-chain affinity groups account for 98.0% of measurements, while 101 groups have fewer than five each (Fig. S1). Figure S2 identifies the sources and targets that contribute most of the data.

#### Structural coverage

Of the 851 parental scaffolds, 340 have experimentally resolved complexes and 511 have unbound inputs. Predicted complexes are available for every scaffold (Appendix C).

**Figure S1:**
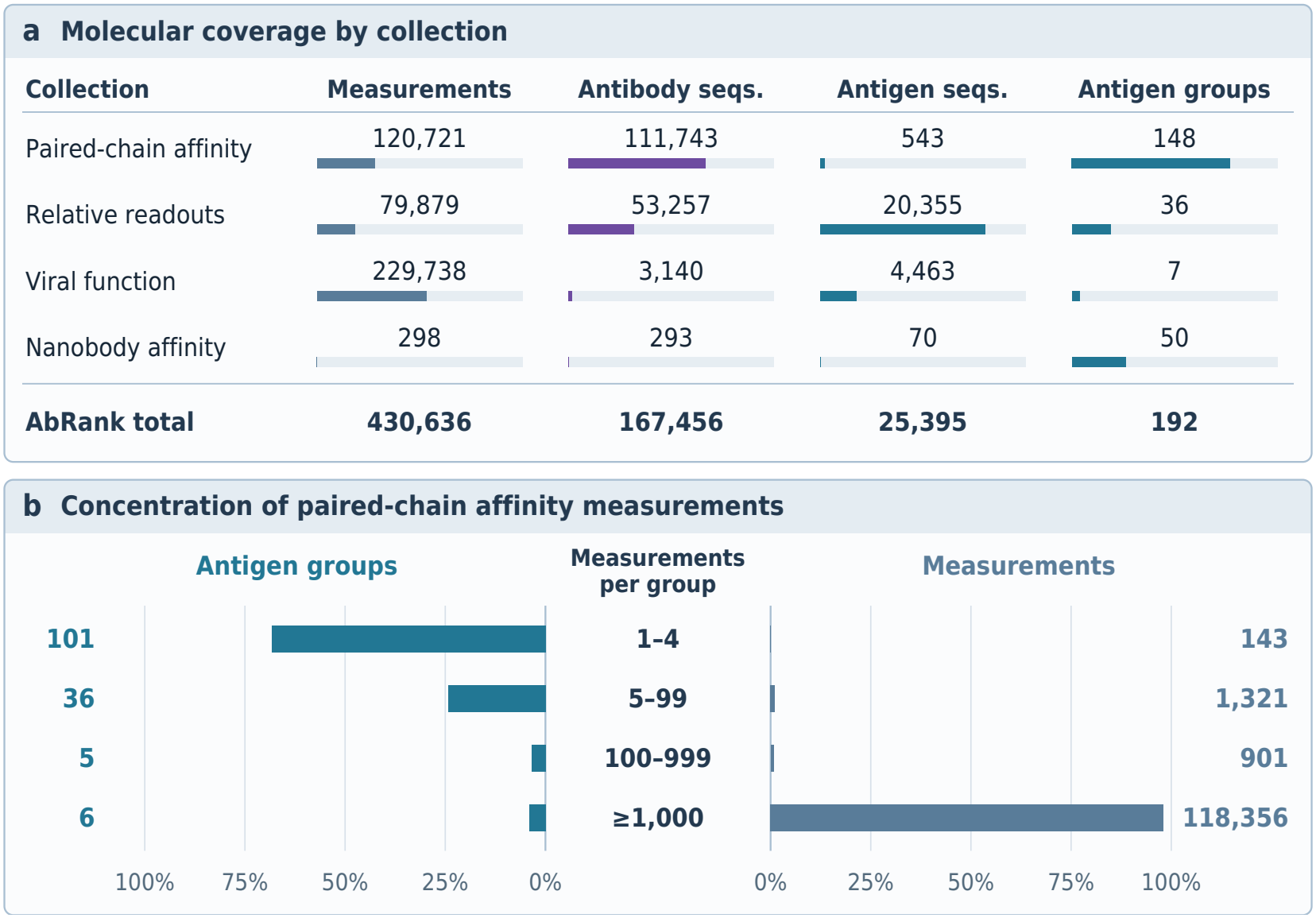
Molecular coverage and concentration of measurements. **(a)** Each bar gives a collection’s share of the corresponding benchmark total. Sequences and groups can occur in multiple collections. **(b)** Shares of the 148 paired-chain affinity groups and their 120,721 measurements by group size. Labels give counts (Tables S1 and S2).

**Figure S2:**
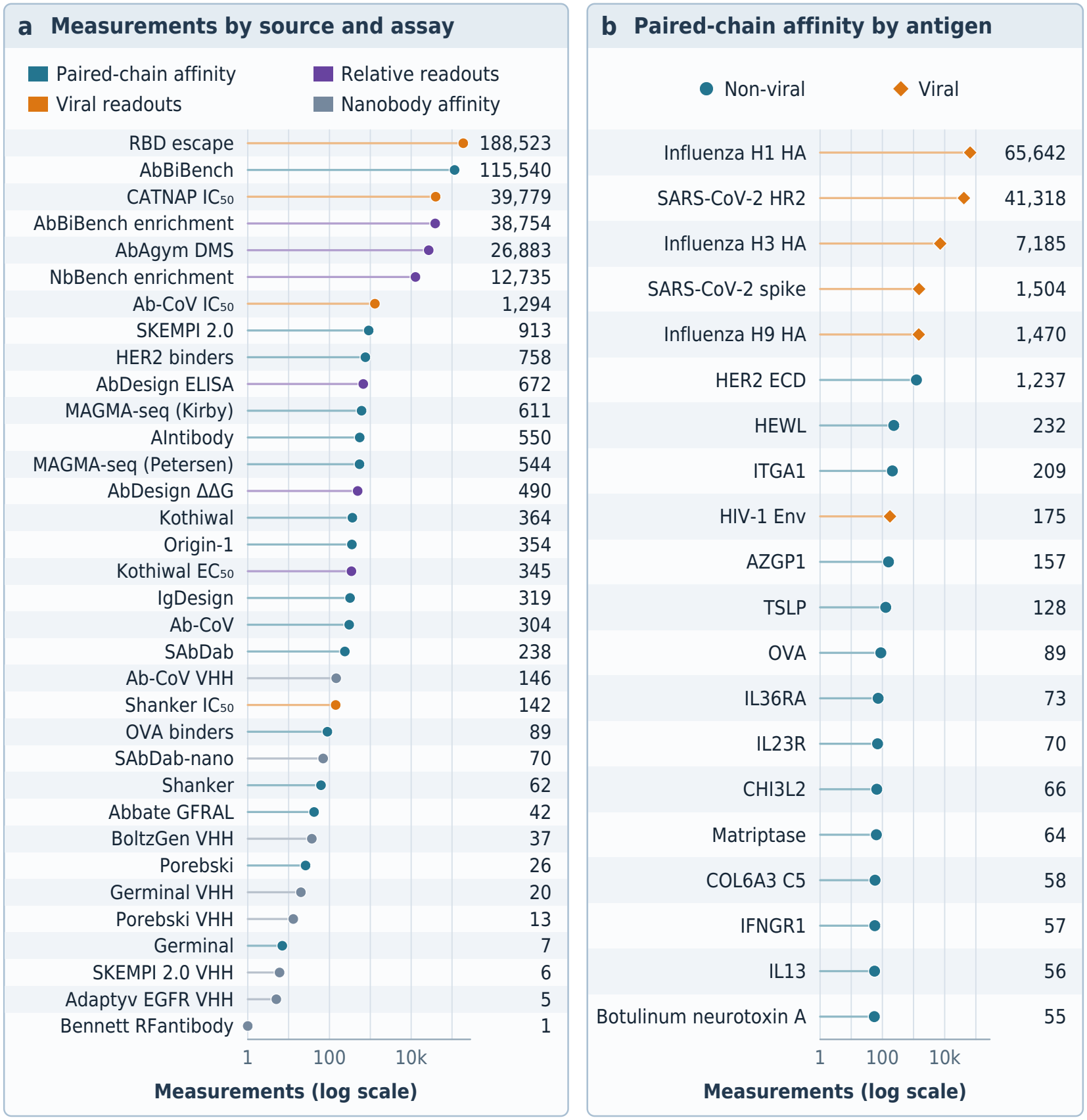
Concentration of measurements across studies and targets. **(a)** The 430,636 curated records by source and readout. A study can contribute several readouts. **(b)** The 20 largest antigen groups in the paired-chain *K_d_* collection. Both panels use logarithmic count axes. Table S2 lists the 47 groups with at least five paired-chain measurements.

### A.3 Relationship to existing resources

Table S3 compares evaluation protocols and coverage. Table S2 counts molecular targets, whereas the maturation evaluation groups related sequences into clusters. Of the 22 clusters with at least five Local comparisons, 20 support Ordinal AUC (Appendix B.7).

**Table S3:**
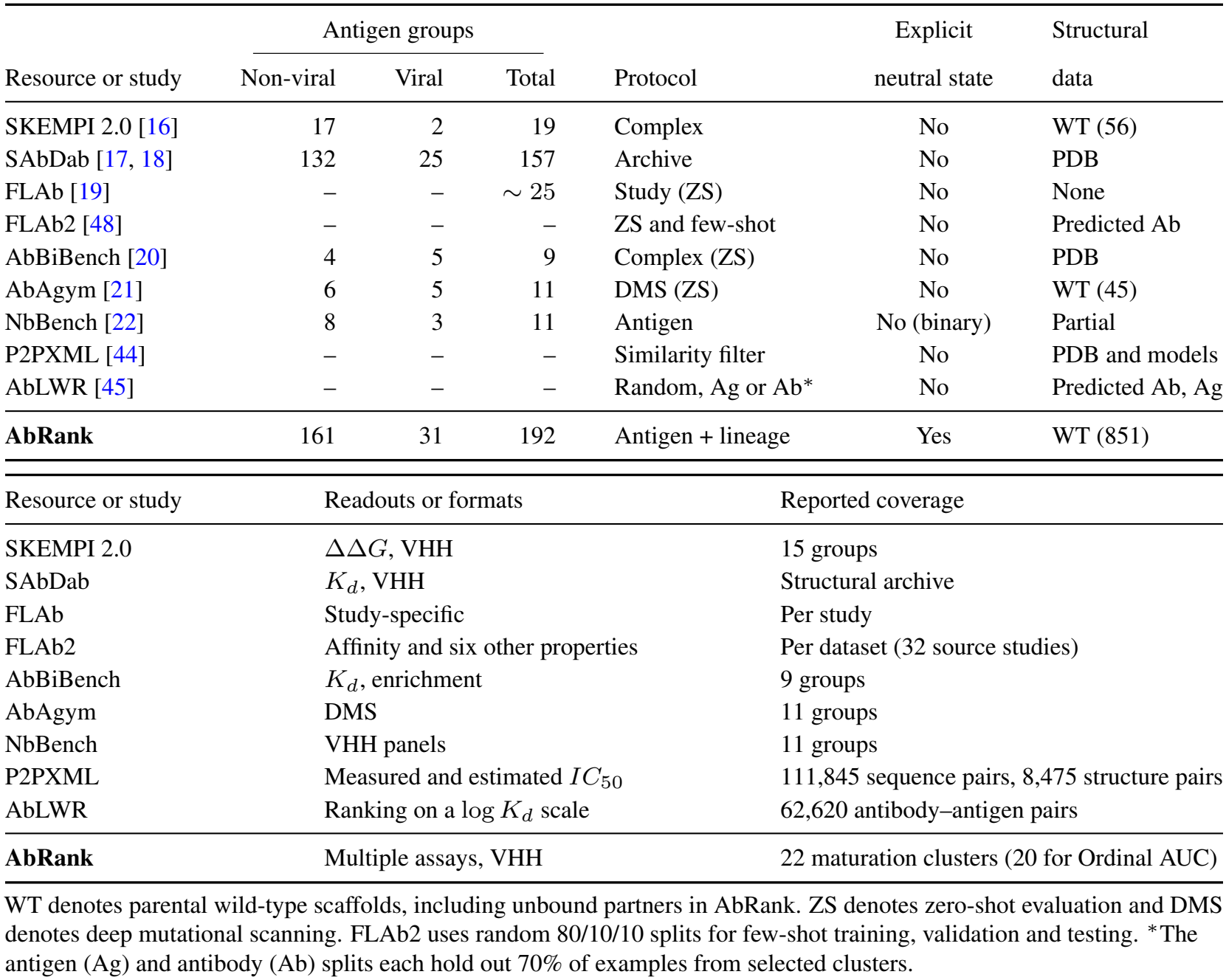
Coverage and evaluation design of antibody datasets and prediction studies. Dashes indicate unavailable antigen group counts. Pair counts refer to full datasets.

|  | Antigen groups |  |  |  | Explicit | Structural |
| Resource or study | Non-viral | Viral | Total | Protocol | neutral state | data |
|---|---|---|---|---|---|---|
| SKEMPI 2.0 [16] | 17 | 2 | 19 | Complex | No | WT (56) |
| SAbDab [17, 18] | 132 | 25 | 157 | Archive | No | PDB |
| FLAb [19] | – | – | ∼ 25 | Study (ZS) | No | None |
| FLAb2 [48] | – | – | – | ZS and few-shot | No | Predicted Ab |
| AbBiBench [20] | 4 | 5 | 9 | Complex (ZS) | No | PDB |
| AbAgym [21] | 6 | 5 | 11 | DMS (ZS) | No | WT (45) |
| NbBench [22] | 8 | 3 | 11 | Antigen | No (binary) | Partial |
| P2PXML [44] | – | – | – | Similarity filter | No | PDB and models |
| AbLWR [45] | – | – | – | Random, Ag or Ab<sup>*</sup> | No | Predicted Ab, Ag |
| **AbRank** | 161 | 31 | 192 | Antigen + lineage | Yes | WT (851) |
| Resource or study | Readouts or formats | Reported coverage |  |  |  |  |
| SKEMPI 2.0 | ΔΔ*G*, VHH | 15 groups |  |  |  |  |
| SAbDab | *K*<sub>*d*</sub>, VHH | Structural archive |  |  |  |  |
| FLAb | Study-specific | Per study |  |  |  |  |
| FLAb2 | Affinity and six other properties | Per dataset (32 source studies) |  |  |  |  |
| AbBiBench | *K*<sub>*d*</sub>, enrichment | 9 groups |  |  |  |  |
| AbAgym | DMS | 11 groups |  |  |  |  |
| NbBench | VHH panels | 11 groups |  |  |  |  |
| P2PXML | Measured and estimated *IC*<sub>50</sub> | 111,845 sequence pairs, 8,475 structure pairs |  |  |  |  |
| AbLWR | Ranking on a log *K*<sub>*d*</sub> scale | 62,620 antibody–antigen pairs |  |  |  |  |
| **AbRank** | Multiple assays, VHH | 22 maturation clusters (20 for Ordinal AUC) |  |  |  |  |

WT denotes parental wild-type scaffolds, including unbound partners in AbRank. ZS denotes zero-shot evaluation and DMS denotes deep mutational scanning. FLAb2 uses random 80/10/10 splits for few-shot training, validation and testing. <sup>\*</sup>The antigen (Ag) and antibody (Ab) splits each hold out 70% of examples from selected clusters.

## B Benchmark construction and evaluation protocols

We first determine which differences the measurements can resolve. We then partition molecular systems, construct comparisons within each partition and specify how scores are combined across targets.

### B.1 Experimental variability and operational neutrality

Small differences between measured affinities can arise from experimental variability rather than a genuine change in binding. Consequently, assigning a strict preference to every pair of measured variants can make the prediction target more precise than the experimental evidence supports.

Within-platform surface plasmon resonance (SPR) measurements provide our most direct estimate of repeatability. The neutral margin in Eq. 1 covers 95.2% of within-platform discrepancies but only 32.3% of paired SPR–KinExA discrepancies (Table S4). Assay identity therefore matters even when two measurements share the same physical units.

We exclude differences in the intermediate buffer from discrete ranking. The underlying measurements remain available for quantitative selection. Appendix D.4 examines whether the margins change the ordering of predictors.

**Table S4:**
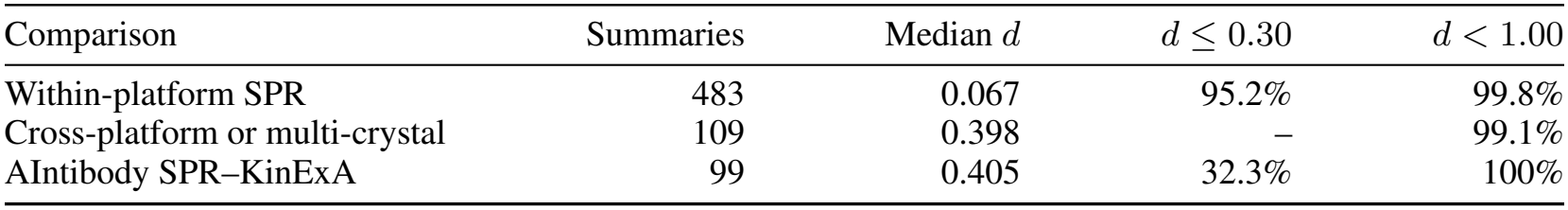
Agreement between affinity measurements. For each comparison, *d* is the absolute difference in p*K_d_*. The rightmost columns report cumulative proportions. The dash indicates an unreported proportion.

### B.2 Assay-specific transformations and effect-size margins

We orient scores so that a larger value favors binding or activity. For affinity, *s* = p*K_d_* = — log_10_(*K_d_* [M]). The two free-energy evaluations differ in how their labels are constructed. SKEMPI pairs use the measured affinities, whereas AbDesign reports free-energy changes, which we convert to *s* = −ΔΔ*G/*(*RT* ln 10). We therefore list the two evaluations separately.

Table S5 records the margins used to label the released comparisons. The replicate analysis supports the affinity convention. Margins for other readouts are assay-specific choices and may correspond to different levels of experimental uncertainty.

**Table S5:** Neutral and impactful margins for the released comparisons. The thresholds apply to absolute differences on the indicated score scale (Eq. 1). Display enrichment and *EC*_50_ are auxiliary inventories.

| Readout | Score scale | *m*<sub>neu</sub> | *m* |
|---|---|---|---|
| Paired-chain and nanobody *K<sub>d</sub>* | p*K<sub>d</sub>* | 0.30 | 1.00 |
| *EC*<sub>50</sub> and *IC*<sub>50</sub> | Negative log<sub>10</sub> concentration | 0.30 | 1.00 |
| ΔΔ*G* (SKEMPI) | Difference in p*K<sub>d</sub>* | 0.30 | 1.00 |
| ΔΔ*G* (AbDesign) | p*K<sub>d</sub>* equivalent | 0.15 | 0.50 |
| ELISA | log<sub>10</sub> optical density ratio | 0.15 | 0.50 |
| Display enrichment | Log enrichment | 0.15 | 0.50 |
| Interface DMS | Assay-specific selection score | 0.08 | 0.45 |
| RBD escape | log<sub>10</sub>(1 − *f*) | 0.02 | 0.45 |

Here *f* denotes the measured escape fraction. The SKEMPI comparison is constructed separately from the affinity collection. Its source records are excluded from the affinity training set for this transfer evaluation.

### B.3 Molecular clustering and generalization protocols

The ability to predict binding for an unfamiliar molecular system depends on which related examples a model has already encountered. Mutation-level random splits may retain other measurements of the same complex, and complex holdouts alone may retain related antigens or antibody lineages. The primary leave-one-antigen-cluster-out (LOACO) protocol addresses both sources of overlap.

Antigen groups harmonize molecular target names across sources, whereas antigen clusters control sequence overlap between partitions. The clusters are constructed at 50% sequence identity with a substring-containment criterion (at least 25 residues), allowing related antigen groups, including isolated domains and longer antigen constructs, to be grouped together when the criteria are met. Antibody lineages are connected components at 80% variable-region identity. Test antigen clusters, related antibody lineages and complex overlap are excluded from training and validation before constructing the evaluation pairs. The reported nearest training-antigen identity is at most 25% across the 22 primary LOACO clusters.

For each outer fold we select hyperparameters using inner training and validation clusters. The separate fixed joint holdout gives researchers a common development set. It samples different systems from the full LOACO evaluation (Appendix D.5). Task 3 uses grouped folds defined separately for each domain (Table S28). These partitions control overlap within AbRank. Structural homology and exposure during external pretraining may remain.

### B.4 Pair construction and control of dataset imbalance

A densely sampled antigen can dominate a benchmark at three stages. Its antibodies can be selected more frequently for cross-target comparisons, generate many more pairs within the target, and contribute more observations to a pooled score. We address each source of imbalance separately (Table S6).

**Table S6:** How AbRank controls the influence of densely measured targets. Sampling determines which comparisons enter the benchmark. Aggregation determines each eligible system’s contribution to the final metric.

| Stage | Source of imbalance | Rule |
|---|---|---|
| Global sampling | Different numbers of antibodies per antigen | Draw groups with weights proportional to log(*N<sub>g</sub>* + 3). |
| Local sampling | Many possible pairs within large screens | Cap reuse and sample by antigen, edit dis-tance and effect class. |
| Evaluation | Unequal pair counts across sys-tems | Average the metric over eligible targets with equal weight. |

#### Global comparisons

We construct pairs separately within each fixed training, validation and test partition (Fig. 1b). For Global pairs, we retain one representative complex per antibody in each antigen group. If *N_g_* distinct antibodies represent group *g*, we draw two groups independently with probabilities proportional to log(*N_g_* + 3) and reject draws of the same group. We sample one representative uniformly from each group. Global comparisons can span datasets. We exclude SARS-CoV-2 HR2 from the Global pool because the apparent affinity of this short peptide was measured on a different platform. We require |Δ*s*| ≥ 1, reject duplicate unordered pairs and allow each complex to appear at most three times in the Global pool of a partition.

#### Local comparisons

Within each antigen group and source dataset, we deduplicate complexes by sequence. Local pairs vary a single partner at Levenshtein distance one, two or three (L1–L3). We apply Eq. 1 and separate neutral from impactful comparisons at each distance. Within each stratum, we visit eligible pairs in a seeded random order and accept a pair only if neither complex has already appeared three times. We then subsample without replacement up to a fixed ceiling of 500 pairs in training and 250 in each of validation and test. These limits apply separately to each antigen group and edit distance, once for neutral pairs and once for both impactful directions combined. We use a base seed of 42.

#### Pair orientation and class composition

Reversing a pair changes the sign of an impactful label and leaves a neutral label unchanged. We place the stronger binder first in each impactful pair, then reverse a randomly chosen half, rounding up or down for odd counts. We do this separately in each local group and edit category and in the Global pool, so the two sign counts differ by at most one within each stratum. We randomize the order of neutral pairs separately. The local inventory contains 6,841 neutral and 5,426 impactful pairs (Table S7). These proportions reflect pair construction and cannot be interpreted as the prevalence of beneficial or deleterious mutations relative to a parental sequence.

The Local ceilings control how many pairs enter each stratum. They do not prescribe a neutral fraction. Reversing a comparison balances the signs of impactful pairs without changing which variants are compared. Appendix B.7 describes the separate choice of evaluation weights.

### B.5 Construction of candidate-selection and transfer cohorts

#### General affinity panels (Track 2A)

The distant-pair diagnostic compares candidates separated by more than three edits. Screening instead uses panels defined by an antigen group and source. Each Track 2A panel contains 6–200 candidates, at least three distinct affinity values and features for the evaluated methods. Eligibility is independent of the pairwise margins. The 25 selected antigen–source combinations contain 1,367 records before feature filtering and 1,237 after filtering. Six panels differ in size. Of 5,166 distant pairs, 3,211 enter the LOACO inventory. One neutral pair is the only observation in its cluster, leaving 3,210 pairs in 19 clusters for Ordinal AUC.

#### Computational designs (Track 2B)

Campaign provenance defines Track 2B independently of sequence distance or design score. The 1,354 assayed designs comprise 1,292 paired-chain records from IgDesign, Origin-1, AIntibody, Shanker and Germinal and 62 nanobody records from BoltzGen, Germinal and Adaptyv EGFR (Table S1). The full evaluation uses 5,069 discrete comparisons and 20 eligible quantitative panels. The 351 designs with structural inputs support 1,763 comparisons and 12 eligible panels. We quantify overlap with Track 2A by antigen and source in Appendix H.

Table S7 separates pair counts from the individual observations used for screening. The training, validation and test rows describe the fixed development split. LOACO instead evaluates each eligible cluster in turn.

**Table S7:**
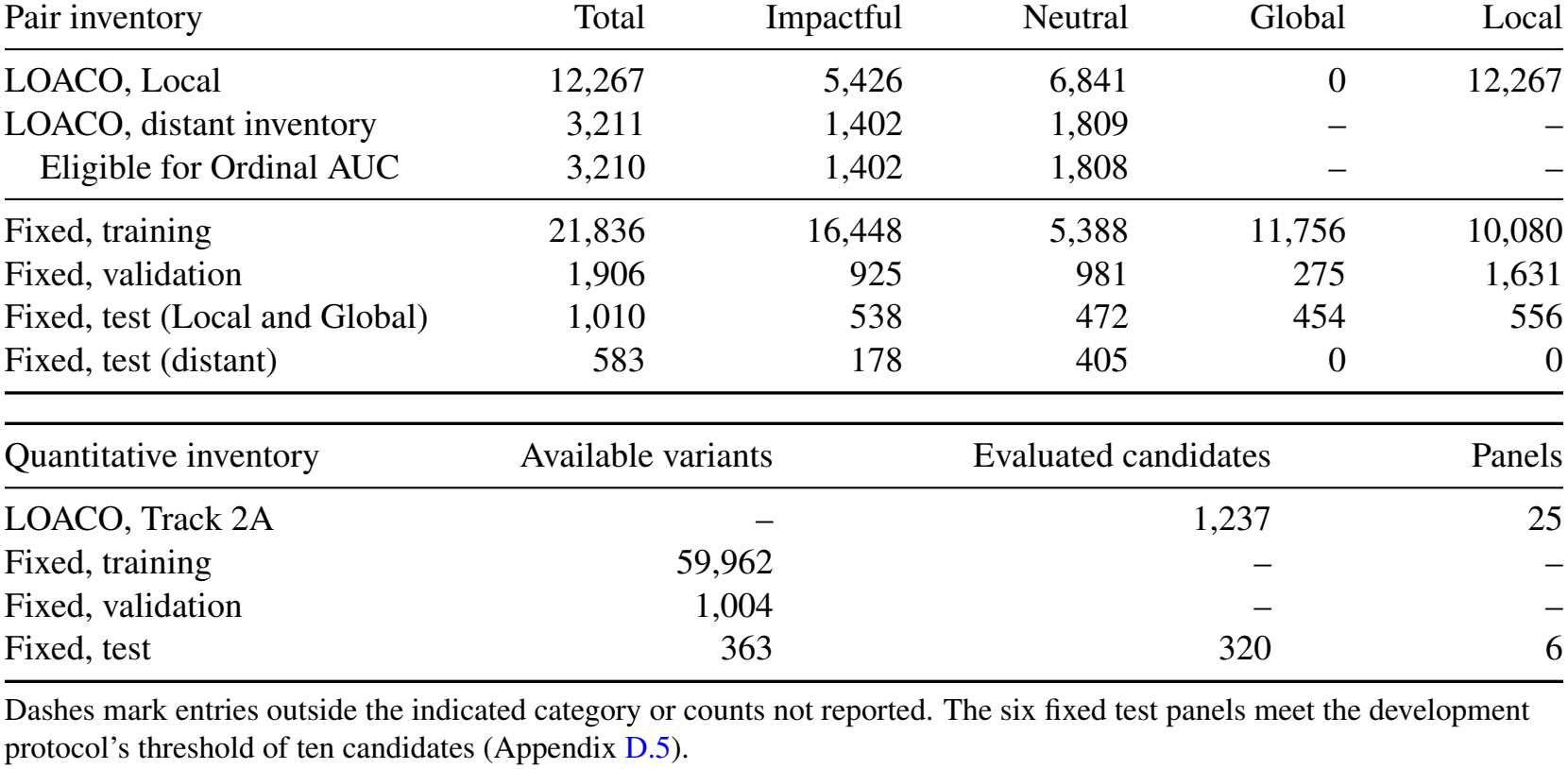
Core affinity comparisons and quantitative panels. The fixed partitions together contain 3,371 L1, 4,917 L2 and 3,979 L3 pairs (Fig. 1b). Of the 12,267 Local pairs, 12,257 belong to the 22 clusters containing at least five pairs. Distant pairs are reported separately.

| Pair inventory | Total | Impactful | Neutral | Global | Local |
|---|---|---|---|---|---|
| LOACO, Local | 12,267 | 5,426 | 6,841 | 0 | 12,267 |
| LOACO, distant inventory | 3,211 | 1,402 | 1,809 | – | – |
| Eligible for Ordinal AUC | 3,210 | 1,402 | 1,808 | – | – |
| Fixed, training | 21,836 | 16,448 | 5,388 | 11,756 | 10,080 |
| Fixed, validation | 1,906 | 925 | 981 | 275 | 1,631 |
| Fixed, test (Local and Global) | 1,010 | 538 | 472 | 454 | 556 |
| Fixed, test (distant) | 583 | 178 | 405 | 0 | 0 |
| Quantitative inventory | Available variants | Evaluated candidates | Panels |  |  |
| LOACO, Track 2A | – | 1,237 | 25 |  |  |
| Fixed, training | 59,962 | – | – |  |  |
| Fixed, validation | 1,004 | – | – |  |  |
| Fixed, test | 363 | 320 | 6 |  |  |

Dashes mark entries outside the indicated category or counts not reported. The six fixed test panels meet the development protocol’s threshold of ten candidates (Appendix D.5).

#### Transfer cohorts (Task 3)

The inventory in Table S8 includes auxiliary readouts as well as sources for the seven primary evaluations. A cataloged antigen group may have too little support to contribute to a metric. Table S28 distinguishes the antigens that enter the macro-average from the units held out during training.

**Table S8:** Three-state comparisons for relative experimental readouts, functional viral measurements and nanobody binding affinity. Relative readouts include 22,216 pairs for previously seen antigens and 7,663 for unseen antigens, including 1,019 NbBench Galectin-3 enrichment pairs. Nanobody *K_d_* measurements support 293 Global, 25 Local and 495 candidate comparisons across 46 antigen groups. The 520 within-antigen comparisons supply the nanobody transfer evaluation.

| **Modality / Cohort** | **Pairs** | **Imp.** (±1) | **Neu.** (0) | **Grps** | **Primary Evaluation Purpose** |
|---|---|---|---|---|---|
| DMS (AbAgym) | 16,754 | 7,097 | 9,657 | 11 | Interface deep mutational scan transfer |
| Enrichment (AbBiBench) | 8,634 | 3,495 | 5,139 | 4 | Paired Fv display enrichment transfer |
| ELISA (AbDesign) | 2,517 | 860 | 1,657 | 7 | Optical-density binding ratio transfer |
| Enrich. (NbBench VHH) | 1,019 | 515 | 504 | 1 | Unseen-antigen Galectin-3 VHH enrichment |
| ΔΔ*G* (AbDesign) | 938 | 512 | 426 | 12 | Mutational free-energy shift adaptation |
| *EC*<sub>50</sub> (Kothiwal) | 17 | 8 | 9 | 4 | Cell-surface titration concordance |
| Viral *IC*<sub>50</sub> (HIV-1, CoV) | 2,967 | 1,345 | 1,622 | 7 | Monomeric *K*<sub>*d*</sub> → trimeric neutralization |
| RBD Escape (SARS-CoV-2) | 8,336 | 4,275 | 4,061 | 4 | Antigen-side immune escape adaptation |
| VHH *K*<sub>*d*</sub> (8 sources) | 813 | 534 | 279 | 46 | Single-domain VHH ranking & transfer |

### B.6 Ranking and selection metrics

Direction and impact encode different aspects of a comparison. Exchanging the order of the two variants should reverse a directional prediction while leaving its estimated impact unchanged. For models that score both orientations, one can enforce these symmetries on directional scores *d* and impact scores *q* by taking

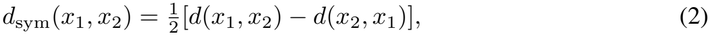

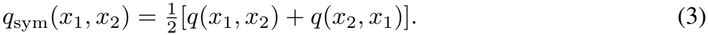

Sign AUC assesses the direction of impactful comparisons, whereas Impact AUC distinguishes impactful from operationally neutral comparisons. Selective Hit AUC compares positive effects with the remaining states. Ordinal AUC assesses the ordering across all three states.

For Ordinal AUC, the evaluator uses the submitted directional score *r_i_* for pair *i* and includes both orientations, (*r_i_, y_i_*) and (−*r_i_,* −*y_i_*). For target *g*, let *I_g,a_* be the resulting observations with label *a* ∈ {−1, 0, +1} and *n_g,a_* = |*I_g,a_*|. For each pair of observed classes *a < b*, we compute

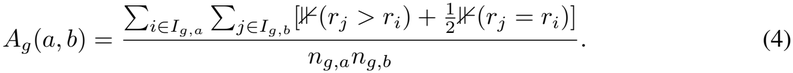

The evaluator weights each class comparison by the number of observation pairs it contributes,

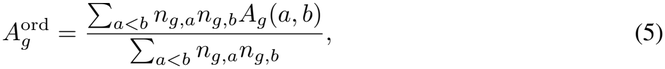

where the sums include only observed classes. Tied scores receive half credit. If all pairs are impactful, Ordinal AUC reduces to Sign AUC. If all are neutral, there is no ordering to evaluate. The equal weights in Fig. 1c apply to the resulting cluster scores.

For quantitative panels, Spearman correlation describes the ordering of candidates. Top-Binder AUC compares hits against the remaining candidates, with half credit for tied predictions. A hit satisfies

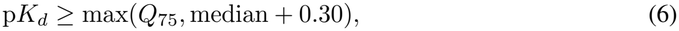

where *Q*_75_ and the median are measured within the panel. AUC requires both hits and non-hits. Precision@20% is the fraction of hits among the *k* highest-scoring candidates. Regret is the best measured p*K_d_* in the panel minus the best among these *k*. Under uniform selection, expected precision equals the panel hit fraction. Averaging these fractions gives the random reference.

#### Finite screening budgets

For *n* candidates, the Track 2A reference analysis uses *k* = max(1, round(0.2*n*)) and preserves input order for tied scores. The additional small-budget analysis uses up to three selections, min(3, ⌊*n/*3⌋). The design analysis uses *k* = ⌈0.2*n*⌉ for panels with at least five candidates and two distinct affinity values. Tied scores retain their input order. Thus the nominal 20% budget can imply different fractions in small panels. The common evaluation interface rounds up, so reproducing Track 2A requires the track-specific rule. The published scores for both AbLang2 predictors on three panels (HPr, matriptase and tissue factor) equal the panel hit fractions. We retain these six reported values when estimating uncertainty.

### B.7 Target-level aggregation and statistical uncertainty

For maturation, we pool the L1–L3 inventory and group pairs by antigen sequence cluster. Of 12,267 local pairs, 10 fall in clusters with fewer than five pairs. Two of the 22 remaining clusters contain only neutral pairs (142 in total). The other 20 contain 12,115 pairs and meet the requirement of at least two impactful pairs for Sign and Ordinal AUC. Impact AUC additionally requires at least two neutral pairs, leaving 19 clusters.

Figure 1c follows the same 20 clusters at all three stages. We rank clusters by summing the curated *K_d_* counts of their constituent antigen groups (Table S2). The three largest clusters account for 114,145 of 117,871 measurements and 8,523 of 12,115 local pairs. Eligibility rules and subsampling both affect the latter share. Each cluster contributes one score to the macro-average, giving these three clusters a combined weight of 3*/*20.

For the set G_elig_ of targets that meet the support requirements of metric *M*, we report

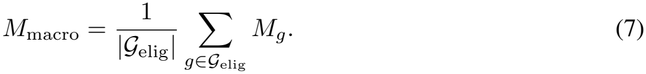

This is distinct from calculating the metric after pooling all comparisons. For each primary maturation metric, we resample eligible clusters with replacement 2,000 times and use the 2.5th and 97.5th percentiles of the bootstrap means as confidence limits. The empirical consequences of the aggregation choice are examined in Table S14. **Uncertainty for general screening.** We resample the 25 Track 2A panels with replacement 10,000 times (seed 42), using the same draw for all predictors. Each draw gives an unweighted mean per predictor and paired differences between means. We use the 2.5th and 97.5th percentiles of each distribution. The inputs are the published four-decimal panel scores. These descriptive intervals capture variation across panels conditional on the trained predictors. They do not adjust for choosing a leader among many models or for related targets across panels.

## C Reference predictors and molecular representations

### C.1 Reference predictors and evaluation coverage

Table S9 groups 20 sequence and ten structural predictors by their inputs. WT includes coordinates or features computed from a parental scaffold, which may be predicted. Chain tokens describe separate partners. A joint complex also supplies their relative placement.

**Table S9:** Reference model configurations and molecular input requirements. We group the 31 entries by the molecular information used by their scoring procedures. ZS: zero-shot; LLR: log-likelihood ratio; AAC: amino acid composition; PLM: protein language model; SASA: solvent-accessible surface area.

| **Model** | **Representation** | **Evaluation variants** | **WT scaffold** | **No.** |
|---|---|---|---|---|
| *Reference control (1 configuration)* |  |  |  |  |
| Random | None | Chance | No | 1 |
| *Sequence-only predictors (20 configurations)* |  |  |  |  |
| Biophys+AAC | Physicochemical descriptors and composition | Linear | No | 1 |
| *k*-mer | Dipeptide composition | Ridge | No | 1 |
| ESM2-150M [1] | Protein language model | ZS, binary probe | No | 2 |
| ESMC-300M [2] | Protein language model | Cosine (ZS), ZS, raw-difference binary, multi-scale binary, three-state hurdle | No | 5 |
| AbLang2-Paired [3] | Antibody language model | ZS, binary probe | No | 2 |
| ESMC+AbLang2 | Combined sequence embeddings | ZS | No | 1 |
| ESMC+AbLang2+LLR | Embeddings and residue likelihoods | Binary, hurdle, XGBoost, bilinear, Siamese | No | 5 |
| MINT-650M [39] | Multi-chain sequence context | ZS, three-state hurdle | No | 2 |
| LogiCA [40] | Cross-modal native logits | Three-state | No | 1 |
| *Partner-level structure-aware predictors (1 configuration)* |  |  |  |  |
| SaProt-650M [41] | Sequence and chain-level 3Di tokens | ZS | Yes | 1 |
| *Complex-conditioned predictors (9 configurations)* |  |  |  |  |
| PRODIGY+SASA [42] | Interface contacts and buried surface area | ZS | Yes | 1 |
| ProteinMPNN [5] | Inverse folding | ZS | Yes | 1 |
| ESM-IF1 [4] | Inverse folding | ZS | Yes | 1 |
| AntiFold [6] | Antibody inverse folding | ZS | Yes | 1 |
| SaProt-650M [41] | Structural tokens and interface features | Three-state hurdle | Yes | 1 |
| ANTIPASTI [9] | Normal-mode correlations | Three-state CNN | Yes | 1 |
| GearBind [11] | Geometric interface graph | Three-state GNN | Yes | 1 |
| WALLE-Affinity [7] | Structural and PLM features | Three-state | Yes | 1 |
| Node-LogiCA [43] | Native-logit interface graph | Three-state | Yes | 1 |
| **Total reference configurations** |  |  |  | **31** |

WT indicates the use of parental structural information at scoring time. The stated requirements apply to the implementations evaluated here.

Table S10 identifies the predictors eligible for each comparison. The full design cohort and both functional cohorts support sequence-based evaluation throughout. All predictors can be compared on the same 351 designs with structural inputs. For interventions on coordinates, we count the ten predictors that use structural features. Sequence-only scores are invariant to these interventions.

The scalar Ridge and MLP regressors, five impact heuristics and adaptation variants are additional controls. The four co-folding methods provide inputs to the structural predictors. We exclude the random reference and scalar controls when comparing rankings across the 30 reference predictors.

#### Reading the results tables

The tables use a common order for shared predictors. Rules separate families and additional controls. Hybrid denotes the ESMC+AbLang2+LLR features, 3S denotes three-state training and ZS denotes zero-shot scoring. Where paired scores appear, the caption specifies their order. Where used, bold and underlined scores highlight leading and runner-up values for the indicated comparison, respectively. Ties can arise at the displayed precision. These highlights describe point estimates.

**Table S10:** Evaluation coverage and primary results. Counts of 31 and 21 include the random reference. Rank comparisons exclude it. The structural diagnostics count predictors whose inputs change. Additional controls are listed separately in the corresponding tables.

| Evaluation | Entries | Results |
|---|---|---|
| Fixed joint holdout | 31 | Tables S16 and S17 |
| Five split designs | 31 | Table S12 |
| Matched test, four exposure levels | 30 | Table S13 |
| Target weighting | 31 | Table S14 |
| Local maturation and edit distance | 31 | Tables S18 and S19 |
| General screening, 25 panels | 31 | Table S25 |
| Effect margins and split cutoffs | 31 | Table S15 |
| Impact by mutation region | 31 | Table S20 |
| Design verification, 1,354 designs | 21 | Table S26 |
| Design verification, 351 matched designs | 31 | Table S27 |
| Bound and unbound WT scaffolds | 10 | Table S18 |
| Structural perturbations | 10 | Tables S22 and S24 |
| Co-folded complexes | 10 | Table S23 |
| Direct transfer, five structure-supported domains | 31 | Table S30 |
| Direct transfer, two sequence-only domains | 21 | Table S30 |
| Target-only training, by input availability | 19 or 14 | Table S31 |
| Matched adaptation | 8 or 4 | Table S29 |
| Mutation side, core comparisons | 31 | Table S33 |

### C.2 Sequence-based representations

Sequence models offer a starting point when structural information is unavailable. We extract per-residue embeddings and site log-probabilities for each unique chain, using deterministic FP32 inference with ESMC-300M (*D* = 960) [2], paired AbLang2 (*D* = 480) [3], and ESM2-150M (*D* = 640) [1]. MINT-650M provides joint multi-chain contextual representations from the antibody and antigen sequences without requiring structural coordinates [39]. LogiCA [40] uses cross-attention between sequence representations. It scores direction from changes in amino-acid logits at the edited site and impact from the symmetric KL divergence between partner-conditioned residue distributions.

Whole-chain pooling can obscure small local differences. To complement it, the supervised directional features include embedding differences at the edited sites. For a local comparison with mutation set M, 1 ≤ |M| ≤ 3, we define

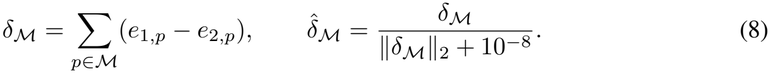

The feature vector combines these local features with mean-pooled chain differences, partner-context features *δ̂_M_*⊙*e̅*_partner_ and site-level ΔLLR (log-likelihood ratio differences). Together, they represent both the local change and the context in which it occurs.

For the linear and MLP impact probes, we instead use 32-component PCA projections of absolute local embedding and LLR differences, together with symmetric physicochemical features. Scalers, PCA bases and regularization grids (*C* ∈ {10*^−^*^4^*, …,* 10*^−^*^1^}) are fit within training folds.

### C.3 Experimental and predicted structural inputs

Structure-conditioned maturation predictors use parental WT scaffolds. We use 340 experimentally resolved complexes and 511 unbound inputs formed by pairing an IgFold [65] Fv or VHH structure with an experimental antigen structure. The matched maturation comparison uses 47 of the resolved scaffolds.

Many of these structures have long been public (Table S11). Omitting the crystal structure at inference does not establish that it was absent from a predictor’s pretraining data. We therefore distinguish the inputs supplied to the ranking model from possible prior exposure to related structures.

**Table S11:** Public availability of parental complexes. Entries count PDB structures released by each date. The matched set is a subset of the first row.

| Cohort | Total | 30 September 2021 | 1 June 2023 |
|---|---|---|---|
| All solved WT complexes | 340 | 324 (95.3%) | 337 (99.1%) |
| Matched maturation scaffolds | 47 | 43 (91.5%) | 46 (97.9%) |

To extend structural coverage, four co-folding predictors (AlphaFold 3 [33], Protenix, Chai-1 and Boltz-2 [34]) each generate ten poses per scaffold without explicit structural templates, yielding 34,040 predicted complexes. Where a reference is available, structural quality is assessed using DockQ [66] and its contact, interface RMSD and ligand RMSD components. The structural-quality evaluation uses the 340 experimental references, including the 47 in the local LOACO subset.

The pose-selection comparisons distinguish the performance of individual poses from the performance of ensembles. For individual poses, the benchmark considers Pose-0, expected single-pose performance, top-ipTM and top antibody–antigen interface ipTM. The ensemble conditions include uniform ten-pose aggregation, ipTM-softmax aggregation with weights *w_k_* ∝ exp(ipTM*_k_/τ*) (*τ* = 0.05), and confidence gating at ipTM ≥ 0.50. The 40-pose consensus pools the four predictors. Oracle best-DockQ selection is included as a reference-based diagnostic, not as a deployable selection rule.

The co-folded condition supplies no experimental complex to the ranking model. Appendix E.6 compares the quality of the predicted interfaces with the resulting mutation rankings.

### C.4 Structure-conditioned representations

Structural representations can describe the geometry of individual chains or the relative arrangement of the binding partners. SaProt-650M uses amino acid sequences and chain-level Foldseek 3Di tokens extracted from the available parental scaffold [41]. Its zero-shot score uses these chain-level representations, while the supervised three-state configuration additionally incorporates structural features, including interface distances and solvent accessibility.

For each pose, the physicochemical features include FreeSASA buried surface area and PRODIGY interface contacts within 5.5 Å [42]. Inverse-folding predictors use complex-minus-isolated-partner log-likelihoods (ESM-IF1, AntiFold and ProteinMPNN) [4–6].

The supervised predictors encode different aspects of the complex. ANTIPASTI [9] uses 64 × 64 dynamic cross-correlation maps from a 30-mode Gaussian network. GearBind [11] represents the interface with a three-layer relational graph over *K* = 40 *C_β_* patch nodes. WALLE-Affinity [7] combines structural features with protein language model representations. Node-LogiCA [43] updates residue representations through message passing within and across chains, using local geometry and physicochemical features to condition amino-acid logits.

### C.5 Learning objectives and prediction symmetries

Binary preference predictors are trained on impactful comparisons, while three-state predictors also account for operationally neutral pairs. For the probabilistic three-state reference formulation, we distinguish the probability of impact, *q* = *P* (|*y*| = 1), from the conditional probability of a beneficial effect, *p* = *P* (*y* = +1 | |*y*| = 1). Exchanging the two members of a pair leaves its impact unchanged but reverses its direction, motivating the constraints *q*(*x*_1_*, x*_2_) = *q*(*x*_2_*, x*_1_) and *p*(*x*_1_*, x*_2_) = 1 − *p*(*x*_2_*, x*_1_). The resulting class probabilities and expected signed label are

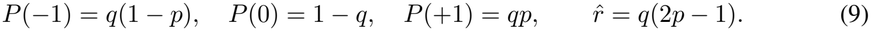

The factorization in Eq. 9 is one way to model the three outcomes. The reference suite includes linear, MLP, bilinear, Siamese, XGBoost and hurdle probes. The two predictors that operate directly on amino-acid logits combine three-state ranking within a scaffold with a four-point double-difference loss. They estimate impact from partner-induced changes in residue distributions, with contact weighting in the graph model.

### C.6 Training, validation and adaptation procedures

Supervised transformations are fitted within training folds. Hyperparameter selection uses the corresponding validation systems. For LOACO we designate every fifth remaining cluster in sorted order for validation, starting with the second, and remove lineages represented in the held-out systems from training. The scalar controls are additional regressors, excluded from correlations across the 30 predictors.

| Component | Reference configuration |
|---|---|
| Sequence encoders | Deterministic FP32 inference for ESMC-300M, ESM2-150M and paired AbLang2. Frozen predictors retain their parameters across splits. |
| Impact probes | Fold-specific scaling and 32 principal components for the linear and MLP probes. Regularization grid *C* ∈ {10<sup>−4</sup>, 10<sup>−3</sup>, 10<sup>−2</sup>, 10<sup>−1</sup>}. |
| Screening controls | Standardized features. Ridge penalties of 1, 10, 100, 1,000 or 5,000. The MLP uses hidden widths 128 and 32, penalty 10, early stopping and at most 60 iterations (seed 42). |
| Maturation | Global and Local training pairs for primary LOACO. Local pairs alone for perturbation and co-folding comparisons (Table S21). |
| Structural computation | Four methods each generate ten poses for each of 851 scaffolds, giving 34,040 poses. The 47 matched scaffolds contribute 1,880 of these poses. |

Direct transfer uses the affinity predictor without target labels. Target-only training fits the same configuration using measurements from the new domain. Adaptation uses both prior affinity training and target labels. The suite includes regularization toward the source parameters (*L*^2^-SP) [67] and residual adapters. Appendix G defines the matched comparisons.

## D Robustness of the evaluation framework

| Protocol | Local pairs | Averaging unit | Ordinal support |
|---|---|---|---|
| Fixed development test | 556 | Antigen | 4 of 5 |
| R1 random, R4 antigen, R5 joint | 12,267 each | Antigen | 21 of 23 |
| R2 disjoint complexes | 3,032 | Antigen | 19 of 21 |
| R3 antibody lineages | 10,967 | Antigen | 8 of 9 |
| C0–C3 fixed test pairs | 3,032 each | Antigen | 19 of 21 |
| Primary LOACO | 12,267 | Antigen cluster | 20 of 22 |

Ordinal support counts eligible systems among those with at least five pairs. The development test also includes 454 Global pairs. Under LOACO, 12,257 pairs meet the cluster size requirement and 12,115 contribute to Ordinal AUC.

### D.1 Sensitivity to molecular partitioning

R1 and R3–R5 use five folds. R3 requires two or more lineages per antigen. R2 assigns complexes to four folds within antigen-cluster and lineage strata and scores a pair only if both complexes share a test fold. R5 and LOACO differ in both folds and averaging units.

**Table S12:**
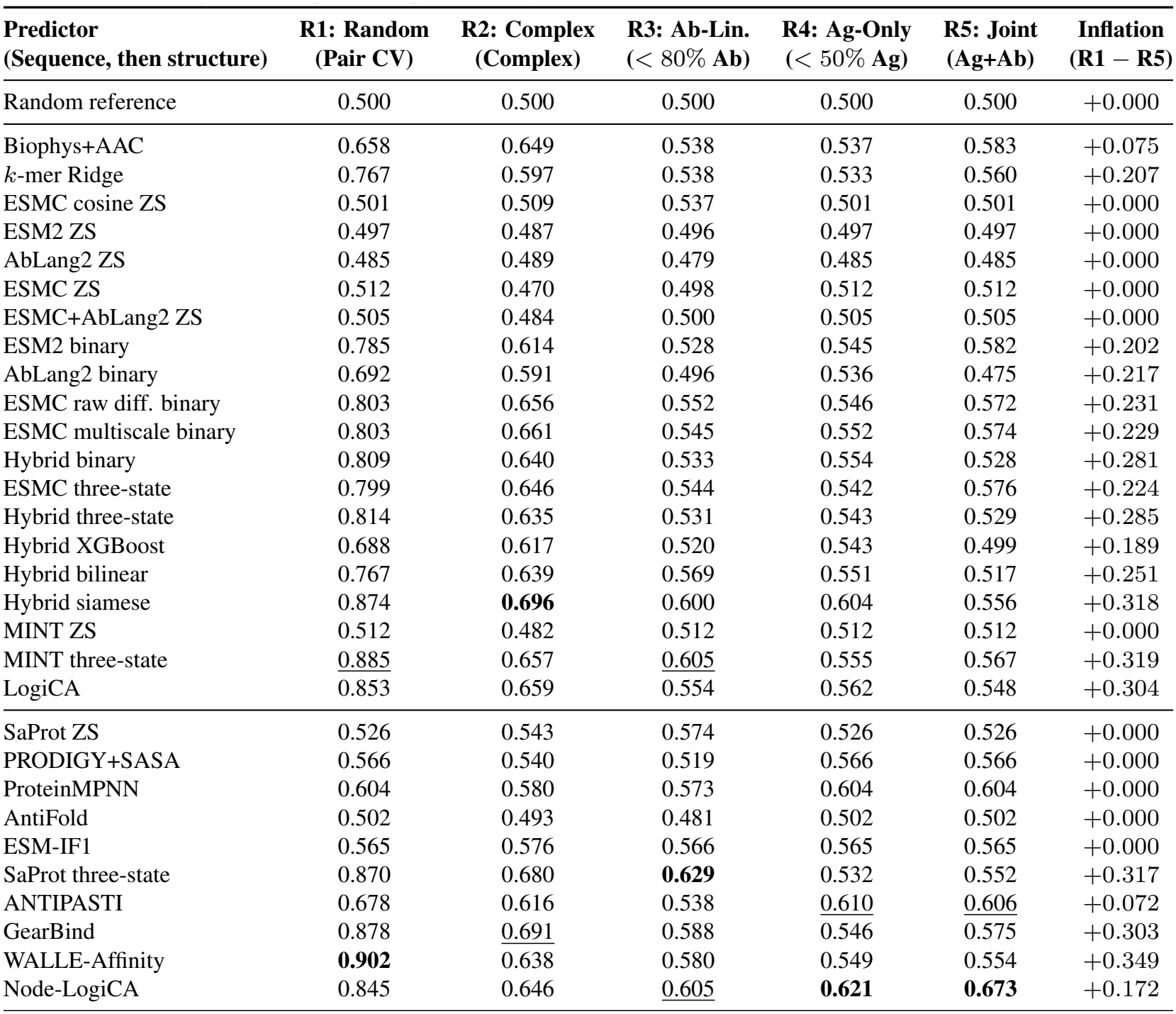
Local ranking under five split designs. We average Ordinal AUC over eligible antigens. The final column gives R1 minus R5. Across 30 predictors, R1 and R5 have Spearman *ρ* = 0.485 and Kendall *τ* = 0.364. Among the 19 supervised predictors, *ρ* = *−*0.049.

| **Predictor<br>(Sequence, then structure)** | **R1: Random<br>(Pair CV)** | **R2: Complex<br>(Complex)** | **R3: Ab-Lin.<br>(< 80% Ab)** | **R4: Ag-Only<br>(< 50% Ag)** | **R5: Joint<br>(Ag+Ab)** | **Inflation<br>(R1 − R5)** |
|---|---|---|---|---|---|---|
| Random reference | 0.500 | 0.500 | 0.500 | 0.500 | 0.500 | +0.000 |
| Biophys+AAC | 0.658 | 0.649 | 0.538 | 0.537 | 0.583 | +0.075 |
| *k*-mer Ridge | 0.767 | 0.597 | 0.538 | 0.533 | 0.560 | +0.207 |
| ESMC cosine ZS | 0.501 | 0.509 | 0.537 | 0.501 | 0.501 | +0.000 |
| ESM2 ZS | 0.497 | 0.487 | 0.496 | 0.497 | 0.497 | +0.000 |
| AbLang2 ZS | 0.485 | 0.489 | 0.479 | 0.485 | 0.485 | +0.000 |
| ESMC ZS | 0.512 | 0.470 | 0.498 | 0.512 | 0.512 | +0.000 |
| ESMC+AbLang2 ZS | 0.505 | 0.484 | 0.500 | 0.505 | 0.505 | +0.000 |
| ESM2 binary | 0.785 | 0.614 | 0.528 | 0.545 | 0.582 | +0.202 |
| AbLang2 binary | 0.692 | 0.591 | 0.496 | 0.536 | 0.475 | +0.217 |
| ESMC raw diff. binary | 0.803 | 0.656 | 0.552 | 0.546 | 0.572 | +0.231 |
| ESMC multiscale binary | 0.803 | 0.661 | 0.545 | 0.552 | 0.574 | +0.229 |
| Hybrid binary | 0.809 | 0.640 | 0.533 | 0.554 | 0.528 | +0.281 |
| ESMC three-state | 0.799 | 0.646 | 0.544 | 0.542 | 0.576 | +0.224 |
| Hybrid three-state | 0.814 | 0.635 | 0.531 | 0.543 | 0.529 | +0.285 |
| Hybrid XGBoost | 0.688 | 0.617 | 0.520 | 0.543 | 0.499 | +0.189 |
| Hybrid bilinear | 0.767 | 0.639 | 0.569 | 0.551 | 0.517 | +0.251 |
| Hybrid siamese | 0.874 | **0.696** | 0.600 | 0.604 | 0.556 | +0.318 |
| MINT ZS | 0.512 | 0.482 | 0.512 | 0.512 | 0.512 | +0.000 |
| MINT three-state | 0.885 | 0.657 | 0.605 | 0.555 | 0.567 | +0.319 |
| LogiCA | 0.853 | 0.659 | 0.554 | 0.562 | 0.548 | +0.304 |
| SaProt ZS | 0.526 | 0.543 | 0.574 | 0.526 | 0.526 | +0.000 |
| PRODIGY+SASA | 0.566 | 0.540 | 0.519 | 0.566 | 0.566 | +0.000 |
| ProteinMPNN | 0.604 | 0.580 | 0.573 | 0.604 | 0.604 | +0.000 |
| AntiFold | 0.502 | 0.493 | 0.481 | 0.502 | 0.502 | +0.000 |
| ESM-IF1 | 0.565 | 0.576 | 0.566 | 0.565 | 0.565 | +0.000 |
| SaProt three-state | 0.870 | 0.680 | **0.629** | 0.532 | 0.552 | +0.317 |
| ANTIPASTI | 0.678 | 0.616 | 0.538 | 0.610 | 0.606 | +0.072 |
| GearBind | 0.878 | 0.691 | 0.588 | 0.546 | 0.575 | +0.303 |
| WALLE-Affinity | **0.902** | 0.638 | 0.580 | 0.549 | 0.554 | +0.349 |
| Node-LogiCA | 0.845 | 0.646 | 0.605 | **0.621** | **0.673** | +0.172 |

### D.2 Training exposure on identical test examples

We fix the 3,032 R2 test pairs from 21 antigens. C0 and C1 restrict the joint (R5) and antigen-only (R4) predictions to those pairs. C2 reuses R2, allowing familiar scaffolds while keeping complexes disjoint. C3 permits shared complexes. No training set includes a test pair in either orientation. The four regimes hold test composition fixed but can differ in training composition.

For each unordered predictor pair we count a reversal when its relative order changes between C3 and C0. Figure S3 shows the two scores for each predictor. Before rounding the AUCs, we count 132 reversals among 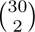 = 435 pairs and 71 among the 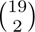 = 171 pairs of supervised predictors. The latter restriction excludes frozen scores that cannot change with training exposure. Model pairs share predictors and therefore do not constitute independent trials.

Using 5,000 paired bootstrap draws (seed 42), we quantify agreement with C3. Rank correlation is 0.880 for C2 (95% interval 0.689–0.935) and 0.503 for C0 (0.027–0.681). For 16 of the 19 supervised methods, the C3 minus C2 increment exceeds the C2 minus C0 increment. Median increments across the corresponding columns of Table S13 are 0.192 and 0.102 Ordinal AUC, respectively. These are descriptive contrasts of the training regimes.

**Table S13:**
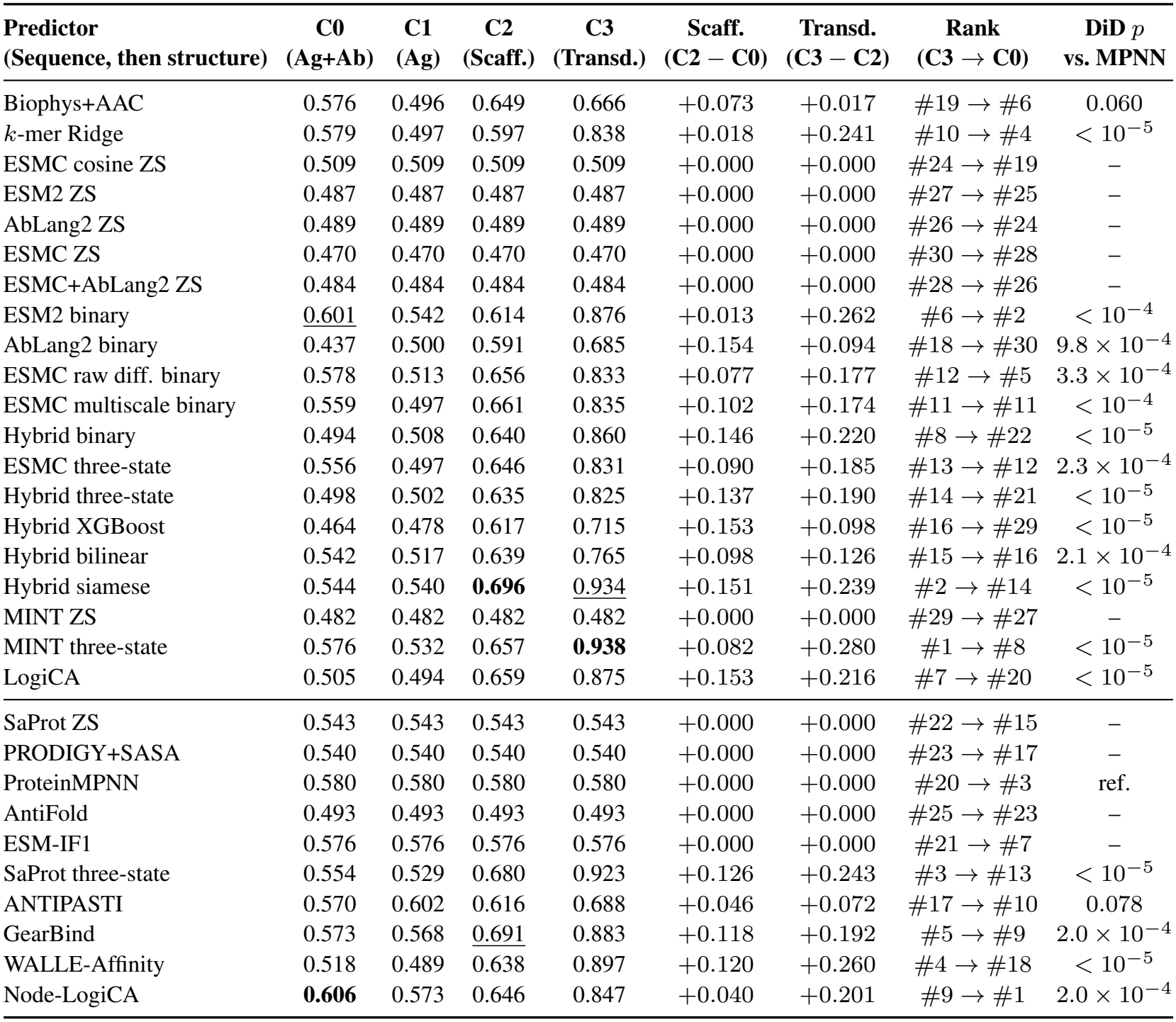
Training exposure on the same 3,032 pairs. C0–C3 report macro Ordinal AUC. The final column compares each predictor’s score change with ProteinMPNN’s using a paired Wilcoxon test.

| **Predictor<br>(Sequence, then structure)** | **C0<br>(Ag+Ab)** | **C1<br>(Ag)** | **C2<br>(Scaff.)** | **C3<br>(Transd.)** | **Scaff.<br>(C2 − C0)** | **Transd.<br>(C3 − C2)** | **Rank<br>(C3 → C0)** | **DiD** *p*<br>**vs. MPNN** |
|---|---|---|---|---|---|---|---|---|
| Biophys+AAC | 0.576 | 0.496 | 0.649 | 0.666 | +0.073 | +0.017 | #19 → #6 | 0.060 |
| *k*-mer Ridge | 0.579 | 0.497 | 0.597 | 0.838 | +0.018 | +0.241 | #10 → #4 | < 10<sup>−5</sup> |
| ESMC cosine ZS | 0.509 | 0.509 | 0.509 | 0.509 | +0.000 | +0.000 | #24 → #19 | – |
| ESM2 ZS | 0.487 | 0.487 | 0.487 | 0.487 | +0.000 | +0.000 | #27 → #25 | – |
| AbLang2 ZS | 0.489 | 0.489 | 0.489 | 0.489 | +0.000 | +0.000 | #26 → #24 | – |
| ESMC ZS | 0.470 | 0.470 | 0.470 | 0.470 | +0.000 | +0.000 | #30 → #28 | – |
| ESMC+AbLang2 ZS | 0.484 | 0.484 | 0.484 | 0.484 | +0.000 | +0.000 | #28 → #26 | – |
| ESM2 binary | 0.601 | 0.542 | 0.614 | 0.876 | +0.013 | +0.262 | #6 → #2 | < 10<sup>−4</sup> |
| AbLang2 binary | 0.437 | 0.500 | 0.591 | 0.685 | +0.154 | +0.094 | #18 → #30 | 9.8 × 10<sup>−4</sup> |
| ESMC raw diff. binary | 0.578 | 0.513 | 0.656 | 0.833 | +0.077 | +0.177 | #12 → #5 | 3.3 × 10<sup>−4</sup> |
| ESMC multiscale binary | 0.559 | 0.497 | 0.661 | 0.835 | +0.102 | +0.174 | #11 → #11 | < 10<sup>−4</sup> |
| Hybrid binary | 0.494 | 0.508 | 0.640 | 0.860 | +0.146 | +0.220 | #8 → #22 | < 10<sup>−5</sup> |
| ESMC three-state | 0.556 | 0.497 | 0.646 | 0.831 | +0.090 | +0.185 | #13 → #12 | 2.3 × 10<sup>−4</sup> |
| Hybrid three-state | 0.498 | 0.502 | 0.635 | 0.825 | +0.137 | +0.190 | #14 → #21 | < 10<sup>−5</sup> |
| Hybrid XGBoost | 0.464 | 0.478 | 0.617 | 0.715 | +0.153 | +0.098 | #16 → #29 | < 10<sup>−5</sup> |
| Hybrid bilinear | 0.542 | 0.517 | 0.639 | 0.765 | +0.098 | +0.126 | #15 → #16 | 2.1 × 10<sup>−4</sup> |
| Hybrid siamese | 0.544 | 0.540 | **0.696** | 0.934 | +0.151 | +0.239 | #2 → #14 | < 10<sup>−5</sup> |
| MINT ZS | 0.482 | 0.482 | 0.482 | 0.482 | +0.000 | +0.000 | #29 → #27 | – |
| MINT three-state | 0.576 | 0.532 | 0.657 | **0.938** | +0.082 | +0.280 | #1 → #8 | < 10<sup>−5</sup> |
| LogiCA | 0.505 | 0.494 | 0.659 | 0.875 | +0.153 | +0.216 | #7 → #20 | < 10<sup>−5</sup> |
| SaProt ZS | 0.543 | 0.543 | 0.543 | 0.543 | +0.000 | +0.000 | #22 → #15 | – |
| PRODIGY+SASA | 0.540 | 0.540 | 0.540 | 0.540 | +0.000 | +0.000 | #23 → #17 | – |
| ProteinMPNN | 0.580 | 0.580 | 0.580 | 0.580 | +0.000 | +0.000 | #20 → #3 | ref. |
| AntiFold | 0.493 | 0.493 | 0.493 | 0.493 | +0.000 | +0.000 | #25 → #23 | – |
| ESM-IF1 | 0.576 | 0.576 | 0.576 | 0.576 | +0.000 | +0.000 | #21 → #7 | – |
| SaProt three-state | 0.554 | 0.529 | 0.680 | 0.923 | +0.126 | +0.243 | #3 → #13 | < 10<sup>−5</sup> |
| ANTIPASTI | 0.570 | 0.602 | 0.616 | 0.688 | +0.046 | +0.072 | #17 → #10 | 0.078 |
| GearBind | 0.573 | 0.568 | 0.691 | 0.883 | +0.118 | +0.192 | #5 → #9 | 2.0 × 10<sup>−4</sup> |
| WALLE-Affinity | 0.518 | 0.489 | 0.638 | 0.897 | +0.120 | +0.260 | #4 → #18 | < 10<sup>−5</sup> |
| Node-LogiCA | **0.606** | 0.573 | 0.646 | 0.847 | +0.040 | +0.201 | #9 → #1 | 2.0 × 10<sup>−4</sup> |

**Figure S3:**
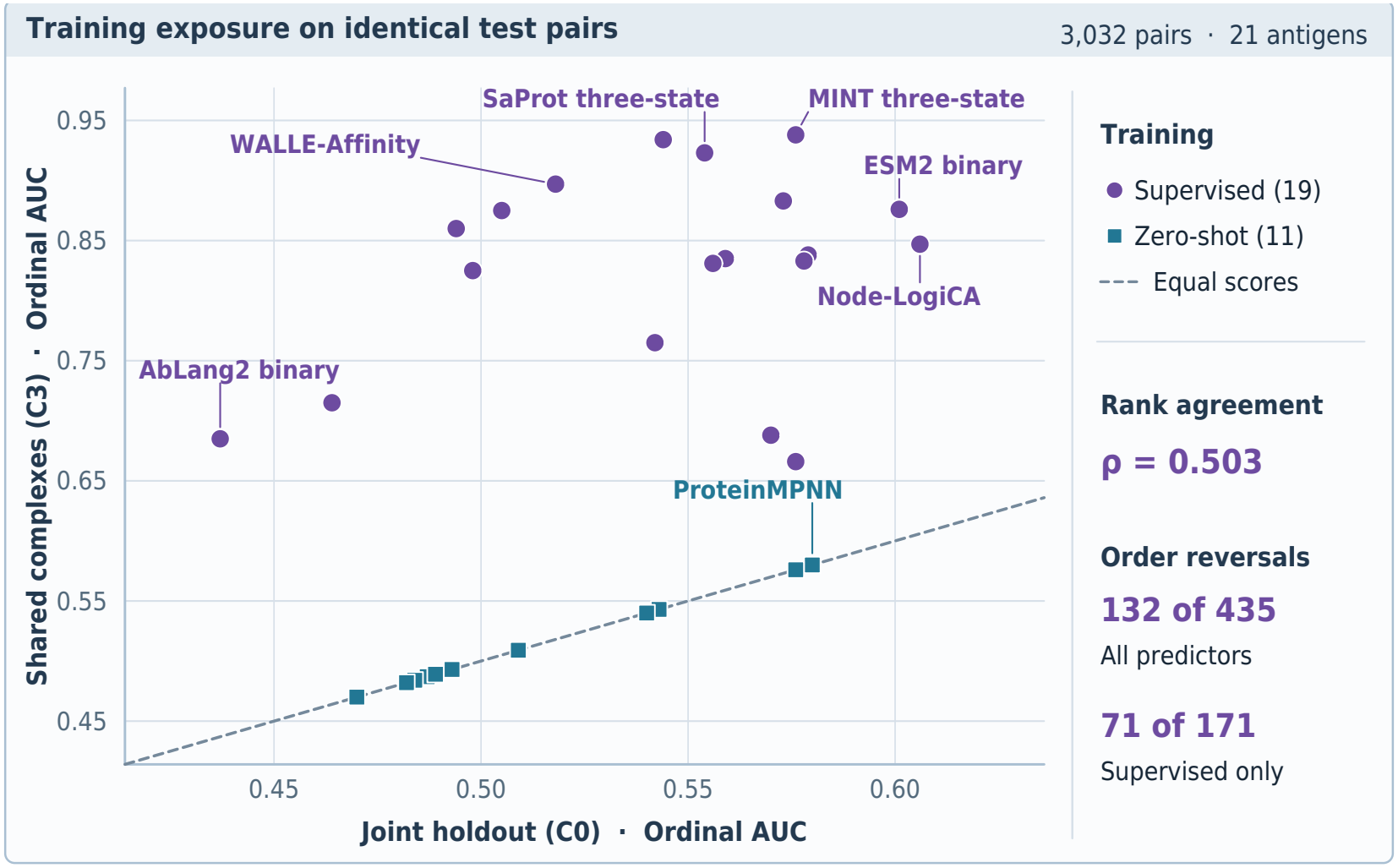
Training exposure on a fixed test set. Each point gives one predictor’s macro Ordinal AUC under joint holdout (C0) and shared-complex training (C3). Points above the diagonal score higher under C3. Zero-shot predictors retain the same scores even as their ranks change. The counts refer to pairs of predictors whose ordering reverses between C3 and C0 (Table S13).

### D.3 Sensitivity to target-level aggregation

Across the 30 predictors, the Spearman correlation between pooled and macro rankings is 0.721 on the fixed split and 0.229 under LOACO (Table S14). A pooled result weights densely sampled systems more heavily. A macro-average gives each eligible antigen or cluster equal weight.

**Table S14:** Target-level and pooled Ordinal AUC. TSLP contributes 82.9% of the 556 fixed-split pairs. The LOACO inventory contains 12,267 pairs. Differences are pooled minus macro scores.

| **Predictor** | **Fixed Unseen-Ag Local (**5 **Ags,** *n* = 556**)** |  |  | **LOACO-Local (**22 **Clusters,** *n* = 12,267**)** |  |  |
|  | **Macro Ord** | **Pooled Ord** | Δ **(Pool**−**Mac)** | **Macro Ord** | **Pooled Ord** | Δ **(Pool**−**Mac)** |
|---|---|---|---|---|---|---|
| Random reference | 0.500 | 0.500 | +0.000 | 0.500 | 0.500 | +0.000 |
| Biophys+AAC | 0.605 | 0.529 | −0.075 | 0.483 | 0.502 | +0.019 |
| *k*-mer Ridge | 0.503 | 0.476 | −0.028 | 0.445 | 0.526 | +0.081 |
| ESMC cosine ZS | 0.396 | 0.413 | +0.017 | 0.495 | 0.523 | +0.027 |
| ESM2 ZS | 0.459 | 0.503 | +0.044 | 0.499 | 0.487 | −0.012 |
| AbLang2 ZS | 0.486 | 0.523 | +0.036 | 0.484 | 0.509 | +0.025 |
| ESMC ZS | 0.468 | 0.495 | +0.027 | 0.514 | 0.499 | −0.015 |
| ESMC+AbLang2 ZS | 0.493 | 0.503 | +0.010 | 0.506 | 0.509 | +0.003 |
| ESM2 binary | 0.574 | 0.505 | −0.069 | 0.445 | 0.502 | +0.057 |
| AbLang2 binary | 0.446 | 0.370 | −0.076 | 0.464 | 0.526 | +0.062 |
| ESMC raw diff. binary | 0.547 | 0.569 | +0.022 | 0.471 | 0.510 | +0.038 |
| ESMC multiscale binary | 0.710 | 0.701 | −0.009 | 0.497 | 0.528 | +0.030 |
| Hybrid binary | 0.682 | 0.611 | −0.071 | 0.503 | 0.486 | −0.017 |
| ESMC three-state | 0.711 | 0.733 | +0.021 | 0.498 | 0.524 | +0.026 |
| Hybrid three-state | 0.678 | 0.630 | −0.048 | 0.503 | 0.487 | −0.016 |
| Hybrid XGBoost | 0.667 | 0.587 | −0.080 | 0.404 | 0.544 | +0.140 |
| Hybrid bilinear | 0.598 | 0.566 | −0.032 | 0.460 | 0.546 | +0.086 |
| Hybrid siamese | 0.620 | 0.499 | −0.121 | 0.473 | 0.547 | +0.074 |
| MINT ZS | 0.555 | 0.530 | −0.024 | 0.513 | 0.607 | +0.093 |
| MINT three-state | 0.438 | 0.576 | +0.138 | 0.501 | 0.539 | +0.038 |
| LogiCA | 0.628 | 0.562 | −0.065 | 0.490 | 0.541 | +0.051 |
| SaProt ZS | 0.498 | 0.466 | −0.031 | 0.533 | 0.634 | +0.100 |
| PRODIGY+SASA | 0.633 | **0.760** | +0.127 | 0.562 | 0.491 | −0.071 |
| ProteinMPNN | 0.572 | 0.582 | +0.010 | **0.616** | 0.624 | +0.008 |
| AntiFold | 0.497 | 0.555 | +0.058 | 0.503 | 0.533 | +0.030 |
| ESM-IF1 | 0.461 | 0.605 | +0.144 | 0.574 | 0.643 | +0.069 |
| SaProt three-state | **0.754** | 0.641 | −0.112 | 0.490 | 0.506 | +0.016 |
| ANTIPASTI | 0.667 | 0.714 | +0.048 | 0.528 | 0.525 | −0.003 |
| GearBind | 0.634 | 0.671 | +0.036 | 0.552 | 0.571 | +0.019 |
| WALLE-Affinity | 0.523 | 0.610 | +0.086 | 0.491 | 0.522 | +0.031 |
| Node-LogiCA | 0.660 | 0.739 | +0.078 | 0.583 | **0.644** | +0.061 |

### D.4 Robustness to effect-size margins and clustering thresholds

The margin analysis uses within-panel comparisons from the quantitative screening cohort. We reuse the predictions and reapply each pair of margins, changing which comparisons receive a label. At the default margins, ProteinMPNN scores 0.557 on these comparisons and 0.616 on the Local maturation task, which restricts edits to L1–L3. The two scores have different denominators.

Across alternative margins, agreement with the default panel ranking ranges from *ρ* = 0.932 to 0.973 (Fig. S4). The separate identity analysis varies how molecular systems are held out and uses its own eight-cluster baseline. Neither diagnostic estimates the stability of the full LOACO leaderboard under retraining.

**Figure S4:**
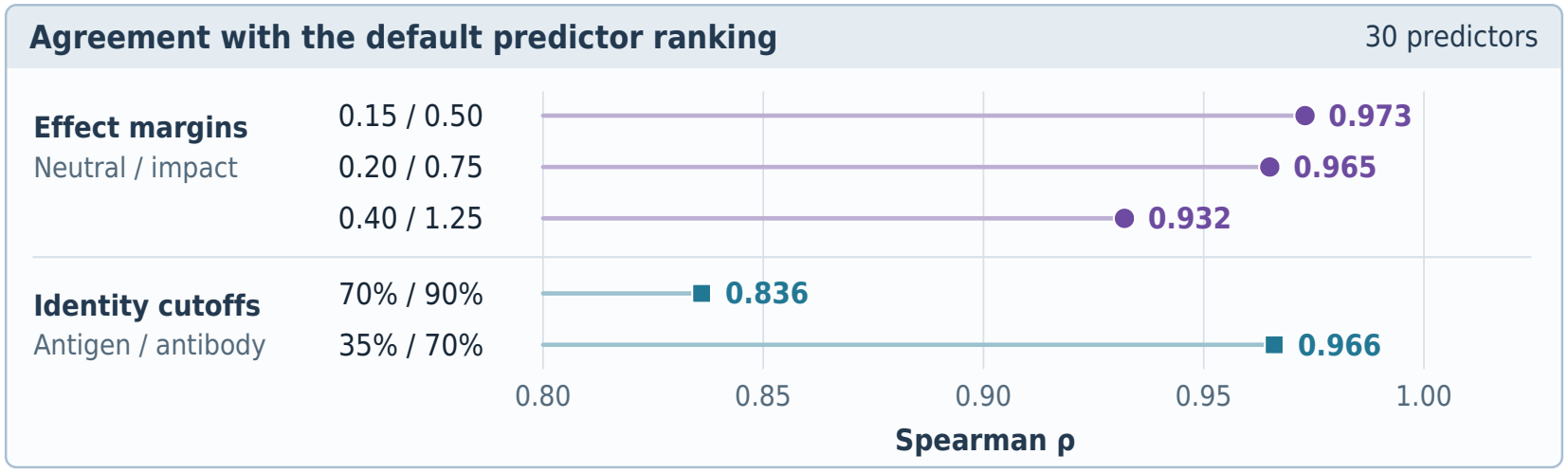
Sensitivity to effect margins and sequence clustering. Each point compares the ordering of 30 predictors with the default ranking. The upper rows vary the neutral and impactful margins from 0.30 and 1.00. The lower rows vary the antigen and antibody identity cutoffs from 50% and 80% on the same eight clusters (Table S15).

**Table S15:** Sensitivity of Ordinal AUC to label margins and holdouts. The margin columns contain 33,333, 28,906, 29,634 and 31,808 labelled comparisons, respectively. The final columns use antigen/antibody identities of 70/90%, 50/80% and 35/70% on eight clusters. Rank correlations with the default identity split are 0.836 and 0.966 for the loose and strict settings.

| **Predictor** | **Panel margins** (*m*<sub>neu</sub>, *m*) |  |  |  | **Holdout Identity Cutoffs (8 cl.)** |  |  |
|  | **0.15/0.50** | **0.20/0.75** | **0.30/1.00** | **0.40/1.25** | **Loose** | **Canon.** | **Strict** |
|---|---|---|---|---|---|---|---|
| Random reference | 0.500 | 0.500 | 0.500 | 0.500 | 0.500 | 0.500 | 0.500 |
| Biophys+AAC | 0.483 | 0.482 | 0.483 | 0.500 | 0.579 | 0.619 | 0.591 |
| *k*-mer Ridge | 0.488 | 0.479 | 0.486 | 0.492 | 0.542 | 0.559 | 0.540 |
| ESMC cosine ZS | 0.547 | 0.541 | 0.550 | 0.539 | 0.473 | 0.473 | 0.473 |
| ESM2 ZS | 0.470 | 0.472 | 0.468 | 0.461 | 0.499 | 0.499 | 0.499 |
| AbLang2 ZS | 0.460 | 0.459 | 0.462 | 0.460 | 0.498 | 0.498 | 0.498 |
| ESMC ZS | 0.502 | 0.507 | 0.491 | 0.487 | 0.515 | 0.515 | 0.515 |
| ESMC+AbLang2 ZS | 0.485 | 0.488 | 0.476 | 0.472 | 0.512 | 0.512 | 0.512 |
| ESM2 binary | 0.504 | 0.505 | 0.507 | 0.507 | 0.539 | 0.563 | 0.532 |
| AbLang2 binary | 0.482 | 0.477 | 0.474 | 0.492 | 0.507 | 0.525 | 0.534 |
| ESMC raw diff. binary | 0.442 | 0.449 | 0.442 | 0.459 | 0.506 | 0.562 | 0.562 |
| ESMC multiscale binary | 0.487 | 0.486 | 0.483 | 0.478 | 0.524 | 0.570 | 0.557 |
| Hybrid binary | 0.485 | 0.484 | 0.477 | 0.485 | 0.521 | 0.520 | 0.527 |
| ESMC three-state | 0.468 | 0.471 | 0.475 | 0.487 | 0.533 | 0.578 | 0.562 |
| Hybrid three-state | 0.484 | 0.483 | 0.479 | 0.485 | 0.530 | 0.529 | 0.529 |
| Hybrid XGBoost | 0.446 | 0.439 | 0.431 | 0.434 | 0.452 | 0.518 | 0.536 |
| Hybrid bilinear | 0.482 | 0.488 | 0.487 | 0.485 | 0.543 | 0.544 | 0.536 |
| Hybrid siamese | 0.526 | 0.525 | 0.526 | 0.529 | 0.496 | 0.596 | 0.567 |
| MINT ZS | 0.462 | 0.461 | 0.462 | 0.471 | 0.514 | 0.514 | 0.514 |
| MINT three-state | 0.530 | 0.535 | 0.533 | 0.521 | 0.575 | 0.605 | 0.590 |
| LogiCA | 0.503 | 0.504 | 0.497 | 0.507 | 0.551 | 0.595 | 0.582 |
| SaProt ZS | 0.509 | 0.507 | 0.502 | 0.487 | 0.499 | 0.499 | 0.499 |
| PRODIGY+SASA | 0.550 | 0.554 | 0.547 | 0.549 | **0.684** | **0.684** | **0.684** |
| ProteinMPNN | 0.553 | 0.553 | 0.557 | 0.552 | 0.583 | 0.583 | 0.583 |
| AntiFold | 0.503 | 0.509 | 0.493 | 0.492 | 0.485 | 0.485 | 0.485 |
| ESM-IF1 | 0.549 | 0.550 | 0.545 | 0.535 | 0.573 | 0.573 | 0.573 |
| SaProt three-state | 0.470 | 0.473 | 0.473 | 0.481 | 0.477 | 0.463 | 0.484 |
| ANTIPASTI | 0.545 | 0.544 | 0.547 | 0.545 | 0.567 | 0.598 | 0.596 |
| GearBind | **0.567** | **0.564** | **0.566** | **0.564** | 0.569 | 0.608 | 0.570 |
| WALLE-Affinity | 0.498 | 0.501 | 0.495 | 0.515 | 0.547 | 0.571 | 0.568 |
| Node-LogiCA | 0.548 | 0.547 | 0.545 | 0.540 | 0.621 | 0.630 | 0.626 |
| Scalar Ridge | 0.480 | 0.483 | 0.476 | 0.482 | – | – | – |
| Scalar MLP | 0.518 | 0.516 | 0.508 | 0.497 | – | – | – |

### D.5 Fixed unseen-antigen development benchmark

The fixed test contains 556 Local pairs, 82.9% from TSLP. Five antigens have at least five pairs, four support Sign and Ordinal AUC, and three support Impact AUC. Of 363 variants, 320 fall in six panels of at least ten candidates. The other 43 span 23 smaller groups (Tables S16 and S17).

**Table S16:** Fixed development scores. We average Local scores over eligible antigens and screening AUC over six panels. The final columns report Global, nanobody and cross-assay results.

| **Baseline Model** | **Local L1–L3 Macro (**5 **Ags,** *n* = 556**)** |  |  | **Panels** | **Global** | **VHH** | **Cross-** |
|  | **Sign** | **Impact** | **Ordinal** | **Top-Bind** | **AUC** | **ZS** | **Mod.** |
|---|---|---|---|---|---|---|---|
| Random reference | 0.500 | 0.500 | 0.500 | 0.500 | 0.500 | 0.500 | 0.500 |
| Biophys+AAC | 0.589 | 0.511 | 0.605 | 0.507 | 0.150 | 0.503 | 0.543 |
| *k*-mer Ridge | 0.467 | 0.593 | 0.503 | 0.559 | 0.231 | 0.428 | 0.528 |
| ESMC cosine ZS | 0.276 | 0.371 | 0.396 | 0.543 | 0.736 | 0.525 | 0.515 |
| ESM2 ZS | 0.433 | 0.475 | 0.459 | 0.455 | 0.792 | 0.527 | 0.499 |
| AbLang2 ZS | 0.504 | 0.472 | 0.486 | 0.519 | 0.680 | 0.500 | 0.517 |
| ESMC ZS | 0.384 | 0.488 | 0.468 | 0.472 | 0.768 | 0.558 | 0.531 |
| ESMC+AbLang2 ZS | 0.476 | 0.481 | 0.493 | 0.476 | 0.769 | 0.558 | 0.538 |
| ESM2 binary | 0.541 | 0.414 | 0.574 | 0.520 | 0.268 | 0.649 | 0.548 |
| AbLang2 binary | 0.406 | 0.518 | 0.446 | 0.408 | 0.214 | 0.500 | 0.559 |
| ESMC raw diff. binary | 0.532 | 0.407 | 0.547 | 0.578 | 0.219 | 0.464 | 0.460 |
| ESMC multiscale binary | 0.798 | 0.596 | 0.710 | **0.611** | 0.202 | 0.414 | 0.480 |
| Hybrid binary | 0.721 | 0.480 | 0.682 | 0.535 | 0.423 | 0.393 | 0.505 |
| ESMC three-state | 0.784 | 0.577 | 0.711 | 0.601 | 0.219 | 0.442 | 0.479 |
| Hybrid three-state | 0.722 | 0.492 | 0.678 | 0.525 | 0.423 | 0.435 | 0.481 |
| Hybrid XGBoost | 0.700 | 0.503 | 0.667 | 0.491 | 0.549 | 0.453 | 0.458 |
| Hybrid bilinear | 0.661 | 0.527 | 0.598 | 0.542 | 0.185 | 0.502 | 0.498 |
| Hybrid siamese | 0.647 | 0.515 | 0.620 | 0.560 | 0.457 | 0.545 | 0.490 |
| MINT ZS | 0.532 | 0.537 | 0.555 | 0.475 | 0.689 | 0.577 | 0.512 |
| MINT three-state | 0.404 | 0.424 | 0.438 | 0.549 | 0.109 | 0.536 | 0.468 |
| LogiCA | 0.651 | 0.576 | 0.628 | 0.543 | 0.823 | 0.558 | **0.652** |
| SaProt ZS | 0.461 | 0.485 | 0.498 | 0.430 | 0.777 | 0.541 | 0.541 |
| PRODIGY+SASA | 0.693 | 0.670 | 0.633 | 0.561 | **0.880** | 0.438 | 0.513 |
| ProteinMPNN | 0.594 | 0.530 | 0.572 | 0.480 | 0.461 | 0.485 | 0.540 |
| AntiFold | 0.532 | 0.396 | 0.497 | 0.472 | 0.769 | 0.540 | 0.465 |
| ESM-IF1 | 0.496 | 0.631 | 0.461 | 0.541 | 0.221 | 0.437 | 0.536 |
| SaProt three-state | **0.835** | 0.648 | **0.754** | 0.561 | 0.085 | 0.395 | 0.476 |
| ANTIPASTI | 0.690 | **0.783** | 0.667 | 0.486 | 0.170 | 0.527 | 0.571 |
| GearBind | 0.634 | 0.563 | 0.634 | 0.518 | 0.693 | **0.665** | 0.542 |
| WALLE-Affinity | 0.542 | 0.599 | 0.523 | 0.511 | 0.400 | 0.527 | 0.495 |
| Node-LogiCA | 0.693 | 0.687 | 0.660 | 0.565 | 0.838 | 0.560 | 0.551 |

**Figure S5:**
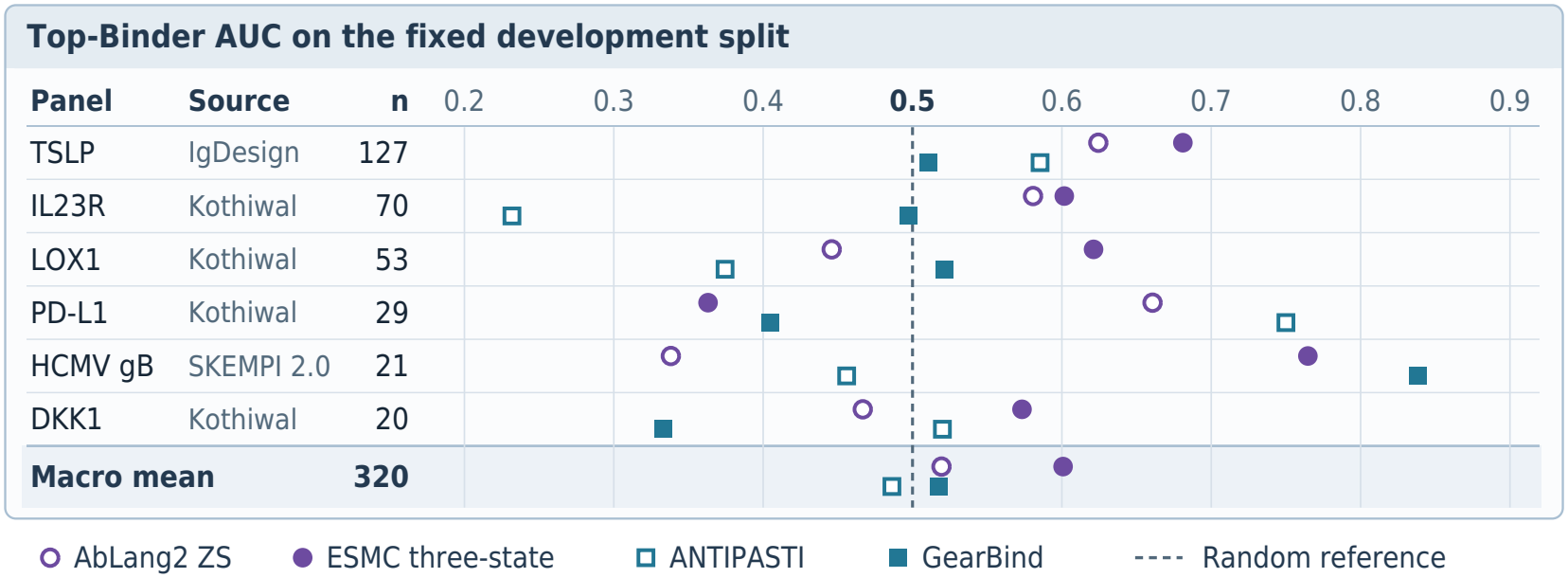
Screening on the fixed development split. Points give Top-Binder AUC by panel and the macro-average. The dashed line marks chance. GearBind ranges from 0.333 on DKK1 to 0.838 on HCMV gB (mean 0.518).

**Table S17:**
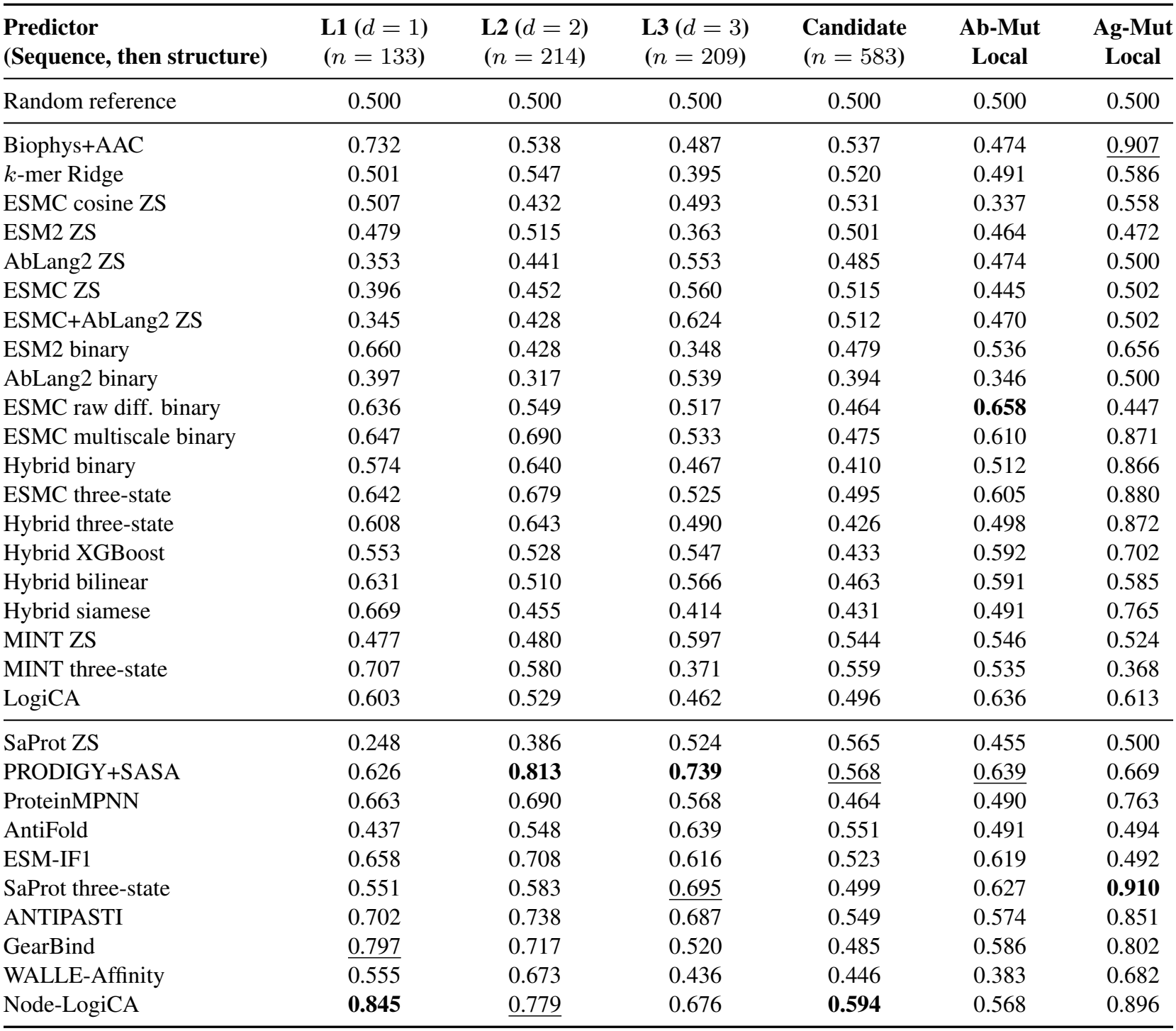
Fixed-split Ordinal AUC by edit distance and mutated partner. Candidate pairs differ by more than three edits. Ab-Mut and Ag-Mut indicate which partner varies. Tables S19 and S33 report LOACO results.

## E Task 1. Affinity maturation and structural information

A useful maturation score must distinguish a consequential edit from a neutral one and predict which variant binds more strongly. We first examine these capabilities on unfamiliar molecular systems. We then hold the systems fixed and vary the structural information available to the predictor.

### E.1 Generalization across unseen molecular systems

Table S18 reports the primary LOACO evaluation. The available parental scaffolds include both resolved and unbound inputs. Of the 22 clusters with enough Local pairs, 20 support directional ranking (Fig. S6a). ProteinMPNN and Node-LogiCA have the two highest observed Ordinal AUCs, 0.616 and 0.583, with overlapping cluster-bootstrap intervals.

The same ordering does not persist for distant pairs. PRODIGY+SASA and ESMC cosine score 0.546 and 0.544, respectively. This comparison measures the ability to identify the stronger binder in a pair. Appendix F evaluates selection from entire candidate panels.

**Table S18:** Local ranking, distant comparisons and matched structural inputs. Of 22 clusters, 20 support Sign and Ordinal AUC and 19 support Impact AUC. Intervals use 2,000 cluster-bootstrap replicates. Candidate Ordinal AUC covers 3,210 distant pairs in 19 clusters. The final columns compare bound and unbound inputs on the same 9,105 Local pairs in 18 clusters and give the bound-minus-unbound difference in Ordinal AUC. Supervised models use Global and Local training pairs.

| **Predictor** | **LOACO-Local (**22 **Clusters)** |  |  | **Cand.** | 18 **WT Clusters (Sign / Ord)** |  |  |
|  | **Sign** | **Imp.** | **Ordinal [CI**<sub>95</sub>**]** | **Ord** | **Bound WT** | **Unbound** | Δ**Ord** |
|---|---|---|---|---|---|---|---|
| Random reference | 0.500 | 0.500 | 0.500 [0.50, 0.50] | 0.500 | 0.500 / 0.500 | 0.500 / 0.500 | +0.000 |
| Biophys+AAC | 0.459 | 0.544 | 0.483 [0.42, 0.55] | 0.464 | 0.461 / 0.487 | 0.461 / 0.487 | +0.000 |
| *k*-mer Ridge | 0.419 | 0.499 | 0.445 [0.40, 0.49] | 0.479 | 0.410 / 0.439 | 0.410 / 0.439 | +0.000 |
| ESMC cosine ZS | 0.484 | 0.527 | 0.495 [0.43, 0.56] | 0.544 | 0.519 / 0.509 | 0.519 / 0.509 | +0.000 |
| ESM2 ZS | 0.502 | 0.534 | 0.499 [0.45, 0.55] | 0.434 | 0.510 / 0.506 | 0.510 / 0.506 | +0.000 |
| AbLang2 ZS | 0.482 | 0.521 | 0.484 [0.43, 0.53] | 0.415 | 0.469 / 0.478 | 0.469 / 0.478 | +0.000 |
| ESMC ZS | 0.506 | 0.528 | 0.514 [0.46, 0.56] | 0.461 | 0.520 / 0.517 | 0.520 / 0.517 | +0.000 |
| ESMC+AbLang2 ZS | 0.506 | 0.531 | 0.506 [0.46, 0.55] | 0.433 | 0.499 / 0.502 | 0.499 / 0.502 | +0.000 |
| ESM2 binary | 0.416 | 0.516 | 0.445 [0.38, 0.51] | 0.494 | 0.431 / 0.447 | 0.431 / 0.447 | +0.000 |
| AbLang2 binary | 0.436 | 0.490 | 0.464 [0.40, 0.53] | 0.497 | 0.449 / 0.469 | 0.449 / 0.469 | +0.000 |
| ESMC raw diff. binary | 0.448 | 0.490 | 0.471 [0.42, 0.53] | 0.405 | 0.468 / 0.482 | 0.468 / 0.482 | +0.000 |
| ESMC multiscale binary | 0.494 | 0.501 | 0.497 [0.45, 0.55] | 0.432 | 0.505 / 0.507 | 0.505 / 0.507 | +0.000 |
| Hybrid binary | 0.494 | 0.489 | 0.503 [0.44, 0.56] | 0.446 | 0.508 / 0.508 | 0.508 / 0.508 | +0.000 |
| ESMC three-state | 0.496 | 0.479 | 0.498 [0.45, 0.55] | 0.453 | 0.507 / 0.510 | 0.507 / 0.510 | +0.000 |
| Hybrid three-state | 0.495 | 0.469 | 0.503 [0.45, 0.56] | 0.447 | 0.509 / 0.508 | 0.509 / 0.508 | +0.000 |
| Hybrid XGBoost | 0.353 | 0.523 | 0.404 [0.34, 0.47] | 0.435 | 0.364 / 0.410 | 0.364 / 0.410 | +0.000 |
| Hybrid bilinear | 0.427 | 0.475 | 0.460 [0.39, 0.53] | 0.446 | 0.449 / 0.470 | 0.449 / 0.470 | +0.000 |
| Hybrid siamese | 0.461 | 0.492 | 0.473 [0.41, 0.54] | 0.487 | 0.482 / 0.482 | 0.482 / 0.482 | +0.000 |
| MINT ZS | 0.505 | 0.546 | 0.513 [0.46, 0.56] | 0.446 | 0.491 / 0.499 | 0.491 / 0.499 | +0.000 |
| MINT three-state | 0.507 | 0.484 | 0.501 [0.44, 0.56] | 0.510 | 0.494 / 0.489 | 0.494 / 0.489 | +0.000 |
| LogiCA | 0.481 | 0.548 | 0.490 [0.45, 0.53] | 0.481 | 0.488 / 0.494 | 0.488 / 0.494 | +0.000 |
| SaProt ZS | 0.536 | 0.536 | 0.533 [0.47, 0.59] | 0.493 | 0.529 / 0.530 | 0.502 / 0.517 | +0.013 |
| PRODIGY+SASA | 0.597 | 0.615 | 0.562 [0.48, 0.63] | **0.546** | 0.619 / 0.578 | 0.600 / **0.562** | +0.016 |
| ProteinMPNN | **0.678** | 0.606 | **0.616** [0.55, 0.67] | 0.490 | 0.701 / **0.632** | 0.542 / 0.529 | +0.103 |
| AntiFold | 0.508 | 0.571 | 0.503 [0.45, 0.56] | 0.489 | 0.500 / 0.500 | 0.495 / 0.492 | +0.008 |
| ESM-IF1 | 0.622 | 0.619 | 0.574 [0.49, 0.65] | 0.533 | 0.641 / 0.588 | 0.495 / 0.498 | +0.089 |
| SaProt three-state | 0.474 | 0.483 | 0.490 [0.43, 0.55] | 0.516 | 0.460 / 0.483 | 0.475 / 0.485 | −0.003 |
| ANTIPASTI | 0.552 | **0.635** | 0.528 [0.46, 0.60] | 0.509 | 0.575 / 0.544 | 0.449 / 0.468 | +0.076 |
| GearBind | 0.566 | 0.580 | 0.552 [0.47, 0.63] | 0.535 | 0.589 / 0.564 | 0.507 / 0.507 | +0.057 |
| WALLE-Affinity | 0.492 | 0.507 | 0.491 [0.45, 0.54] | 0.474 | 0.497 / 0.491 | 0.521 / 0.516 | −0.025 |
| Node-LogiCA | 0.642 | 0.625 | 0.583 [0.51, 0.65] | 0.511 | 0.673 / 0.603 | 0.506 / 0.504 | +0.100 |
| Scalar Ridge | 0.462 | 0.544 | 0.473 [0.41, 0.54] | 0.502 | 0.492 / 0.493 | 0.492 / 0.493 | +0.000 |
| Scalar MLP | 0.491 | 0.517 | 0.488 [0.41, 0.57] | 0.512 | 0.517 / 0.503 | 0.517 / 0.503 | +0.000 |

**Figure S6:**
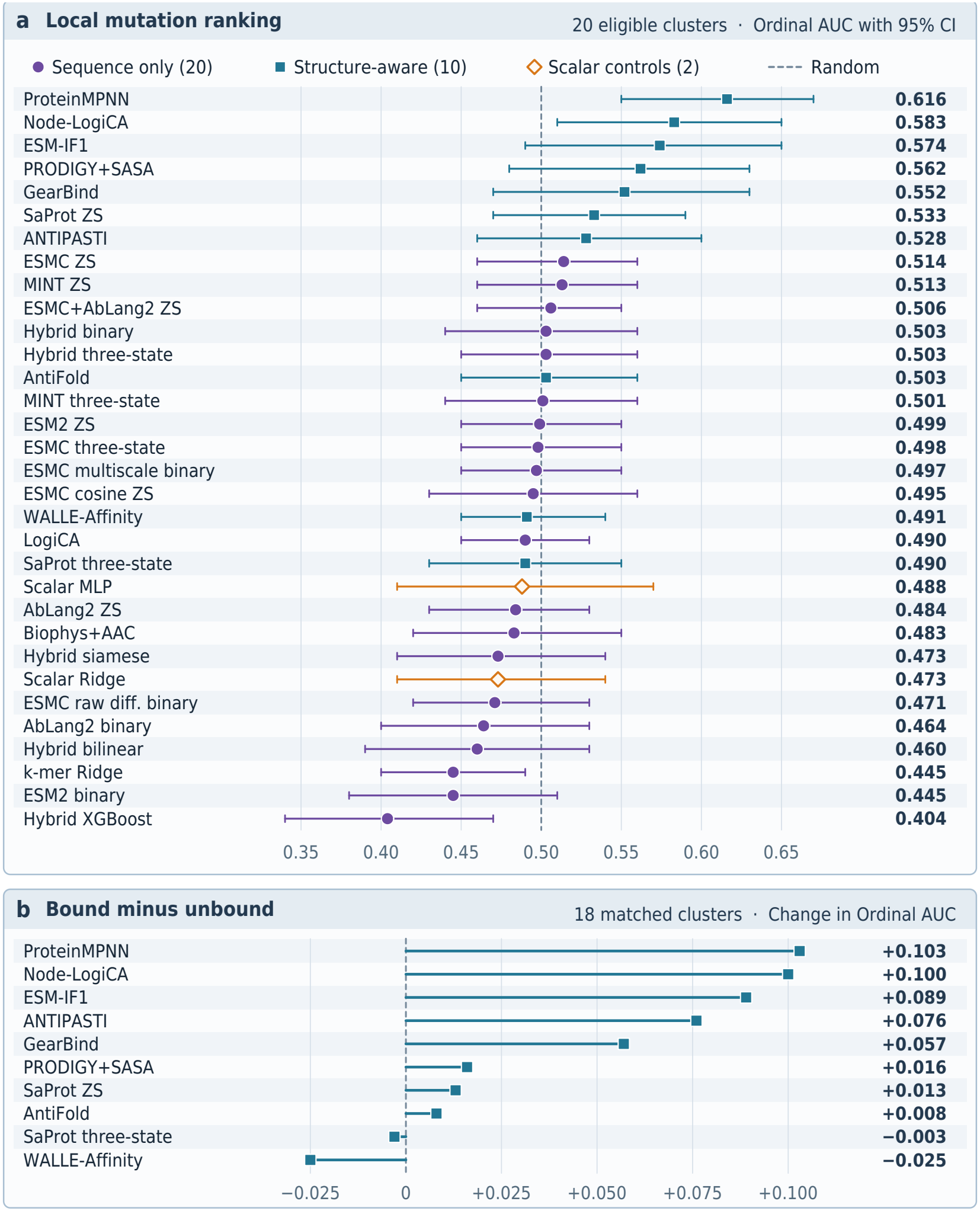
Mutation ranking and the contribution of a bound structure. **(a)** Macro Ordinal AUC on the 20 eligible clusters, with 95% intervals from 2,000 cluster-bootstrap replicates. **(b)** Change in Ordinal AUC when experimental complexes replace unbound partners where available in the 18 matched clusters. Positive values favor the bound input. Supervised predictors use Global and Local training pairs (Table S18).

### E.2 Mutation distance, location and effect direction

The highest observed Ordinal AUC varies with edit distance (Table S19). ProteinMPNN ranks first for variants differing by one or two edits, and ESM-IF1 ranks first for variants differing by three. The systems and variants represented at each distance can differ. Appendix H.3 reports results separately for antibody and antigen edits.

**Table S19:**
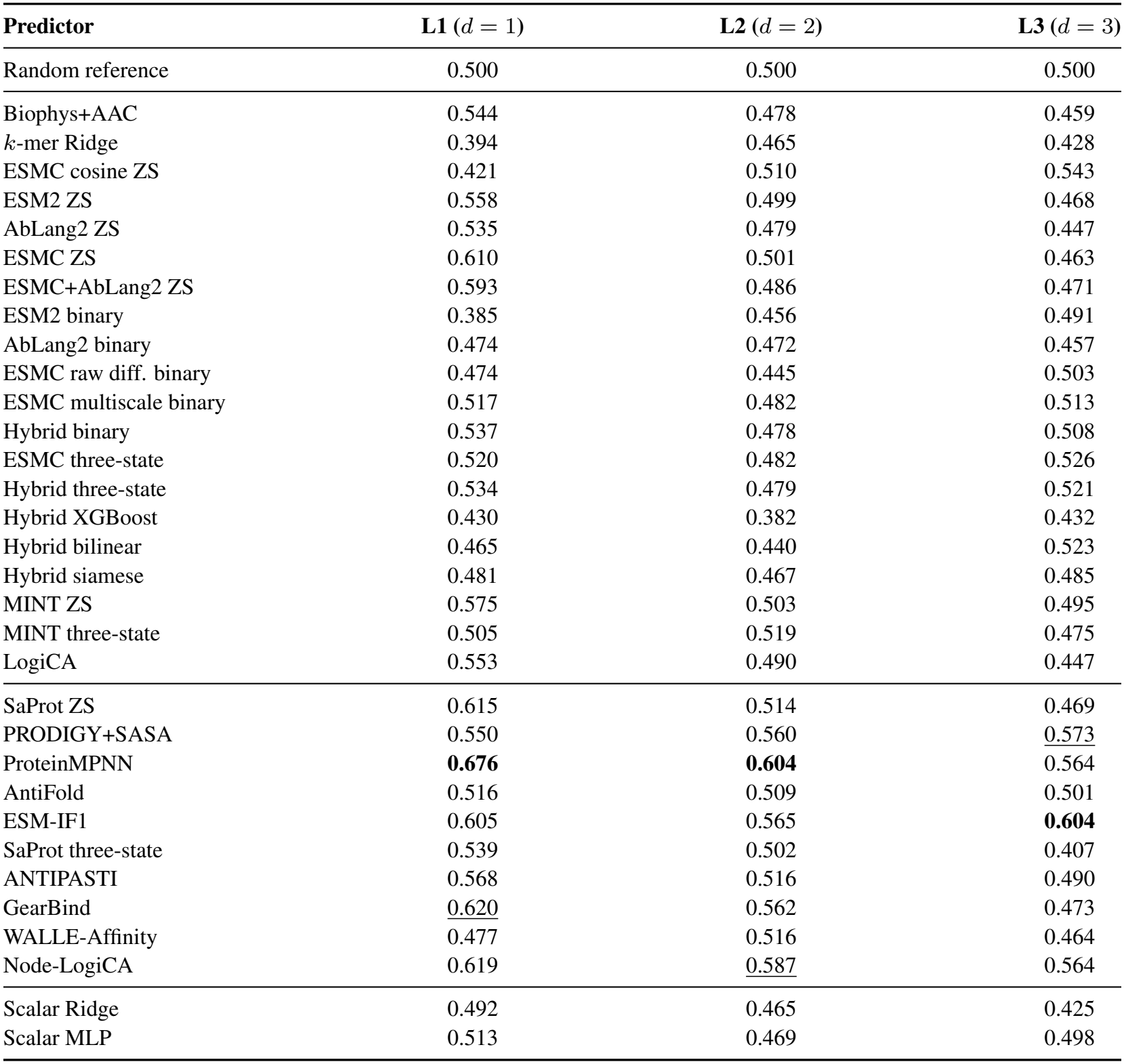
Local ranking by edit distance. Each column reports cluster-macro Ordinal AUC for the specified number of edits in one partner. Table S33 gives the partner comparison with explicit support requirements.

| **Predictor** | **L1 (***d* = 1**)** | **L2 (***d* = 2**)** | **L3 (***d* = 3**)** |
|---|---|---|---|
| Random reference | 0.500 | 0.500 | 0.500 |
| Biophys+AAC | 0.544 | 0.478 | 0.459 |
| *k*-mer Ridge | 0.394 | 0.465 | 0.428 |
| ESMC cosine ZS | 0.421 | 0.510 | 0.543 |
| ESM2 ZS | 0.558 | 0.499 | 0.468 |
| AbLang2 ZS | 0.535 | 0.479 | 0.447 |
| ESMC ZS | 0.610 | 0.501 | 0.463 |
| ESMC+AbLang2 ZS | 0.593 | 0.486 | 0.471 |
| ESM2 binary | 0.385 | 0.456 | 0.491 |
| AbLang2 binary | 0.474 | 0.472 | 0.457 |
| ESMC raw diff. binary | 0.474 | 0.445 | 0.503 |
| ESMC multiscale binary | 0.517 | 0.482 | 0.513 |
| Hybrid binary | 0.537 | 0.478 | 0.508 |
| ESMC three-state | 0.520 | 0.482 | 0.526 |
| Hybrid three-state | 0.534 | 0.479 | 0.521 |
| Hybrid XGBoost | 0.430 | 0.382 | 0.432 |
| Hybrid bilinear | 0.465 | 0.440 | 0.523 |
| Hybrid siamese | 0.481 | 0.467 | 0.485 |
| MINT ZS | 0.575 | 0.503 | 0.495 |
| MINT three-state | 0.505 | 0.519 | 0.475 |
| LogiCA | 0.553 | 0.490 | 0.447 |
| SaProt ZS | 0.615 | 0.514 | 0.469 |
| PRODIGY+SASA | 0.550 | 0.560 | 0.573 |
| ProteinMPNN | **0.676** | **0.604** | 0.564 |
| AntiFold | 0.516 | 0.509 | 0.501 |
| ESM-IF1 | 0.605 | 0.565 | **0.604** |
| SaProt three-state | 0.539 | 0.502 | 0.407 |
| ANTIPASTI | 0.568 | 0.516 | 0.490 |
| GearBind | 0.620 | 0.562 | 0.473 |
| WALLE-Affinity | 0.477 | 0.516 | 0.464 |
| Node-LogiCA | 0.619 | 0.587 | 0.564 |
| Scalar Ridge | 0.492 | 0.465 | 0.425 |
| Scalar MLP | 0.513 | 0.469 | 0.498 |

More than half of the 7,078 comparisons confined to complementarity-determining regions (CDRs) are neutral. A binary CDR indicator scores 0.511 Impact AUC across the 19 eligible clusters and, by construction, 0.500 within the CDR-only subset. Distance to the WT interface is more informative (0.607 overall and 0.608 within CDRs). Neither descriptor specifies the direction of a change.

The frequency of impactful comparisons also differs by region. It is 44.0% for CDR-only pairs, 52.0% for the 3,175 mixed CDR and framework pairs, 24.2% for the 1,280 framework-only pairs and 47.7% for the 734 antigen-side pairs. These are frequencies in the sampled comparison set. Among the reference predictors, ANTIPASTI has the highest observed Impact AUC (0.635) and ProteinMPNN the highest Sign AUC (0.678).

**Table S20:**
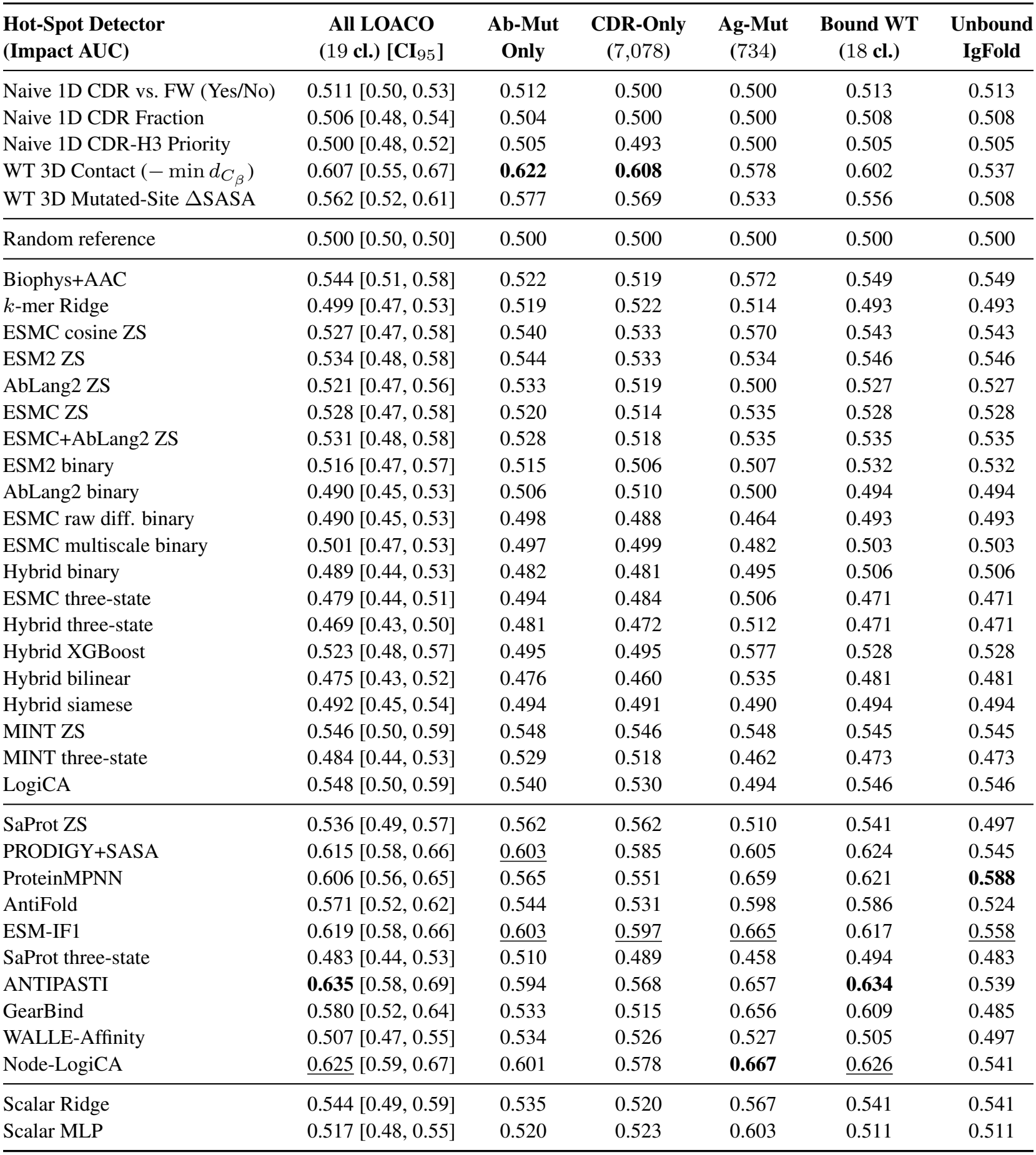
Impact detection by mutation region. The 38 rows comprise five region or interface heuristics, 30 predictors, the random reference and two scalar controls. Each score compares impactful and neutral pairs.

| **Hot-Spot Detector<br>(Impact AUC)** | **All LOACO**<br>(19 **cl.) [CI**<sub>95</sub>**]** | **Ab-Mut<br>Only** | **CDR-Only**<br>(7,078) | **Ag-Mut**<br>(734) | **Bound WT**<br>(18 **cl.)** | **Unbound<br>IgFold** |
|---|---|---|---|---|---|---|
| Naive 1D CDR vs. FW (Yes/No) | 0.511 [0.50, 0.53] | 0.512 | 0.500 | 0.500 | 0.513 | 0.513 |
| Naive 1D CDR Fraction | 0.506 [0.48, 0.54] | 0.504 | 0.500 | 0.500 | 0.508 | 0.508 |
| Naive 1D CDR-H3 Priority | 0.500 [0.48, 0.52] | 0.505 | 0.493 | 0.500 | 0.505 | 0.505 |
| WT 3D Contact (− min *d*<sub>*C*<sub>β</sub></sub>) | 0.607 [0.55, 0.67] | **0.622** | **0.608** | 0.578 | 0.602 | 0.537 |
| WT 3D Mutated-Site ΔSASA | 0.562 [0.52, 0.61] | 0.577 | 0.569 | 0.533 | 0.556 | 0.508 |
| Random reference | 0.500 [0.50, 0.50] | 0.500 | 0.500 | 0.500 | 0.500 | 0.500 |
| Biophys+AAC | 0.544 [0.51, 0.58] | 0.522 | 0.519 | 0.572 | 0.549 | 0.549 |
| *k*-mer Ridge | 0.499 [0.47, 0.53] | 0.519 | 0.522 | 0.514 | 0.493 | 0.493 |
| ESMC cosine ZS | 0.527 [0.47, 0.58] | 0.540 | 0.533 | 0.570 | 0.543 | 0.543 |
| ESM2 ZS | 0.534 [0.48, 0.58] | 0.544 | 0.533 | 0.534 | 0.546 | 0.546 |
| AbLang2 ZS | 0.521 [0.47, 0.56] | 0.533 | 0.519 | 0.500 | 0.527 | 0.527 |
| ESMC ZS | 0.528 [0.47, 0.58] | 0.520 | 0.514 | 0.535 | 0.528 | 0.528 |
| ESMC+AbLang2 ZS | 0.531 [0.48, 0.58] | 0.528 | 0.518 | 0.535 | 0.535 | 0.535 |
| ESM2 binary | 0.516 [0.47, 0.57] | 0.515 | 0.506 | 0.507 | 0.532 | 0.532 |
| AbLang2 binary | 0.490 [0.45, 0.53] | 0.506 | 0.510 | 0.500 | 0.494 | 0.494 |
| ESMC raw diff. binary | 0.490 [0.45, 0.53] | 0.498 | 0.488 | 0.464 | 0.493 | 0.493 |
| ESMC multiscale binary | 0.501 [0.47, 0.53] | 0.497 | 0.499 | 0.482 | 0.503 | 0.503 |
| Hybrid binary | 0.489 [0.44, 0.53] | 0.482 | 0.481 | 0.495 | 0.506 | 0.506 |
| ESMC three-state | 0.479 [0.44, 0.51] | 0.494 | 0.484 | 0.506 | 0.471 | 0.471 |
| Hybrid three-state | 0.469 [0.43, 0.50] | 0.481 | 0.472 | 0.512 | 0.471 | 0.471 |
| Hybrid XGBoost | 0.523 [0.48, 0.57] | 0.495 | 0.495 | 0.577 | 0.528 | 0.528 |
| Hybrid bilinear | 0.475 [0.43, 0.52] | 0.476 | 0.460 | 0.535 | 0.481 | 0.481 |
| Hybrid siamese | 0.492 [0.45, 0.54] | 0.494 | 0.491 | 0.490 | 0.494 | 0.494 |
| MINT ZS | 0.546 [0.50, 0.59] | 0.548 | 0.546 | 0.548 | 0.545 | 0.545 |
| MINT three-state | 0.484 [0.44, 0.53] | 0.529 | 0.518 | 0.462 | 0.473 | 0.473 |
| LogiCA | 0.548 [0.50, 0.59] | 0.540 | 0.530 | 0.494 | 0.546 | 0.546 |
| SaProt ZS | 0.536 [0.49, 0.57] | 0.562 | 0.562 | 0.510 | 0.541 | 0.497 |
| PRODIGY+SASA | 0.615 [0.58, 0.66] | 0.603 | 0.585 | 0.605 | 0.624 | 0.545 |
| ProteinMPNN | 0.606 [0.56, 0.65] | 0.565 | 0.551 | 0.659 | 0.621 | **0.588** |
| AntiFold | 0.571 [0.52, 0.62] | 0.544 | 0.531 | 0.598 | 0.586 | 0.524 |
| ESM-IF1 | 0.619 [0.58, 0.66] | 0.603 | 0.597 | 0.665 | 0.617 | 0.558 |
| SaProt three-state | 0.483 [0.44, 0.53] | 0.510 | 0.489 | 0.458 | 0.494 | 0.483 |
| ANTIPASTI | **0.635** [0.58, 0.69] | 0.594 | 0.568 | 0.657 | **0.634** | 0.539 |
| GearBind | 0.580 [0.52, 0.64] | 0.533 | 0.515 | 0.656 | 0.609 | 0.485 |
| WALLE-Affinity | 0.507 [0.47, 0.55] | 0.534 | 0.526 | 0.527 | 0.505 | 0.497 |
| Node-LogiCA | 0.625 [0.59, 0.67] | 0.601 | 0.578 | **0.667** | 0.626 | 0.541 |
| Scalar Ridge | 0.544 [0.49, 0.59] | 0.535 | 0.520 | 0.567 | 0.541 | 0.541 |
| Scalar MLP | 0.517 [0.48, 0.55] | 0.520 | 0.523 | 0.603 | 0.511 | 0.511 |

### E.3 Structural evaluation protocols and matched cohorts

An apparent difference between two structural inputs can also reflect a change in training data. Table S21 identifies the reference for each comparison. The Local inventory includes 47 experimentally resolved WT scaffolds. For Track 1B, we retain each of the 22 eligible clusters in which at least half of the Local pairs have a resolved parental complex. This gives 9,220 pairs in 19 clusters. The 18 clusters that support directional ranking contain 9,105 pairs. We keep all pairs in these clusters under both input conditions, including 30 for which only unbound partners are available.

**Table S21:** Structural comparisons and their training conditions. The training column applies to fitted models. The same five zero-shot structural scoring functions are used throughout.

| Evaluation | Training pairs | Comparison |
|---|---|---|
| Primary LOACO | Global and Local | Available WT inputs across the full cohort |
| Bound and unbound | Global and Local | Relative placement on the matched cohort |
| Controlled perturbations | Local only | Each perturbation against the native WT input |
| Co-folding | Local only | Predicted poses against the matched native or full mixed reference |

For example, Node-LogiCA scores 0.603 on the matched native structures after mixed training and 0.686 after Local-only training. We compare each intervention with its own native reference. The perturbation and co-folding experiments share the same Local-only checkpoints for all five fitted structural predictors.

### E.4 Contribution of experimental complex structures

The bound and unbound columns of Table S18 compare the same test pairs (Fig. S6b). Replacing the bound parental complex with unbound partners reduces ProteinMPNN’s Ordinal AUC from 0.632 to 0.529. The corresponding change for zero-shot SaProt is smaller (0.530 to 0.517). SaProt encodes each chain separately, whereas the inverse-folding score for ProteinMPNN compares joint and isolated structures. This difference motivates testing which kinds of structural error affect each score.

### E.5 Sensitivity to structural inaccuracies

Predicted complexes can differ from experimental structures in both local geometry and relative placement of the binding partners. To distinguish these sources of structural error, the perturbation evaluation compares local coordinate jitter, rigid-body docking changes and alternative structural-input regimes. Local frame perturbations preserve the internal geometry of each residue. Table S22 gives the Sign and Ordinal AUCs. Figure S7 shows how each prediction method responds to the same perturbations relative to its own native score.

Atomistic inverse-folding scores degrade more sharply under local coordinate noise than several coarser structural representations. Impact detection can also be less sensitive than directional ranking. These differences show why reporting a structural predictor’s score only on resolved inputs gives an incomplete picture of its behavior on predicted structures.

**Table S22:** Sensitivity to local and inter-chain structural errors. The perturbation inventory includes two additional pairs in a twentieth cluster. Only one is impactful, so the same 18 clusters as in Track 1B contribute to directional ranking. Entries give Sign and Ordinal AUC, except for WT contact, which gives Impact AUC. Perturbations of local residue frames preserve intra-residue geometry. The two blocks use the same ten regimes.

| *Part A: Zero-Shot 3D Predictors & WT Contact Across 10 Structural Regimes* |  |  |  |  |  |  |
| **Structural Regime (DockQ)** | **WT Cont.** | **PRODIGY** | **ProtMPNN** | **AntiFold** | **ESM-IF1** | **SaProt ZS** |
|---|---|---|---|---|---|---|
| Native WT (0.0 Å, 1.00) | 0.602 | 0.62/0.58 | 0.70/**0.63** | 0.50/0.50 | 0.64/0.59 | 0.53/0.53 |
| Jitter (*σ* = 0.5 Å, 0.93) | 0.604 | 0.62/0.58 | 0.65/**0.60** | 0.50/0.50 | 0.64/0.60 | 0.50/0.50 |
| Jitter (*σ* = 1.0 Å, 0.84) | 0.597 | 0.61/**0.57** | 0.48/0.48 | 0.48/0.49 | 0.60/0.57 | 0.53/0.52 |
| Jitter (*σ* = 2.0 Å, 0.66) | 0.574 | 0.59/**0.56** | 0.42/0.45 | 0.46/0.48 | 0.47/0.46 | 0.47/0.48 |
| Jitter (*σ* = 3.5 Å, 0.52) | 0.557 | 0.61/**0.56** | 0.40/0.43 | 0.44/0.47 | 0.43/0.45 | 0.45/0.47 |
| Dock (2 Å, 10°, 0.64) | 0.579 | 0.63/**0.58** | 0.52/0.51 | 0.44/0.46 | 0.48/0.49 | 0.53/0.53 |
| Dock (5 Å, 25°, 0.29) | 0.533 | 0.62/**0.57** | 0.50/0.50 | 0.50/0.50 | 0.48/0.49 | 0.53/0.53 |
| IgFold @ True Ep. (0.23) | 0.524 | 0.59/**0.56** | 0.54/0.53 | 0.50/0.49 | 0.49/0.50 | 0.49/0.51 |
| IgFold @ Unguided (0.01) | 0.537 | 0.60/**0.56** | 0.54/0.53 | 0.50/0.49 | 0.49/0.50 | 0.50/0.52 |
| Wrong Epitope (0.00) | 0.555 | 0.63/**0.57** | 0.51/0.51 | 0.51/0.50 | 0.54/0.53 | 0.53/0.53 |
| *Part B: Supervised 3D Predictors (Unified Local L1–L3 Checkpoints) Across 10 Structural Regimes* |  |  |  |  |  |  |
| **Structural Regime (DockQ)** | **DockQ** | **SaProt 3S** | **ANTIPASTI** | **GearBind** | **WALLE** | **Node-LogiCA** |
| Native WT (0.0 Å, 1.00) | 1.00 | 0.63/0.60 | 0.72/0.65 | 0.64/0.58 | 0.59/0.56 | 0.77/**0.69** |
| Jitter (*σ* = 0.5 Å, 0.93) | 0.93 | 0.61/0.58 | 0.69/0.63 | 0.63/0.58 | 0.59/0.57 | 0.75/**0.67** |
| Jitter (*σ* = 1.0 Å, 0.84) | 0.84 | 0.62/0.59 | 0.59/0.56 | 0.58/0.55 | 0.58/0.56 | 0.68/**0.64** |
| Jitter (*σ* = 2.0 Å, 0.66) | 0.66 | 0.55/0.53 | 0.58/0.56 | 0.56/0.55 | 0.57/0.55 | 0.65/**0.61** |
| Jitter (*σ* = 3.5 Å, 0.52) | 0.52 | 0.55/0.52 | 0.57/0.55 | 0.56/0.55 | 0.57/0.55 | 0.62/**0.58** |
| Dock (2 Å, 10°, 0.64) | 0.64 | 0.63/**0.60** | 0.61/0.58 | 0.54/0.53 | 0.53/0.52 | 0.63/**0.60** |
| Dock (5 Å, 25°, 0.29) | 0.29 | 0.63/**0.59** | 0.57/0.56 | 0.56/0.53 | 0.55/0.54 | 0.59/0.57 |
| IgFold @ True Ep. (0.23) | 0.23 | 0.52/0.52 | 0.64/0.60 | 0.59/0.55 | 0.60/0.57 | 0.65/**0.60** |
| IgFold @ Unguided (0.01) | 0.01 | 0.52/0.52 | 0.64/0.60 | 0.62/0.57 | 0.60/0.57 | 0.66/**0.60** |
| Wrong Epitope (0.00) | 0.00 | 0.62/**0.59** | 0.61/0.59 | 0.55/0.52 | 0.60/0.57 | 0.59/0.56 |

**Figure S7:**
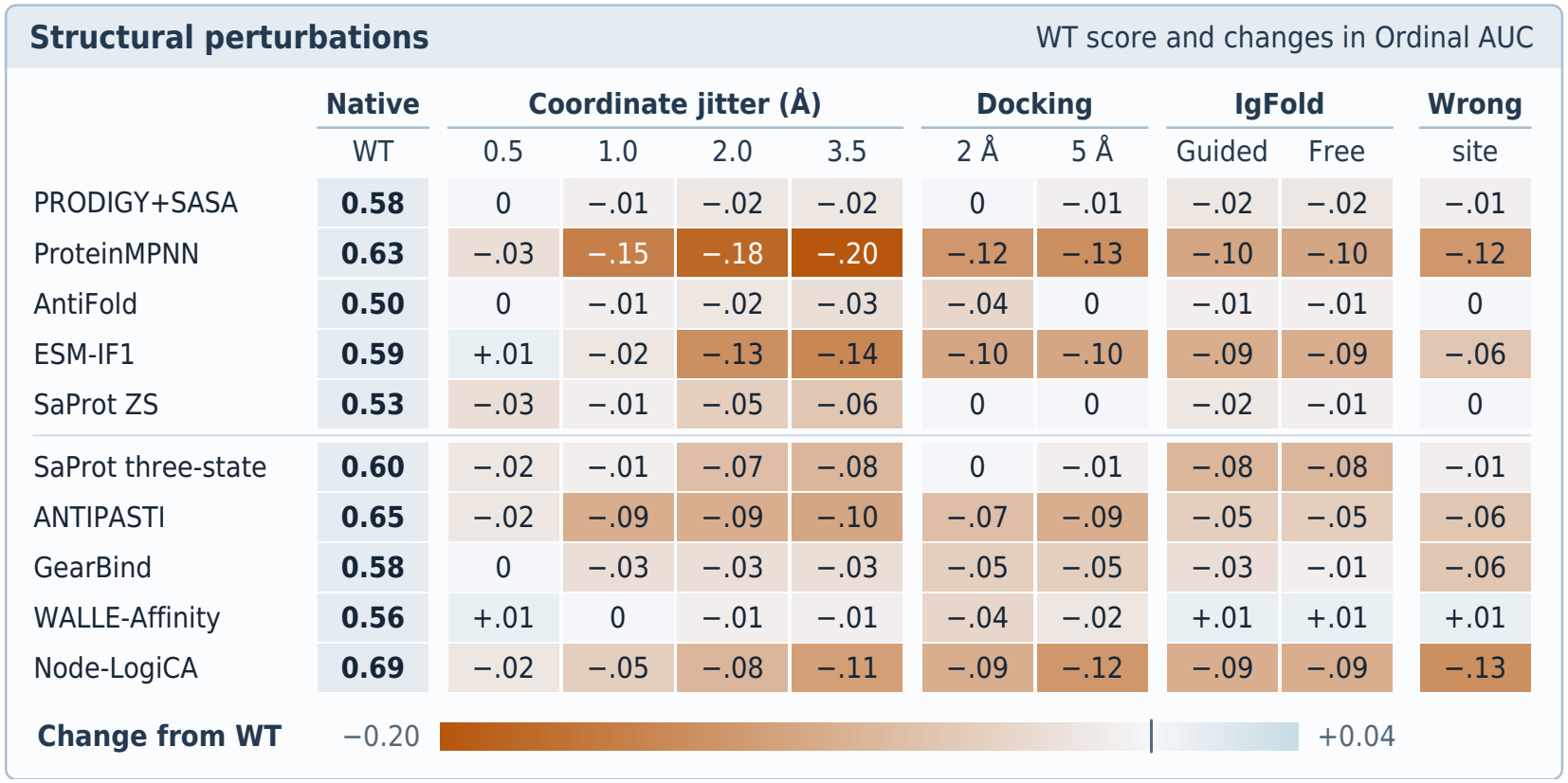
Sensitivity to structural errors. The first column gives native Ordinal AUC. Other cells show the change from that score, calculated from the rounded entries in Table S22. The docking perturbations combine translations of 2 and 5 Å with rotations of 10*^◦^* and 25*^◦^*, respectively. IgFold placement uses the known site or unguided docking. The upper five predictors are zero-shot. The lower five use Local training pairs only.

### E.6 Predictive utility of co-folded complexes

Table S23 reports both the structural accuracy of co-folded complexes and their utility for mutation ranking. We assess pose accuracy on the 47 resolved Local scaffolds and compare mutation rankings across the 18 eligible clusters. In the full cohort, the reference combines 47 resolved and 47 unbound scaffolds.

On the matched cohort, all ten structural predictors score within 0.02 Ordinal AUC of their respective experimental-complex scores with the 40-pose ensemble, at the reported precision. Individual co-folding methods differ in both pose accuracy and ranking performance. We next examine how closely these two measures agree.

**Table S23:** Co-folding accuracy and downstream ranking. Each of four methods provides ten template-free poses per scaffold (34,040 poses). Part I reports DockQ on 340 solved complexes and the 47 resolved Local complexes. Parts II and III show Sign and Ordinal AUC, or Impact AUC for WT contact, using confidence-weighted ensembles on the matched and full cohorts. The 40-pose column pools all four methods.

| **Metric / 3D Model<br>(Evaluation Scope)** | **Native WT<br>Crystal** | **Unbound<br>IgFold** | **AF3<br>(10p)** | **Protenix<br>(10p)** | **Chai-1<br>(10p)** | **Boltz-2<br>(10p)** | **40-Pose<br>Consensus** |
|---|---|---|---|---|---|---|---|
| *Part I: Structural Pose Accuracy vs. Solved RCSB Co-Crystals (*340 *All WT /* 47 *LOACO-Local Scaffolds)* |  |  |  |  |  |  |  |
| All-340 Top-ipTM DockQ | 1.000 | 0.014 | 0.340 | 0.380 | 0.395 | 0.550 | **0.577** |
| All-340 Best-of-*N* DockQ | 1.000 | 0.014 | 0.415 | 0.456 | 0.440 | 0.598 | **0.677** |
| All-340 Acceptable (≥ 0.23) | 100.0% | 0.0% | 43.8% | 47.4% | 50.3% | 65.9% | **68.8%** |
| LOACO-47 Top-ipTM DockQ | 1.000 | 0.014 | 0.365 | 0.407 | 0.421 | 0.628 | **0.631** |
| *ρ*(AbAg-ipTM, DockQ) | – | – | +0.684 | +0.731 | +**0.771** | +0.731 | +0.742 |
| *Part II: Matched structural inputs (18 clusters for Sign and Ordinal AUC)* |  |  |  |  |  |  |  |
| WT 3D Contact (Imp.) | 0.602 | 0.537 | 0.583 | 0.589 | 0.595 | **0.617** | 0.615 |
| PRODIGY+SASA (3D ZS) | 0.62/0.58 | 0.60/0.56 | 0.60/0.56 | 0.62/0.57 | 0.64/**0.59** | 0.62/0.58 | 0.63/0.58 |
| ProteinMPNN (3D ZS) | 0.70/**0.63** | 0.54/0.53 | 0.56/0.54 | 0.61/0.57 | 0.68/0.62 | 0.65/0.59 | 0.68/0.61 |
| AntiFold (3D Ab-Ag ZS) | 0.50/0.50 | 0.50/0.49 | 0.58/0.54 | 0.57/0.54 | 0.63/**0.59** | 0.53/0.51 | 0.55/0.52 |
| ESM-IF1 (3D ZS) | 0.64/0.59 | 0.49/0.50 | 0.57/0.56 | 0.57/0.55 | 0.63/0.57 | 0.61/0.58 | 0.63/**0.59** |
| SaProt-650M (3D-Token ZS) | 0.53/**0.53** | 0.50/0.52 | 0.52/0.52 | 0.51/0.51 | 0.51/0.51 | 0.52/0.52 | 0.52/0.52 |
| SaProt-650M (3-State 3D) | 0.63/0.60 | 0.52/0.52 | 0.61/0.59 | 0.64/**0.61** | 0.61/0.59 | 0.63/0.61 | 0.64/0.61 |
| ANTIPASTI (3D CNN) | 0.72/**0.65** | 0.64/0.60 | 0.59/0.57 | 0.61/0.59 | 0.70/0.64 | 0.68/0.63 | 0.69/0.63 |
| GearBind (3D GNN) | 0.64/0.58 | 0.62/0.57 | 0.64/0.59 | 0.67/0.61 | 0.70/**0.63** | 0.64/0.58 | 0.66/0.60 |
| WALLE-Affinity (3D Graph) | 0.59/0.56 | 0.60/0.57 | 0.61/0.57 | 0.60/0.56 | 0.62/**0.58** | 0.60/0.56 | 0.60/0.57 |
| Node-LogiCA (3D Logit Graph) | 0.77/**0.69** | 0.66/0.60 | 0.65/0.61 | 0.69/0.63 | 0.75/0.67 | 0.74/0.67 | 0.74/0.67 |
| *Part III: Full 22-Cluster Crystal-Free LOACO-Local (*94 *Co-Folded WT Scaffolds; All 10 Structural Models, Sign / Ord)* |  |  |  |  |  |  |  |
| WT 3D Contact (Imp.) | 0.607 | 0.549 | 0.582 | 0.573 | 0.591 | **0.612** | 0.608 |
| PRODIGY+SASA (3D ZS) | 0.60/0.56 | 0.58/0.55 | 0.58/0.55 | 0.59/0.55 | 0.60/**0.57** | 0.58/0.55 | 0.58/0.55 |
| ProteinMPNN (3D ZS) | 0.68/**0.62** | 0.53/0.52 | 0.54/0.53 | 0.60/0.56 | 0.65/0.60 | 0.63/0.57 | 0.64/0.59 |
| AntiFold (3D Ab-Ag ZS) | 0.51/0.50 | 0.50/0.50 | 0.57/0.54 | 0.55/0.53 | 0.63/**0.59** | 0.52/0.51 | 0.55/0.52 |
| ESM-IF1 (3D ZS) | 0.62/**0.57** | 0.49/0.49 | 0.55/0.54 | 0.56/0.54 | 0.62/0.57 | 0.59/0.56 | 0.61/**0.57** |
| SaProt-650M (3D-Token ZS) | 0.54/**0.53** | 0.51/0.52 | 0.52/0.52 | 0.53/0.52 | 0.51/0.52 | 0.52/0.52 | 0.53/0.52 |
| SaProt-650M (3-State 3D) | 0.59/0.57 | 0.50/0.50 | 0.58/0.57 | 0.61/**0.58** | 0.61/**0.59** | 0.60/0.58 | 0.61/0.58 |
| ANTIPASTI (3D CNN) | 0.66/0.62 | 0.60/0.57 | 0.60/0.58 | 0.60/0.58 | 0.70/**0.64** | 0.67/0.62 | 0.68/0.63 |
| GearBind (3D GNN) | 0.60/0.56 | 0.58/0.55 | 0.66/0.60 | 0.64/0.59 | 0.70/**0.63** | 0.61/0.56 | 0.63/0.58 |
| WALLE-Affinity (3D Graph) | 0.61/0.57 | 0.62/0.58 | 0.61/0.57 | 0.60/0.55 | 0.63/**0.59** | 0.61/0.57 | 0.61/0.58 |
| Node-LogiCA (3D Logit Graph) | 0.73/**0.66** | 0.63/0.59 | 0.64/0.60 | 0.68/0.61 | 0.73/0.66 | 0.70/0.64 | 0.71/0.65 |

In Part III, column 2 reports the hybrid native baseline (47 solved RCSB WT crystals + 47 unbound IgFold scaffolds); columns 4–8 use 100% template-free co-folded structures across all 94 scaffolds.

For Node-LogiCA, DockQ correlates strongly with Ordinal AUC across controlled perturbations (*ρ* = 0.806) but weakly across co-folding results (*ρ* = −0.065). Across all ten structural predictors, co-folding correlations range from −0.172 to 0.072 for Ordinal AUC and from 0.216 to 0.490 for Impact AUC (Table S24). Thus a predictor can be sensitive to the geometry of a contact even when structural accuracy is a poor guide to the ordering of mutations.

The controlled correlations use one aggregate observation per perturbation regime. Co-folding contributes four results per cluster for 18 clusters. Variation among clusters, differences in the range of DockQ, and repeated measurements of each system complicate a comparison of these two correlations. The observed associations do not establish how a change in DockQ for an individual pose would affect a prediction.

**Table S24:** DockQ and predictive performance. Columns report Spearman correlations of DockQ with Ordinal or Impact AUC. ΔOrd. is the native minus displaced Ordinal AUC. The contact heuristic scores impact only. Dashes denote inapplicable quantities. Nominal *p*-values are exploratory because co-folding methods share clusters.

| **Predictor** | **Controlled errors (10 regimes)** |  |  | **Co-folding (72 observations)** |  |
|  | Ordinal *ρ* (*p*) | Impact *ρ* | ΔOrd. | Ordinal *ρ* (*p*) | Impact *ρ* |
|---|---|---|---|---|---|
| WT contact (− min *d*<sub>*C*<sub>*β*</sub></sub>) | — | +0.867 | — | — | +0.356 |
| PRODIGY+SASA | +0.539 (0.108) | +0.709 | +0.004 | +0.057 (0.635) | +0.216 |
| ProteinMPNN | +0.195 (0.590) | +0.333 | +0.119 | +0.072 (0.545) | +0.409 |
| AntiFold | −0.079 (0.829) | +0.612 | −0.002 | −0.049 (0.686) | +0.282 |
| ESM-IF1 | +0.370 (0.293) | +0.733 | +0.058 | +0.059 (0.620) | +0.416 |
| SaProt zero-shot | −0.100 (0.783) | +0.445 | +0.000 | −0.172 (0.148) | +0.303 |
| SaProt three-state | +0.358 (0.310) | +0.770 | +0.002 | +0.008 (0.950) | +0.217 |
| ANTIPASTI | +0.182 (0.614) | +0.612 | +0.063 | +0.041 (0.732) | +0.315 |
| GearBind | +0.576 (0.082) | +0.830 | +0.058 | −0.118 (0.321) | +0.472 |
| WALLE-Affinity | −0.382 (0.276) | +0.673 | −0.004 | +0.000 (0.997) | +0.490 |
| Node-LogiCA | +0.806 (0.005) | +0.685 | +0.129 | −0.065 (0.590) | +0.343 |

## F Task 2. Candidate selection under an experimental budget

### F.1 From pairwise predictions to candidate rankings

For pairwise predictors, we score each candidate by its mean predicted preference against the other candidates in its panel. In the largest design panel, we order the 550 candidates by identifier and select 160 evenly spaced entries for these comparisons. The other 390 do not enter the pairwise predictors’ panel metrics. Scalar predictors score candidates directly across the complete panel. The Track 2A analysis uses the same out-of-fold predictions as the LOACO panel summary. Quantitative selection includes differences in the neutral and intermediate ranges. Appendix B.6 defines hits, budget rounding and regret.

### F.2 Track 2A. Screening general affinity panels

GearBind leads on Top-Binder AUC, scalar Ridge on Precision@20% and AntiFold on regret (Table S25). The paired precision difference between Ridge and ProteinMPNN is 10.6 percentage points (95% panel bootstrap interval −1.8 to 23.7). AntiFold’s mean regret is 0.205 p*K_d_* units lower than Ridge’s (AntiFold minus Ridge, −0.489 to 0.043). Both intervals span zero. Figure S8 shows uncertainty for each predictor separately.

**Table S25:**
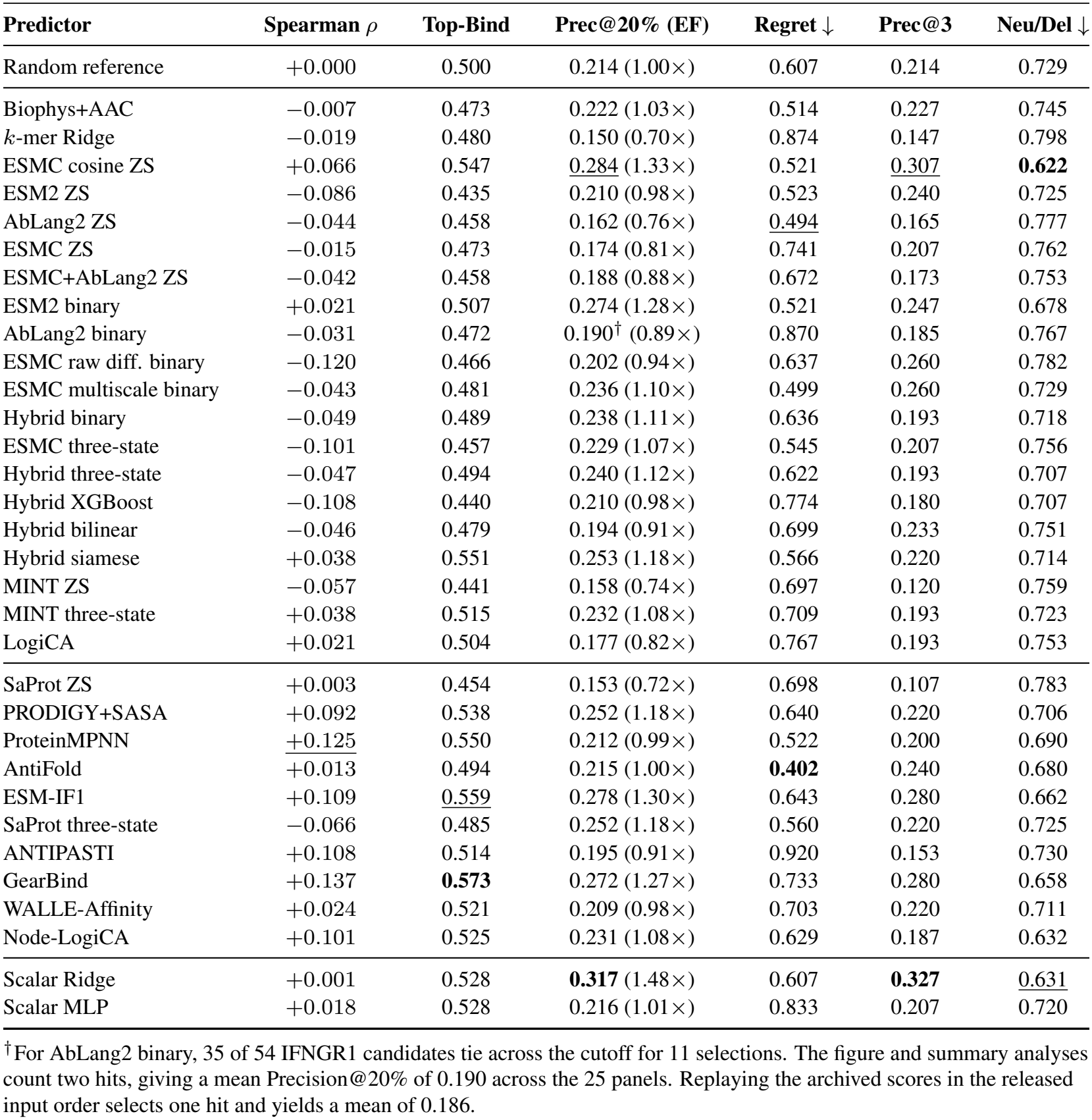
General candidate selection on 25 affinity panels. Each method scores the same 1,237 measured candidates. We report rank correlation, Top-Binder AUC, precision at 20% and at up to three selections, enrichment over random selection (EF), regret in p*K_d_*, and the fraction of selected candidates at most 0.30 log units above the panel median. The random hit rate is 0.214.

| **Predictor** | **Spearman** *ρ* | **Top-Bind** | **Prec@20% (EF)** | **Regret** ↓ | **Prec@3** | **Neu/Del** ↓ |
|---|---|---|---|---|---|---|
| Random reference | +0.000 | 0.500 | 0.214 (1.00×) | 0.607 | 0.214 | 0.729 |
| Biophys+AAC | −0.007 | 0.473 | 0.222 (1.03×) | 0.514 | 0.227 | 0.745 |
| *k*-mer Ridge | −0.019 | 0.480 | 0.150 (0.70×) | 0.874 | 0.147 | 0.798 |
| ESMC cosine ZS | +0.066 | 0.547 | 0.284 (1.33×) | 0.521 | 0.307 | **0.622** |
| ESM2 ZS | −0.086 | 0.435 | 0.210 (0.98×) | 0.523 | 0.240 | 0.725 |
| AbLang2 ZS | −0.044 | 0.458 | 0.162 (0.76×) | 0.494 | 0.165 | 0.777 |
| ESMC ZS | −0.015 | 0.473 | 0.174 (0.81×) | 0.741 | 0.207 | 0.762 |
| ESMC+AbLang2 ZS | −0.042 | 0.458 | 0.188 (0.88×) | 0.672 | 0.173 | 0.753 |
| ESM2 binary | +0.021 | 0.507 | 0.274 (1.28×) | 0.521 | 0.247 | 0.678 |
| AbLang2 binary | −0.031 | 0.472 | 0.190<sup>†</sup> (0.89×) | 0.870 | 0.185 | 0.767 |
| ESMC raw diff. binary | −0.120 | 0.466 | 0.202 (0.94×) | 0.637 | 0.260 | 0.782 |
| ESMC multiscale binary | −0.043 | 0.481 | 0.236 (1.10×) | 0.499 | 0.260 | 0.729 |
| Hybrid binary | −0.049 | 0.489 | 0.238 (1.11×) | 0.636 | 0.193 | 0.718 |
| ESMC three-state | −0.101 | 0.457 | 0.229 (1.07×) | 0.545 | 0.207 | 0.756 |
| Hybrid three-state | −0.047 | 0.494 | 0.240 (1.12×) | 0.622 | 0.193 | 0.707 |
| Hybrid XGBoost | −0.108 | 0.440 | 0.210 (0.98×) | 0.774 | 0.180 | 0.707 |
| Hybrid bilinear | −0.046 | 0.479 | 0.194 (0.91×) | 0.699 | 0.233 | 0.751 |
| Hybrid siamese | +0.038 | 0.551 | 0.253 (1.18×) | 0.566 | 0.220 | 0.714 |
| MINT ZS | −0.057 | 0.441 | 0.158 (0.74×) | 0.697 | 0.120 | 0.759 |
| MINT three-state | +0.038 | 0.515 | 0.232 (1.08×) | 0.709 | 0.193 | 0.723 |
| LogiCA | +0.021 | 0.504 | 0.177 (0.82×) | 0.767 | 0.193 | 0.753 |
| SaProt ZS | +0.003 | 0.454 | 0.153 (0.72×) | 0.698 | 0.107 | 0.783 |
| PRODIGY+SASA | +0.092 | 0.538 | 0.252 (1.18×) | 0.640 | 0.220 | 0.706 |
| ProteinMPNN | +0.125 | 0.550 | 0.212 (0.99×) | 0.522 | 0.200 | 0.690 |
| AntiFold | +0.013 | 0.494 | 0.215 (1.00×) | **0.402** | 0.240 | 0.680 |
| ESM-IF1 | +0.109 | 0.559 | 0.278 (1.30×) | 0.643 | 0.280 | 0.662 |
| SaProt three-state | −0.066 | 0.485 | 0.252 (1.18×) | 0.560 | 0.220 | 0.725 |
| ANTIPASTI | +0.108 | 0.514 | 0.195 (0.91×) | 0.920 | 0.153 | 0.730 |
| GearBind | +0.137 | **0.573** | 0.272 (1.27×) | 0.733 | 0.280 | 0.658 |
| WALLE-Affinity | +0.024 | 0.521 | 0.209 (0.98×) | 0.703 | 0.220 | 0.711 |
| Node-LogiCA | +0.101 | 0.525 | 0.231 (1.08×) | 0.629 | 0.187 | 0.632 |
| Scalar Ridge | +0.001 | 0.528 | **0.317** (1.48×) | 0.607 | **0.327** | 0.631 |
| Scalar MLP | +0.018 | 0.528 | 0.216 (1.01×) | 0.833 | 0.207 | 0.720 |

<sup>†</sup>For AbLang2 binary, 35 of 54 IFNGR1 candidates tie across the cutoff for 11 selections. The figure and summary analyses count two hits, giving a mean Precision@20% of 0.190 across the 25 panels. Replaying the archived scores in the released input order selects one hit and yields a mean of 0.186.

**Figure S8:**
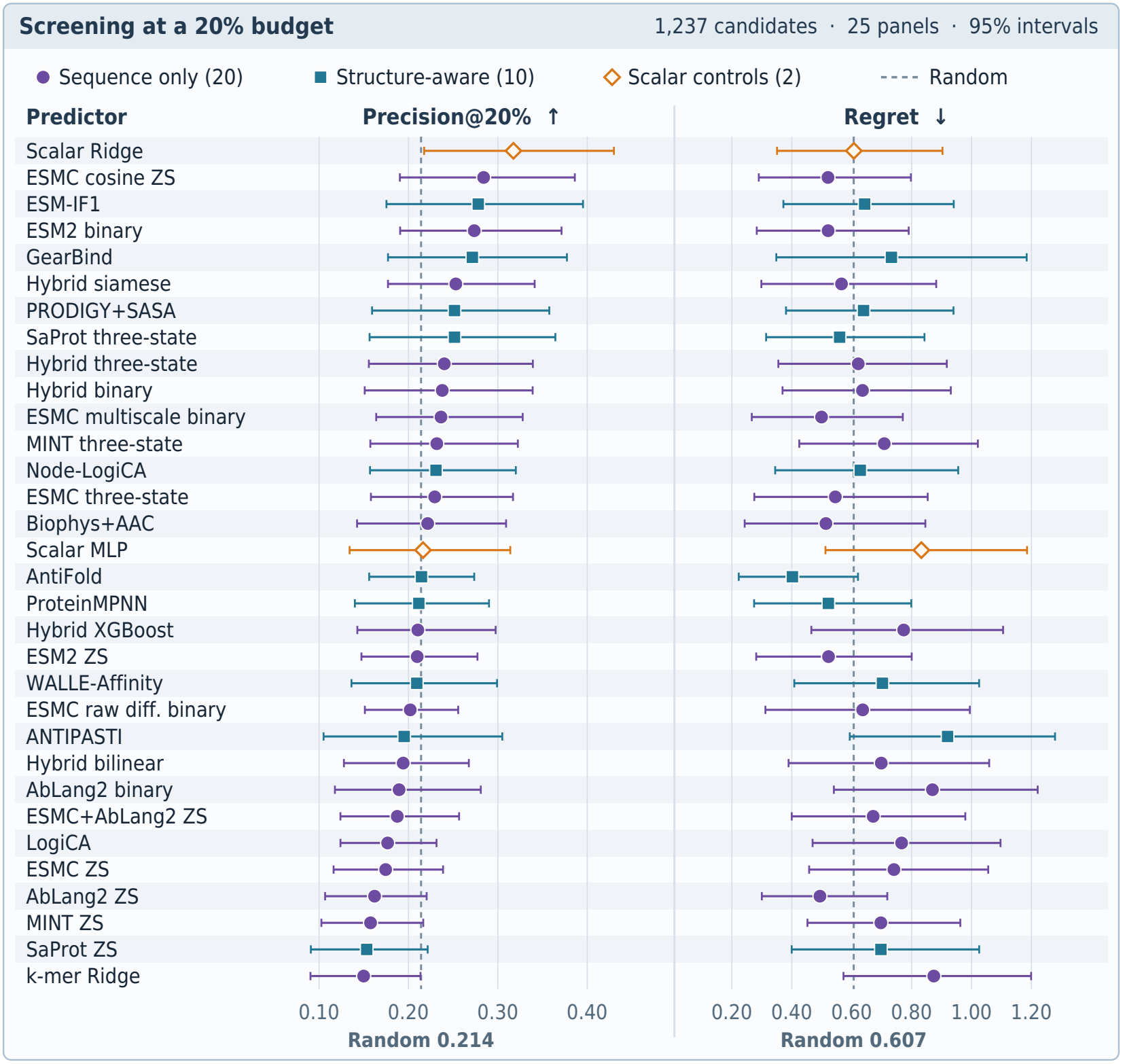
Hit rate and regret at a fixed screening budget. Points give means across 25 panels. Whiskers are 95% percentile intervals from 10,000 panel bootstrap draws. The dashed lines mark random selection. Higher precision and lower regret are preferable. The intervals describe individual means, while paired contrasts use the same resampled panels for both predictors (Appendix B.7).

### F.3 Track 2B. Verification of computationally designed candidates

We next evaluate the candidates that design campaigns actually assayed. This comparison assesses retrospective selection within a measured panel. It cannot establish an improvement over the generators’ own rankings or estimate the yield of all attempted designs.

Across 183,041 within-target comparisons from the design collections, 20.6% have |Δp*K_d_*| ≤ 0.30, 32.4% lie between the margins, and 47.0% reach the impactful range. The discrete evaluation uses a sampled set of 5,069 pairs. Selection uses quantitative panels and includes small measured differences.

On the full cohort, the composition-based linear model attains 0.619 Ordinal AUC but only 0.153 precision at 20%, below the 0.194 random reference (Table S26).

On all 1,354 designs, three-state MINT has the highest observed Ordinal AUC and the lowest regret, while zero-shot ESMC cosine has the highest precision. The full cohort supports sequence-based evaluation throughout. A smaller set allows a direct comparison with structural methods.

**Table S26:** Verification across 1,354 assayed designs. The full cohort covers 26 antigen groups and 20 quantitative panels. The first score column reports Sign, Impact and Ordinal AUC. Precision uses a 20% budget. Regret is the gap in p*K_d_* between the best assayed and best selected candidate. Only sequence inputs are available throughout this cohort.

| **Generative Scorer / Verifier**<br>**(Sequence and controls)** | **Pairwise AUC**<br>**(Sign / Imp / Ord)** | **Spearman**<br>*ρ* | **Top-Bind**<br>**AUC** | **Prec@20%**<br>**(EF)** | **Regret** ↓<br>**(**Δ**p***K<sub>d</sub>***)** |
|---|---|---|---|---|---|
| Random reference | 0.500/0.500/0.500 | +0.000 | 0.500 | 0.194 (1.00×) | 0.630 |
| Biophys+AAC | 0.683/0.544/0.619 | +0.057 | 0.502 | 0.153 (0.79×) | 0.516 |
| *k*-mer Ridge | 0.535/0.480/0.528 | +0.008 | 0.464 | 0.157 (0.81×) | 0.728 |
| ESMC cosine ZS | 0.578/0.592/0.567 | +0.064 | **0.550** | **0.276** (1.42×) | 0.430 |
| ESM2 ZS | 0.454/0.560/0.440 | −0.040 | 0.457 | 0.194 (1.00×) | 0.710 |
| AbLang2 ZS | 0.525/0.569/0.527 | −0.017 | 0.499 | 0.173 (0.89×) | 0.575 |
| ESMC ZS | 0.415/0.604/0.428 | −0.029 | 0.428 | 0.182 (0.94×) | 0.687 |
| ESMC+AbLang2 ZS | 0.497/0.611/0.489 | −0.022 | 0.470 | 0.199 (1.03×) | 0.548 |
| ESM2 binary | 0.649/0.568/0.595 | +0.110 | 0.494 | 0.192 (0.99×) | 0.525 |
| AbLang2 binary | 0.552/0.492/0.522 | +0.052 | 0.507 | 0.187 (0.96×) | 0.847 |
| ESMC raw diff. binary | 0.614/0.550/0.573 | +0.038 | 0.467 | 0.251 (1.29×) | 0.614 |
| ESMC multiscale binary | 0.684/0.462/0.600 | +0.086 | 0.503 | 0.236 (1.22×) | 0.504 |
| Hybrid binary | 0.604/0.520/0.571 | −0.012 | 0.456 | 0.185 (0.96×) | 0.464 |
| ESMC three-state | 0.687/0.558/0.607 | +0.073 | 0.488 | 0.231 (1.19×) | 0.512 |
| Hybrid three-state | 0.603/0.607/0.570 | +0.000 | 0.471 | 0.188 (0.97×) | 0.442 |
| Hybrid XGBoost | 0.538/0.601/0.531 | +0.059 | 0.490 | 0.170 (0.88×) | 0.811 |
| Hybrid bilinear | 0.540/0.545/0.507 | −0.037 | 0.474 | 0.171 (0.88×) | 0.571 |
| Hybrid siamese | 0.609/0.533/0.543 | −0.010 | 0.438 | 0.164 (0.85×) | 0.671 |
| MINT ZS | 0.470/0.581/0.491 | −0.045 | 0.488 | 0.214 (1.10×) | 0.472 |
| MINT three-state | 0.719/0.556/**0.635** | +0.187 | 0.542 | 0.233 (1.20×) | **0.391** |
| LogiCA | 0.484/0.553/0.476 | +0.003 | 0.436 | 0.128 (0.66×) | 0.672 |
| Scalar Ridge | 0.568/0.557/0.553 | +0.049 | 0.521 | 0.171 (0.88×) | 0.632 |
| Scalar MLP | 0.528/0.541/0.515 | −0.038 | 0.457 | 0.137 (0.71×) | 0.747 |

### F.4 Matched evaluation of sequence- and structure-based verifiers

On the same 351 designs with structural inputs, three-state MINT again has the highest observed Ordinal AUC (0.685), closely followed by binary ESM2 (0.681). Their respective 95% intervals, [0.601, 0.748] and [0.597, 0.737], overlap. These marginal intervals do not establish a difference between the two predictors. ESMC cosine leads on precision (0.332) and AntiFold has the lowest regret (0.252). Among structural predictors, GearBind has the highest overall Ordinal AUC (0.639). On the fixed-scaffold IgDesign subgroup, PRODIGY+SASA scores 0.713 (Table S27).

The full and matched evaluations differ in candidate composition. We therefore compare representations within the matched cohort and avoid attributing score differences between the two cohorts to structural information alone.

**Table S27:** Verification on 351 designs with structural inputs. All 30 predictors, the random reference and two scalar regressors score identical candidates. The first score column gives Sign / Ordinal AUC. IgDesign and nanobody columns report subgroup Ordinal AUC. Precision, enrichment and regret use a nominal 20% budget in 12 eligible panels.

| **Predictor** | **Sign / Ord.** | **IgDes.** | **VHH** | *ρ* | **Top-B.** | **Prec@20% (EF)** | **Regret** ↓ |
|---|---|---|---|---|---|---|---|
| Random reference | 0.50/0.500 | 0.500 | 0.500 | +0.000 | 0.500 | 0.207 (1.00×) | 0.561 |
| Biophys+AAC | 0.72/0.644 | 0.530 | **0.760** | +0.059 | 0.467 | 0.131 (0.63×) | 0.577 |
| *k*-mer Ridge | 0.48/0.504 | 0.439 | 0.557 | −0.052 | 0.363 | 0.111 (0.53×) | 0.628 |
| ESMC cosine ZS | 0.57/0.566 | 0.440 | 0.623 | +0.024 | 0.561 | **0.332** (1.60×) | 0.261 |
| ESM2 ZS | 0.51/0.476 | 0.447 | 0.491 | −0.014 | 0.460 | 0.227 (1.10×) | 0.603 |
| AbLang2 ZS | 0.48/0.489 | 0.533 | 0.500 | −0.016 | 0.479 | 0.177 (0.86×) | 0.513 |
| ESMC ZS | 0.45/0.455 | 0.526 | 0.433 | −0.001 | 0.437 | 0.214 (1.03×) | 0.481 |
| ESMC+AbLang2 ZS | 0.45/0.453 | 0.532 | 0.433 | −0.023 | 0.424 | 0.207 (1.00×) | 0.467 |
| ESM2 binary | 0.77/0.681 | 0.600 | 0.757 | +0.162 | 0.524 | 0.208 (1.00×) | 0.508 |
| AbLang2 binary | 0.55/0.538 | 0.575 | 0.500 | +0.063 | 0.510 | 0.220 (1.06×) | 0.772 |
| ESMC raw diff. binary | 0.49/0.481 | 0.571 | 0.460 | −0.075 | 0.374 | 0.237 (1.15×) | 0.620 |
| ESMC multiscale binary | 0.62/0.558 | 0.594 | 0.568 | +0.044 | 0.432 | 0.210 (1.02×) | 0.772 |
| Hybrid binary | 0.57/0.567 | 0.501 | 0.630 | −0.071 | 0.401 | 0.142 (0.69×) | 0.657 |
| ESMC three-state | 0.62/0.550 | 0.587 | 0.560 | −0.001 | 0.386 | 0.210 (1.02×) | 0.786 |
| Hybrid three-state | 0.59/0.572 | 0.508 | 0.644 | −0.069 | 0.407 | 0.146 (0.70×) | 0.634 |
| Hybrid XGBoost | 0.58/0.558 | 0.498 | 0.596 | −0.024 | 0.479 | 0.206 (1.00×) | 0.566 |
| Hybrid bilinear | 0.64/0.636 | 0.559 | 0.700 | −0.023 | 0.535 | 0.259 (1.25×) | 0.495 |
| Hybrid siamese | 0.52/0.518 | 0.468 | 0.550 | +0.035 | 0.410 | 0.154 (0.75×) | 0.600 |
| MINT ZS | 0.47/0.490 | 0.455 | 0.550 | +0.026 | 0.484 | 0.257 (1.24×) | 0.376 |
| MINT three-state | 0.79/**0.685** | 0.686 | 0.704 | +0.260 | 0.503 | 0.240 (1.16×) | 0.536 |
| LogiCA | 0.45/0.465 | 0.524 | 0.445 | +0.116 | 0.462 | 0.250 (1.21×) | 0.467 |
| SaProt ZS | 0.55/0.532 | 0.464 | 0.587 | +0.025 | 0.448 | 0.211 (1.02×) | 0.565 |
| PRODIGY+SASA | 0.54/0.546 | **0.713** | 0.428 | +0.072 | **0.573** | 0.216 (1.04×) | 0.463 |
| ProteinMPNN | 0.53/0.527 | 0.591 | 0.467 | +0.124 | 0.457 | 0.209 (1.01×) | 0.609 |
| AntiFold | 0.65/0.589 | 0.669 | 0.599 | +0.072 | 0.467 | 0.257 (1.24×) | **0.252** |
| ESM-IF1 | 0.54/0.492 | 0.587 | 0.414 | +0.111 | 0.497 | 0.308 (1.49×) | 0.445 |
| SaProt three-state | 0.44/0.462 | 0.498 | 0.444 | +0.113 | 0.457 | 0.147 (0.71×) | 0.608 |
| ANTIPASTI | 0.43/0.395 | 0.573 | 0.253 | −0.063 | 0.386 | 0.150 (0.72×) | 0.851 |
| GearBind | 0.76/0.639 | 0.643 | 0.668 | +0.192 | 0.533 | 0.247 (1.20×) | 0.489 |
| WALLE-Affinity | 0.45/0.475 | 0.606 | 0.396 | +0.030 | 0.435 | 0.157 (0.76×) | 0.656 |
| Node-LogiCA | 0.53/0.524 | 0.581 | 0.472 | +0.002 | 0.445 | 0.212 (1.03×) | 0.513 |
| Scalar Ridge | 0.45/0.467 | 0.531 | 0.451 | −0.007 | 0.469 | 0.141 (0.68×) | 0.655 |
| Scalar MLP | 0.46/0.464 | 0.400 | 0.493 | −0.088 | 0.368 | 0.100 (0.48×) | 0.771 |

Both candidate-selection tracks use measured affinity as the endpoint. Task 3 extends the evaluation to changes in antibody format and experimental readout.

## G Task 3. Transfer across assays and antibody formats

Transfer from paired-chain antibodies to nanobodies preserves the *K_d_* readout, whereas transfer to a different assay can change the quantity being predicted. We evaluate direct transfer without target labels and assess the contribution of prior affinity training when target labels are available.

### G.1 Transfer settings and evaluation cohorts

We use five grouped folds within each target domain. A grouping unit specifies which observations stay together in a fold. The antigen count used for macro-averaging instead depends on how many pairs support the metric. These quantities can differ substantially (Table S28). In particular, the functional assays use antibody lineages for the folds and support comparisons within the measured domains.

**Table S28:**
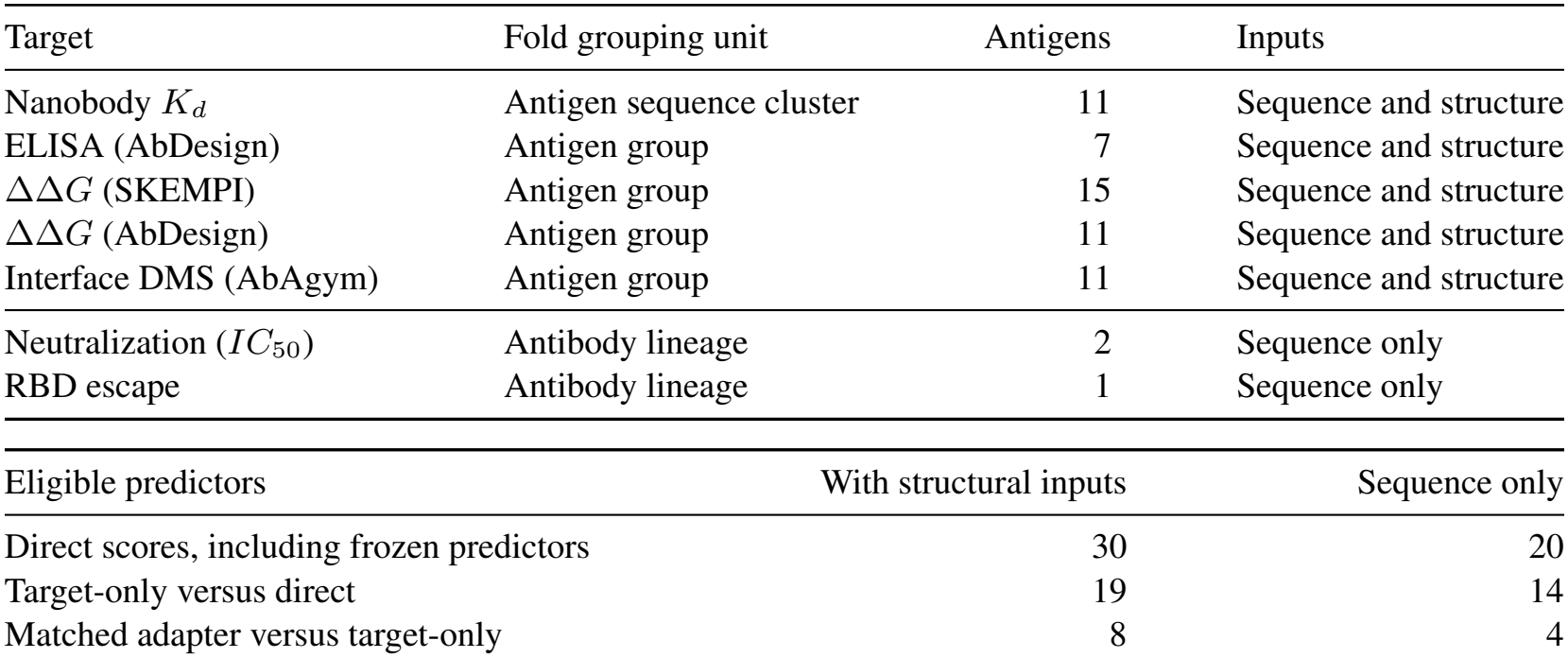
Experimental coverage and grouping units in Task 3. The count is the number of antigen groups entering the reported macro-average. At least five eligible pairs are required per group. Structural inputs are available for the first five evaluations.

Direct transfer applies the affinity predictor without fitting target labels. We remove SKEMPI observations from the source data before evaluating SKEMPI. Table 3 restricts all three conditions to predictors with a matched adapter. Table S29 also reports the comparison of direct and target-only training across all eligible trainable predictors. The medians can differ because the two sets of predictors differ. These experiments evaluate transfer across domains and include no pooled-label training condition.

Figure S9 shows the change for each matched configuration. We subtract the macro Ordinal AUCs reported to three decimal places in Tables S30 and S31. Ties remain in the denominator. Related configurations share representations, so the counts are descriptive.

**Table S29:** Target supervision and the additional value of affinity pretraining. The first block compares all eligible trainable predictors. The second restricts the comparison to those with matched adapters. Scores are median macro Ordinal AUCs. *T > D* counts target-only models scoring above direct transfer. *A > T* counts adapted models scoring above target-only training. Δ is the median within-model difference *A − T*.

|  | All eligible predictors |  |  | Matched predictors |  |  |  |
| Target | Direct | Target only | *T* > *D* | Target only | Adapted | Δ | *A* > *T* |
|---|---|---|---|---|---|---|---|
| Nanobody *K<sub>d</sub>* | .566 | .421 | 3/19 | .472 | .317 | −.158 | 0/8 |
| ELISA (AbDesign) | .521 | .632 | 14/19 | .628 | .618 | −.021 | 3/8 |
| ΔΔ*G* (SKEMPI) | .501 | .579 | 18/19 | .588 | .612 | +.015 | 5/8 |
| ΔΔ*G* (AbDesign) | .571 | .640 | 19/19 | .635 | .655 | +.019 | 8/8 |
| DMS (AbAgym) | .517 | .507 | 3/19 | .510 | .509 | −.004 | 3/8 |
| Neutralization (*IC*<sub>50</sub>) | .450 | .637 | 14/14 | .619 | .604 | −.031 | 2/4 |
| RBD escape | .497 | .826 | 13/14 | .829 | .805 | −.029 | 1/4 |

### G.2 Generalization across antibody formats

The nanobody evaluation preserves the *K_d_* readout while changing the molecular format. Direct transfer scores higher for 15 of the 19 trainable configurations, with one tie. The size and composition of the nanobody training set also change, which limits how much of the difference we can attribute to format alone. This comparison uses grouped folds within the nanobody collection (Table S28).

### G.3 Generalization across experimental readouts

Even two datasets reporting the same quantity yield different estimates of direct performance. For binding free-energy changes, the median direct score is 0.571 on AbDesign and 0.501 on SKEMPI. Table S30 includes the frozen predictors as fixed references. We restrict the paired comparisons to trainable predictors.

**Figure S9:**
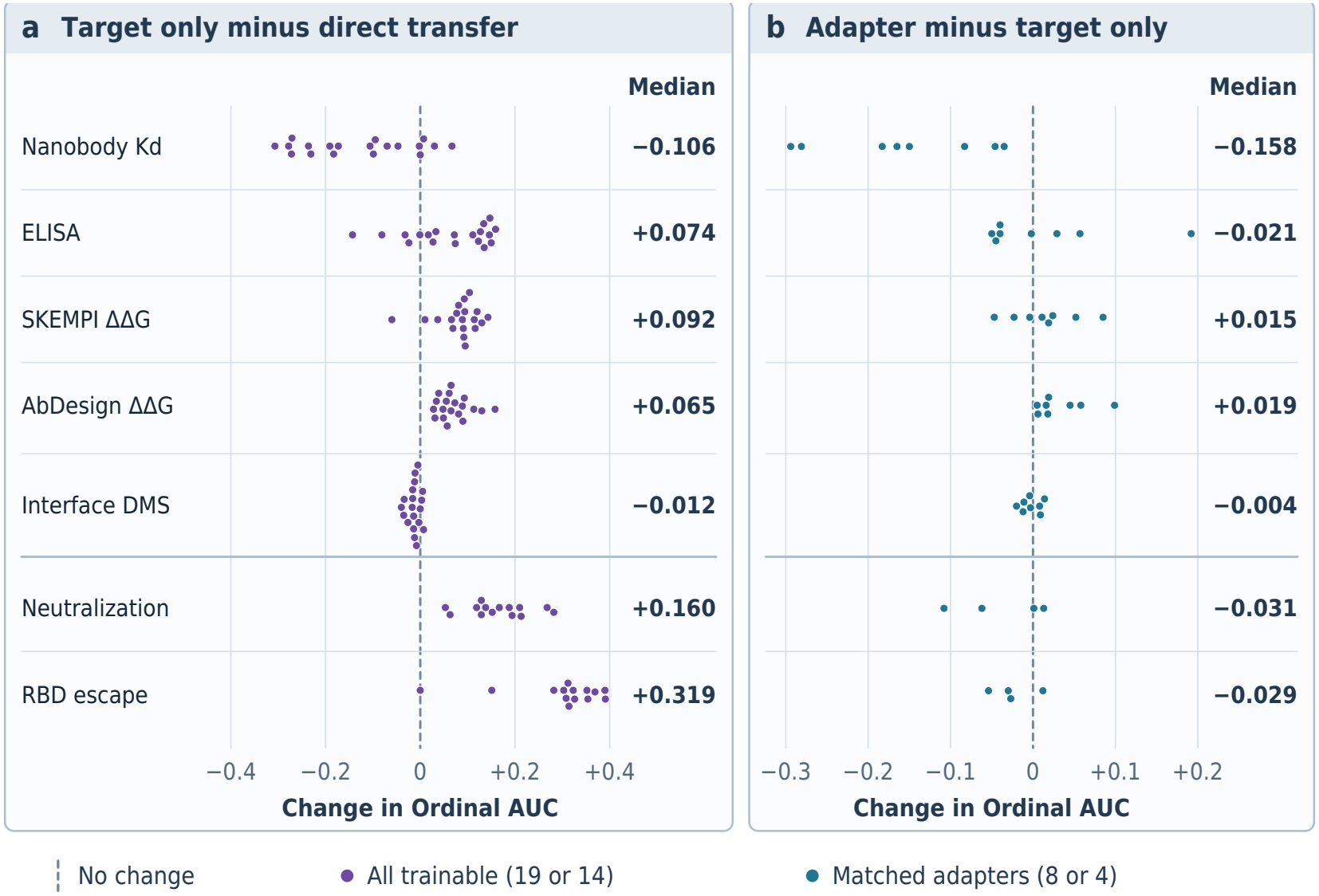
Target supervision and affinity initialization. Each point gives a within-predictor difference in macro Ordinal AUC on the same test folds. **(a)** Target-only training compared with direct affinity transfer. **(b)** Affinity-initialized adapters compared with their target-only counterparts. Both panels use the same row order and different horizontal scales. The right-hand columns give median paired changes. Neutralization and escape use 14 trainable configurations and four matched adapters. The other rows use 19 and eight, respectively.

**Table S30:**
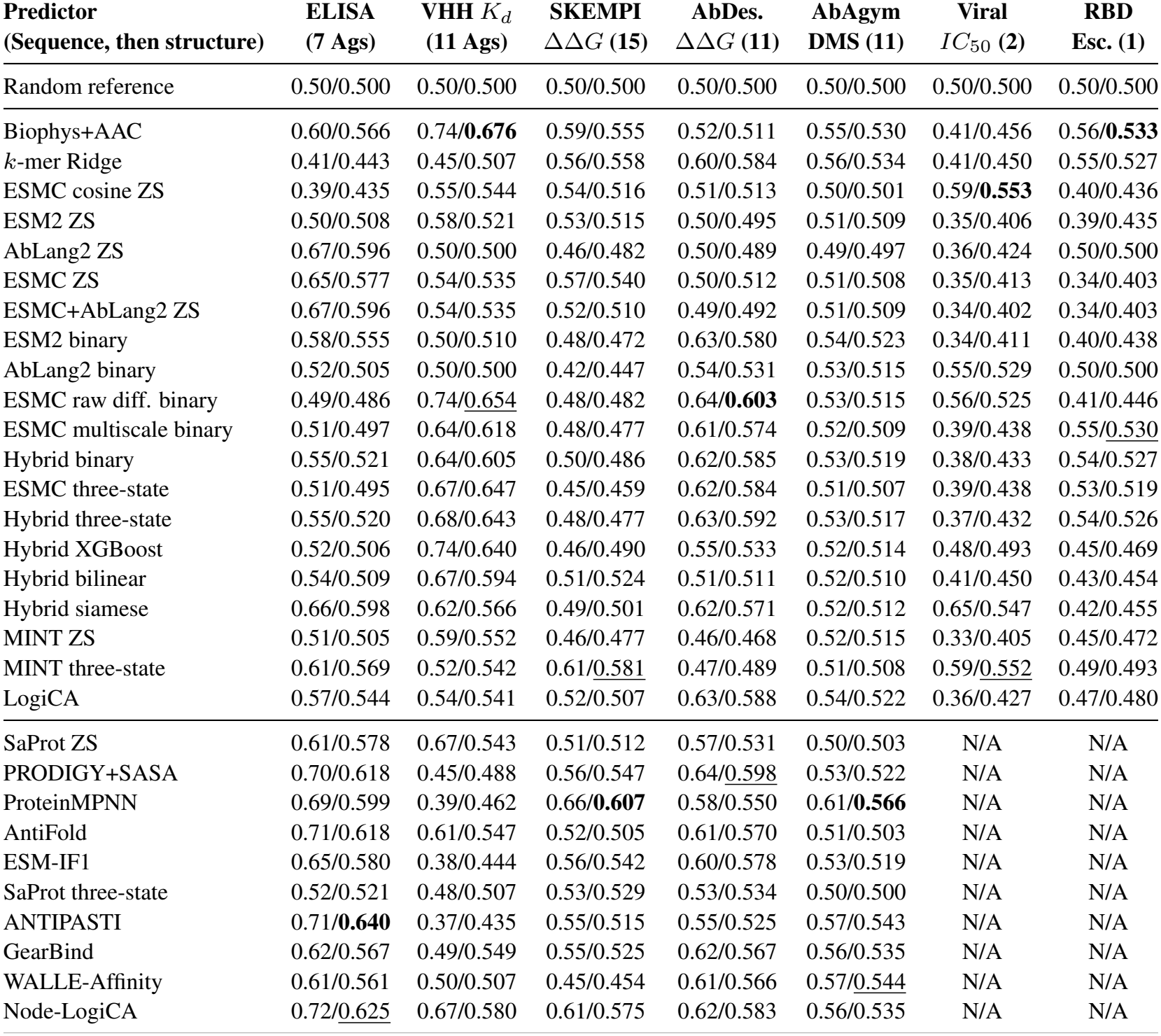
Direct transfer across experimental domains. Entries show antigen-macro Sign and Ordinal AUC without target labels. Antigens require at least five eligible pairs. The final two datasets have sequence inputs only. Zero-shot scores provide fixed references alongside the fitted affinity models.

| **Predictor**<br>**(Sequence, then structure)** | **ELISA**<br>**(7 Ags)** | **VHH** *K<sub>d</sub>*<br>**(11 Ags)** | **SKEMPI**<br>ΔΔ*G* **(15)** | **AbDes.**<br>ΔΔ*G* **(11)** | **AbAgym**<br>**DMS (11)** | **Viral**<br>*IC*<sub>50</sub> **(2)** | **RBD**<br>**Esc. (1)** |
|---|---|---|---|---|---|---|---|
| Random reference | 0.50/0.500 | 0.50/0.500 | 0.50/0.500 | 0.50/0.500 | 0.50/0.500 | 0.50/0.500 | 0.50/0.500 |
| Biophys+AAC | 0.60/0.566 | 0.74/**0.676** | 0.59/0.555 | 0.52/0.511 | 0.55/0.530 | 0.41/0.456 | 0.56/**0.533** |
| *k*-mer Ridge | 0.41/0.443 | 0.45/0.507 | 0.56/0.558 | 0.60/0.584 | 0.56/0.534 | 0.41/0.450 | 0.55/0.527 |
| ESMC cosine ZS | 0.39/0.435 | 0.55/0.544 | 0.54/0.516 | 0.51/0.513 | 0.50/0.501 | 0.59/**0.553** | 0.40/0.436 |
| ESM2 ZS | 0.50/0.508 | 0.58/0.521 | 0.53/0.515 | 0.50/0.495 | 0.51/0.509 | 0.35/0.406 | 0.39/0.435 |
| AbLang2 ZS | 0.67/0.596 | 0.50/0.500 | 0.46/0.482 | 0.50/0.489 | 0.49/0.497 | 0.36/0.424 | 0.50/0.500 |
| ESMC ZS | 0.65/0.577 | 0.54/0.535 | 0.57/0.540 | 0.50/0.512 | 0.51/0.508 | 0.35/0.413 | 0.34/0.403 |
| ESMC+AbLang2 ZS | 0.67/0.596 | 0.54/0.535 | 0.52/0.510 | 0.49/0.492 | 0.51/0.509 | 0.34/0.402 | 0.34/0.403 |
| ESM2 binary | 0.58/0.555 | 0.50/0.510 | 0.48/0.472 | 0.63/0.580 | 0.54/0.523 | 0.34/0.411 | 0.40/0.438 |
| AbLang2 binary | 0.52/0.505 | 0.50/0.500 | 0.42/0.447 | 0.54/0.531 | 0.53/0.515 | 0.55/0.529 | 0.50/0.500 |
| ESMC raw diff. binary | 0.49/0.486 | 0.74/0.654 | 0.48/0.482 | 0.64/**0.603** | 0.53/0.515 | 0.56/0.525 | 0.41/0.446 |
| ESMC multiscale binary | 0.51/0.497 | 0.64/0.618 | 0.48/0.477 | 0.61/0.574 | 0.52/0.509 | 0.39/0.438 | 0.55/0.530 |
| Hybrid binary | 0.55/0.521 | 0.64/0.605 | 0.50/0.486 | 0.62/0.585 | 0.53/0.519 | 0.38/0.433 | 0.54/0.527 |
| ESMC three-state | 0.51/0.495 | 0.67/0.647 | 0.45/0.459 | 0.62/0.584 | 0.51/0.507 | 0.39/0.438 | 0.53/0.519 |
| Hybrid three-state | 0.55/0.520 | 0.68/0.643 | 0.48/0.477 | 0.63/0.592 | 0.53/0.517 | 0.37/0.432 | 0.54/0.526 |
| Hybrid XGBoost | 0.52/0.506 | 0.74/0.640 | 0.46/0.490 | 0.55/0.533 | 0.52/0.514 | 0.48/0.493 | 0.45/0.469 |
| Hybrid bilinear | 0.54/0.509 | 0.67/0.594 | 0.51/0.524 | 0.51/0.511 | 0.52/0.510 | 0.41/0.450 | 0.43/0.454 |
| Hybrid siamese | 0.66/0.598 | 0.62/0.566 | 0.49/0.501 | 0.62/0.571 | 0.52/0.512 | 0.65/0.547 | 0.42/0.455 |
| MINT ZS | 0.51/0.505 | 0.59/0.552 | 0.46/0.477 | 0.46/0.468 | 0.52/0.515 | 0.33/0.405 | 0.45/0.472 |
| MINT three-state | 0.61/0.569 | 0.52/0.542 | 0.61/0.581 | 0.47/0.489 | 0.51/0.508 | 0.59/0.552 | 0.49/0.493 |
| LogiCA | 0.57/0.544 | 0.54/0.541 | 0.52/0.507 | 0.63/0.588 | 0.54/0.522 | 0.36/0.427 | 0.47/0.480 |
| SaProt ZS | 0.61/0.578 | 0.67/0.543 | 0.51/0.512 | 0.57/0.531 | 0.50/0.503 | N/A | N/A |
| PRODIGY+SASA | 0.70/0.618 | 0.45/0.488 | 0.56/0.547 | 0.64/0.598 | 0.53/0.522 | N/A | N/A |
| ProteinMPNN | 0.69/0.599 | 0.39/0.462 | 0.66/**0.607** | 0.58/0.550 | 0.61/**0.566** | N/A | N/A |
| AntiFold | 0.71/0.618 | 0.61/0.547 | 0.52/0.505 | 0.61/0.570 | 0.51/0.503 | N/A | N/A |
| ESM-IF1 | 0.65/0.580 | 0.38/0.444 | 0.56/0.542 | 0.60/0.578 | 0.53/0.519 | N/A | N/A |
| SaProt three-state | 0.52/0.521 | 0.48/0.507 | 0.53/0.529 | 0.53/0.534 | 0.50/0.500 | N/A | N/A |
| ANTIPASTI | 0.71/**0.640** | 0.37/0.435 | 0.55/0.515 | 0.55/0.525 | 0.57/0.543 | N/A | N/A |
| GearBind | 0.62/0.567 | 0.49/0.549 | 0.55/0.525 | 0.62/0.567 | 0.56/0.535 | N/A | N/A |
| WALLE-Affinity | 0.61/0.561 | 0.50/0.507 | 0.45/0.454 | 0.61/0.566 | 0.57/0.544 | N/A | N/A |
| Node-LogiCA | 0.72/0.625 | 0.67/0.580 | 0.61/0.575 | 0.62/0.583 | 0.56/0.535 | N/A | N/A |

### G.4 Contribution of target-specific supervision

Target-only training outperforms direct transfer for all 14 eligible configurations on neutralization and for 13 on escape. Both free-energy datasets favor target-only training for most predictors. Interface DMS shows a different pattern. Only three of 19 configurations improve, and both medians are close to chance. The relative ordering of two training conditions alone can therefore overstate their practical utility.

To estimate the contribution of prior affinity training, we compare target-only scores in the first block of Table S31 with scores from the corresponding adapted models on the same folds.

**Table S31:** Target-only training and affinity-initialized adaptation. Entries give antigen-macro Sign and Ordinal AUC under five-fold grouped evaluation. The first block covers the 19 fitted predictors where inputs are available. The second reports 11 adaptation settings. Frozen references are omitted.

| **Predictor**<br>**(Sign / Ordinal)** | **ELISA**<br>**(7 Ags)** | **VHH** *K<sub>d</sub>*<br>**(11 Ags)** | **SKEMPI**<br>ΔΔ*G* **(15)** | **AbDes.**<br>ΔΔ*G* **(11)** | **AbAgym**<br>**DMS (11)** | **Viral**<br>*IC*<sub>50</sub> **(2)** | **RBD**<br>**Esc. (1)** |
|---|---|---|---|---|---|---|---|
| *Target-only training* |  |  |  |  |  |  |  |
| Biophys+AAC | 0.49/0.485 | 0.37/0.404 | 0.69/0.636 | 0.75/0.669 | 0.52/0.516 | 0.64/0.575 | 0.79/0.684 |
| *k*-mer Ridge | 0.44/0.460 | 0.40/0.437 | 0.61/0.568 | 0.75/**0.674** | 0.54/0.520 | 0.61/0.579 | 0.92/0.809 |
| ESM2 binary | 0.55/0.523 | 0.39/0.415 | 0.60/0.566 | 0.66/0.614 | 0.48/0.488 | 0.81/0.679 | 0.95/0.829 |
| AbLang2 binary | 0.69/0.628 | 0.50/0.500 | 0.56/0.539 | 0.60/0.562 | 0.50/0.498 | 0.65/0.592 | 0.50/0.500 |
| ESMC raw diff. binary | 0.72/0.632 | 0.48/0.463 | 0.65/0.612 | 0.71/0.651 | 0.51/0.507 | 0.73/0.654 | 0.95/0.836 |
| ESMC multiscale binary | 0.75/0.647 | 0.36/0.347 | 0.59/0.581 | 0.71/0.655 | 0.51/0.506 | 0.70/0.626 | 0.95/0.833 |
| Hybrid binary | 0.75/0.655 | 0.38/0.369 | 0.60/0.579 | 0.69/0.646 | 0.50/0.503 | 0.73/0.646 | 0.95/0.835 |
| ESMC three-state | 0.75/0.654 | 0.36/0.340 | 0.59/0.575 | 0.71/0.649 | 0.51/0.507 | 0.68/0.632 | 0.95/**0.845** |
| Hybrid three-state | 0.76/0.667 | 0.38/0.365 | 0.60/0.572 | 0.69/0.641 | 0.51/0.506 | 0.71/0.642 | 0.94/0.840 |
| Hybrid XGBoost | 0.72/0.641 | 0.37/0.409 | 0.67/0.610 | 0.68/0.626 | 0.48/0.488 | 0.73/0.660 | 0.89/0.792 |
| Hybrid bilinear | 0.64/0.583 | 0.37/0.421 | 0.63/0.601 | 0.70/0.641 | 0.49/0.494 | 0.64/0.602 | 0.92/0.823 |
| Hybrid siamese | 0.65/0.597 | 0.47/0.460 | 0.61/0.590 | 0.74/0.660 | 0.51/0.507 | 0.80/0.685 | 0.90/0.807 |
| MINT three-state | 0.39/0.426 | 0.66/0.609 | 0.51/0.521 | 0.57/0.562 | 0.52/0.513 | 0.63/0.605 | 0.90/0.805 |
| LogiCA | 0.77/0.671 | 0.26/0.358 | 0.60/0.573 | 0.67/0.616 | 0.48/0.488 | 0.83/**0.709** | 0.94/0.834 |
| SaProt three-state | 0.60/0.548 | 0.51/0.505 | 0.59/0.566 | 0.62/0.589 | 0.51/0.507 | N/A | N/A |
| ANTIPASTI | 0.66/0.616 | 0.37/0.442 | 0.65/0.606 | 0.69/0.638 | 0.55/0.531 | N/A | N/A |
| GearBind | 0.74/0.639 | 0.54/0.502 | 0.75/**0.668** | 0.68/0.632 | 0.57/**0.538** | N/A | N/A |
| WALLE-Affinity | 0.77/**0.672** | 0.37/0.408 | 0.60/0.568 | 0.65/0.605 | 0.51/0.504 | N/A | N/A |
| Node-LogiCA | 0.77/0.658 | 0.67/**0.610** | 0.70/0.644 | 0.71/0.640 | 0.54/0.523 | N/A | N/A |
| *Affinity-initialized adaptation* |  |  |  |  |  |  |  |
| Hybrid *L*<sup>2</sup>-SP | 0.68/0.621 | 0.37/0.383 | 0.62/0.575 | 0.73/0.670 | 0.51/0.510 | 0.81/**0.702** | 0.94/0.840 |
| Hybrid residual | 0.64/0.590 | 0.50/**0.483** | 0.71/**0.625** | 0.75/**0.673** | 0.47/0.484 | 0.77/0.679 | 0.93/**0.842** |
| ESMC 3S *K<sub>d</sub>* adapter | 0.74/**0.652** | 0.25/0.305 | 0.64/0.599 | 0.71/0.654 | 0.50/0.503 | 0.59/0.570 | 0.93/0.818 |
| Hybrid bilinear *K<sub>d</sub>* adapter | 0.72/0.640 | 0.24/0.338 | 0.63/0.597 | 0.72/0.660 | 0.50/0.503 | 0.65/0.615 | 0.91/0.793 |
| MINT 3S *K<sub>d</sub>* adapter | 0.70/0.618 | 0.28/0.315 | 0.64/0.606 | 0.72/0.661 | 0.50/0.502 | 0.64/0.606 | 0.92/0.817 |
| LogiCA *K<sub>d</sub>* adapter | 0.71/0.621 | 0.25/0.312 | 0.63/0.592 | 0.72/0.661 | 0.50/0.502 | 0.63/0.601 | 0.90/0.780 |
| WALLE-Affinity *L*<sup>2</sup>-SP | 0.67/0.600 | 0.40/0.427 | 0.65/0.592 | 0.71/0.636 | 0.53/**0.522** | N/A | N/A |
| SaProt 3S *K<sub>d</sub>* adapter | 0.67/0.577 | 0.27/0.340 | 0.67/0.618 | 0.71/0.647 | 0.52/0.515 | N/A | N/A |
| ANTIPASTI *K<sub>d</sub>* adapter | 0.64/0.576 | 0.23/0.292 | 0.67/0.617 | 0.71/0.644 | 0.53/0.519 | N/A | N/A |
| GearBind *K<sub>d</sub>* adapter | 0.66/0.594 | 0.26/0.319 | 0.67/0.621 | 0.72/0.650 | 0.53/0.518 | N/A | N/A |
| Node-LogiCA *K<sub>d</sub>* adapter | 0.70/0.618 | 0.30/0.329 | 0.67/0.621 | 0.72/0.656 | 0.53/0.520 | N/A | N/A |

### G.5 Contribution of affinity initialization

The eight matched adapters correspond to three-state ESMC, the bilinear ESMC+AbLang2+LLR model, three-state MINT, LogiCA, three-state SaProt, ANTIPASTI, GearBind and Node-LogiCA. Only the first four apply to the sequence-only domains. The detailed table also reports two *L*^2^-SP configurations and a residual adapter. These three additional settings do not enter the matched counts.

The benefit of initialization varies across predictors even within one domain. On neutralization, the bilinear and three-state MINT adapters improve over target-only training by 0.013 and 0.001 Ordinal AUC, respectively. The other two adapters score lower. All eight adapters improve on AbDesign free energy, with a median paired increase of 0.019, while none improves on nanobody affinity (Fig. S10 and Table S29).

**Figure S10:**
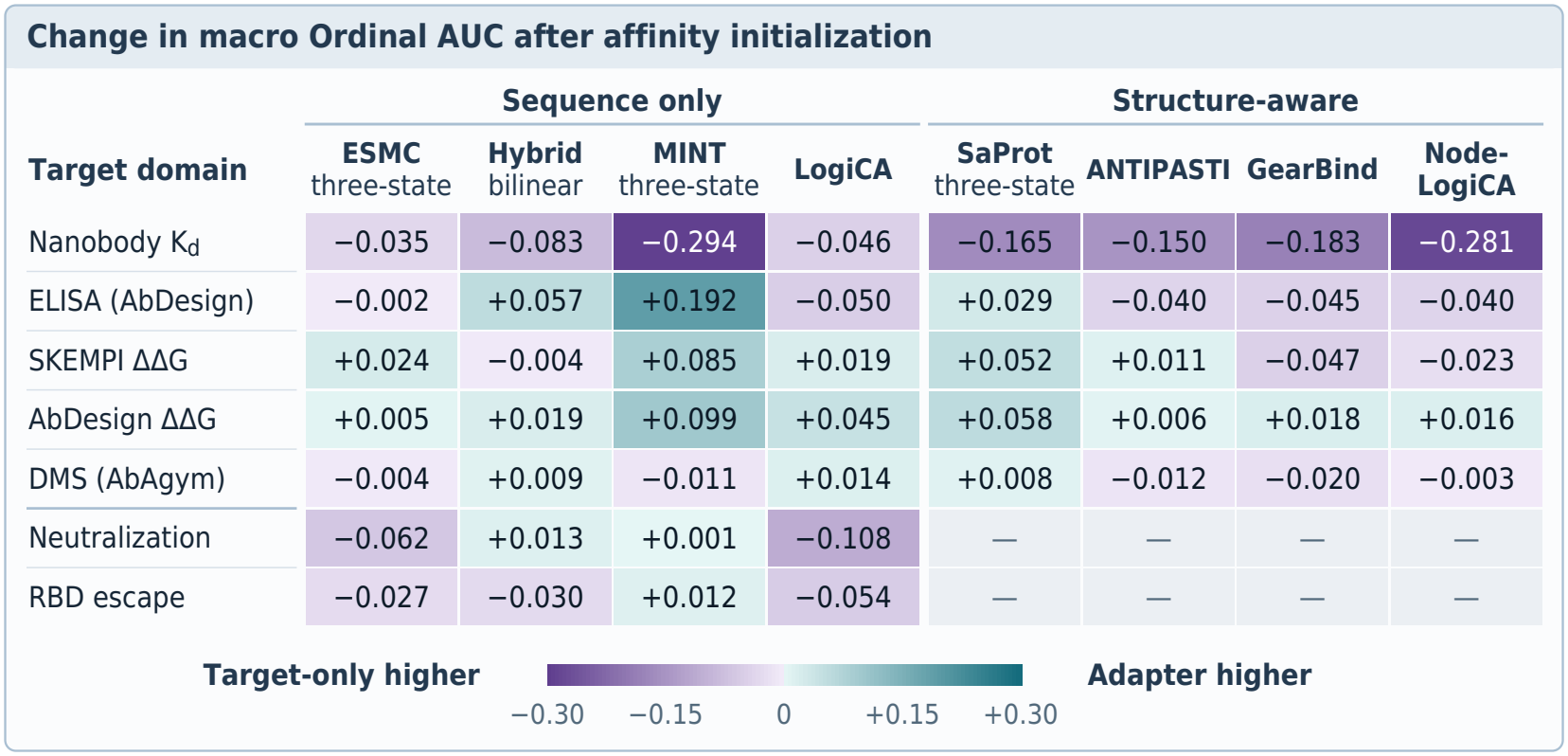
Change in Ordinal AUC after affinity initialization. Each cell subtracts the target-only score from the matched adapter score on the same grouped folds using the three-decimal values in Table S31. Teal favors the adapter and purple favors target-only training. Dashes indicate unavailable structural inputs.

## H Generalization across prediction tasks and molecular contexts

Each cross-task correlation compares the rankings of predictors shared by two evaluations. We use four-decimal model scores and average ranks for ties, excluding the random reference and both scalar controls. Within-panel correlations instead compare candidates scored by one predictor.

### H.1 Agreement across experimental objectives

Across 30 predictors, maturation Ordinal AUC correlates weakly with general screening precision (*ρ* = 0.14) and with Ordinal AUC on matched designs (*ρ* = −0.15). Figure S11 also reports agreement for the full design cohort. This changes both the set of candidates and the set of eligible predictors.

#### Shared campaigns

Matching on antigen group and source identifies five general panels represented in the full design inventory. Four IgDesign panels contribute 225 evaluated candidates and one Shanker panel contributes 60, together accounting for 285 of 1,237 Track 2A candidates (23.0%). The number also present among the 351 structurally matched designs cannot be determined from panel counts alone.

#### Sensitivity to overlap

We remove these five panels from Track 2A and recompute mean precision over the remaining 20 panels (952 candidates) from the four-decimal panel scores. Across the same 30 predictors, its correlations with maturation Ordinal AUC, design Ordinal AUC and design precision are −0.06, 0.43 and −0.04, respectively. The stronger agreement with design ranking persists. This analysis excludes shared panel identities but can retain related molecular systems.

**Figure S11:**
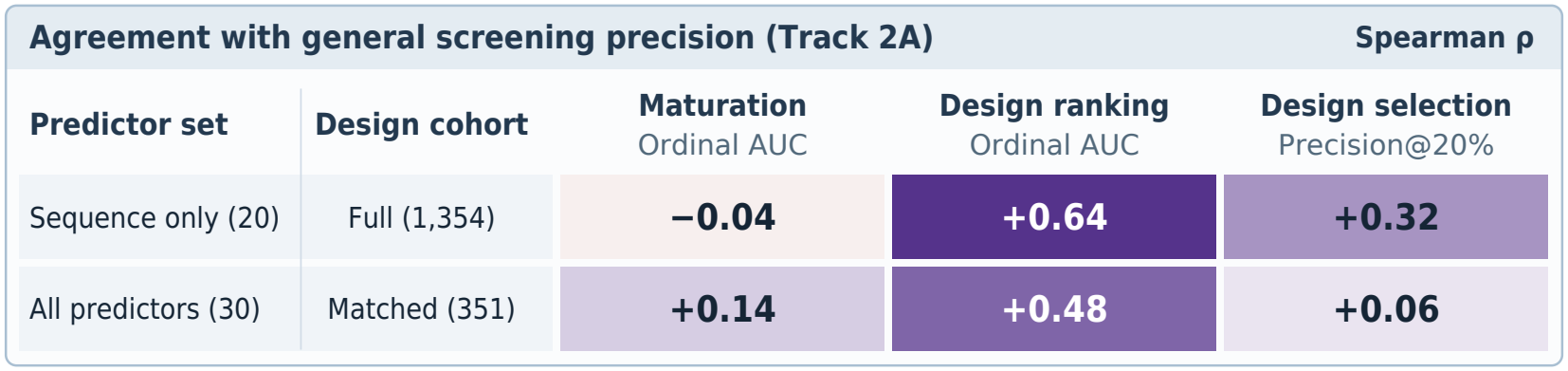
Agreement with general screening precision. Each cell gives Spearman’s *ρ* between general screening Precision@20% and the indicated metric. The matched design analysis covers 30 predictors on 351 designs. The full design analysis covers 20 sequence predictors on 1,354 designs. Both rows use all 25 general panels (Tables S18, S25, S26 and S27).

### H.2 Agreement across measurement domains

Agreement with the maturation ranking varies even between two evaluations of free-energy changes. The correlation is *ρ* = 0.40 for SKEMPI and *ρ* = 0.004 for AbDesign. It reaches 0.58 for ELISA and −0.25 for nanobody affinity. Among the 20 sequence predictors the correlation with neutralization is −0.47 (Fig. S12). These associations describe the common predictors in each comparison. They do not estimate the benefit of pretraining for a particular model.

**Figure S12:**
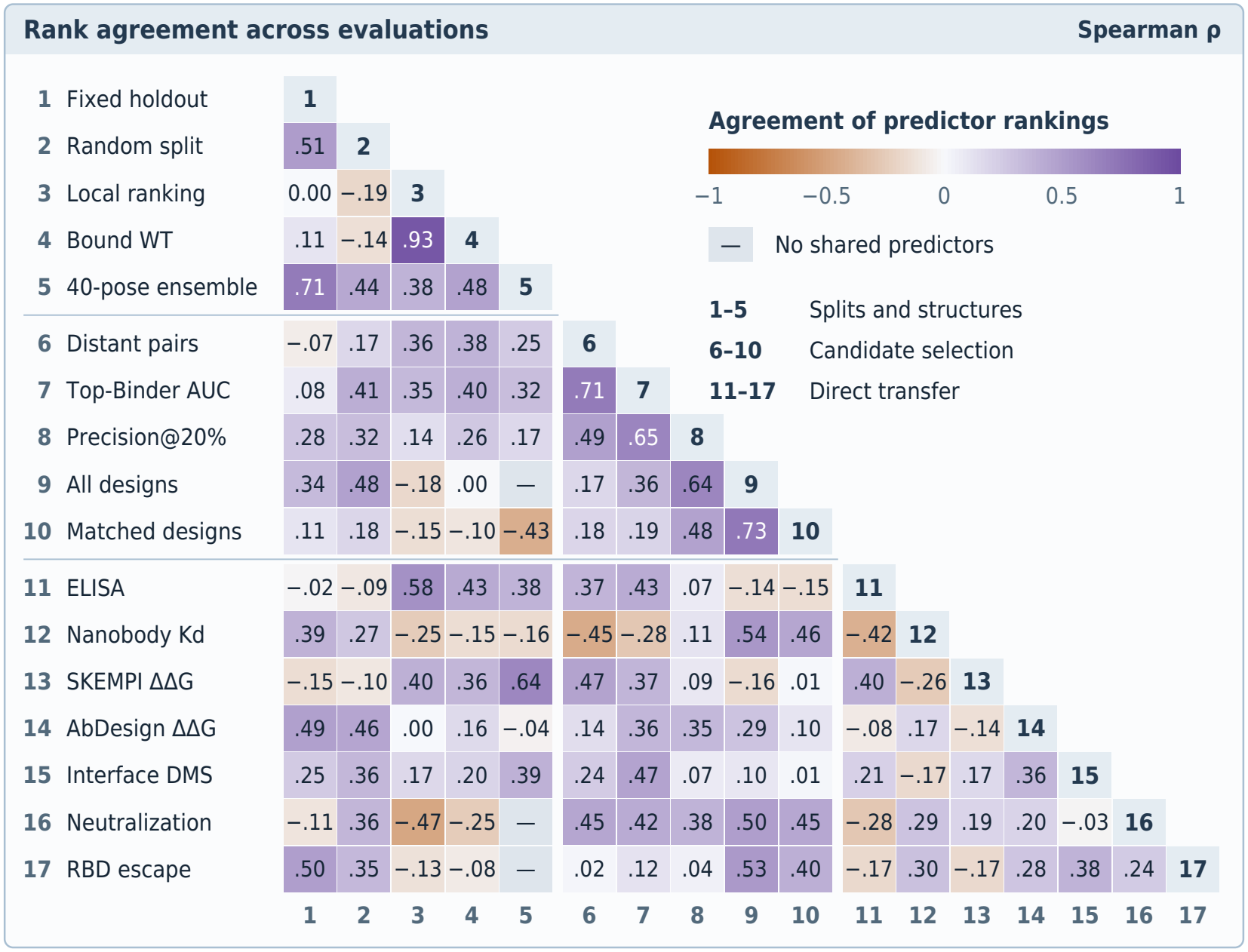
Agreement across experimental settings. Cells report Spearman’s *ρ* on the intersection of eligible predictors. Columns follow the numbered rows. All evaluations use Ordinal AUC except Top-Binder AUC and Precision@20% (7 and 8). Rows 11–17 show direct transfer. The 40-pose ensemble covers ten structural predictors. Full designs, neutralization and escape each cover 20 sequence predictors. Dashes indicate no shared predictors.

### H.3 Generalization across mutated binding partners

A model that scores only the antibody must assign identical scores when only the antigen changes. This limitation is hard to see in an aggregate maturation score because 94% of Local comparisons vary the antibody. We therefore separate antibody-side (Ab-Mut) and antigen-side (Ag-Mut) comparisons across experimental settings.

Table S32 counts evaluation instances. Of the 5,166 distant pairs in the partner inventory, 3,211 enter the LOACO inventory and 3,210 contribute to Ordinal AUC across 19 clusters (Table S7). A pair may occur in more than one suite. The inventory gives deduplicated counts separately. Global pairs can vary both partners.

For each partner we require at least five pairs per cluster before applying metric support rules. This leaves 18 antibody-side and nine antigen-side clusters. To assess the effect of cluster composition, we repeat the comparison on five co-crystal clusters with at least five pairs on each side (Fig. S13). Tables S33 and S34 report both sets of scores.

**Table S32:** Pair and sequence counts by mutated partner. Local pairs vary one binding partner at a time. Global pairs can differ on both sides. Counts may overlap between evaluations.

| **Evaluation Suite** | **Task Family** | **Pairs** | **Ab-Mut (%)** | **Ag-Mut (%)** | **Global** | **Abs / Ags** |
|---|---|---|---|---|---|---|
| LOACO-Local (L1–L3 *K<sub>d</sub>*) | Maturation | 12,267 | 11,533 (94.0%) | 734 (6.0%) | 0 | 9,434 / 265 |
| Candidate (*d*<sub>Lev</sub> > 3 *K<sub>d</sub>*) | Selection | 5,166 | 5,166 (100.0%) | 0 (0.0%) | 0 | 6,632 / 43 |
| Cross-Antigen Global *K<sub>d</sub>* | Selection | 12,485 | 0 (0.0%) | 1 (0.0%) | 12,484 | 12,730 / 169 |
| Generative Redesign (1,354) | Selection (Gen.) | 5,069 | 5,069 (100.0%) | 0 (0.0%) | 0 | 1,334 / 24 |
| SKEMPI 2.0 ΔΔ*G* | Mat. / Transf. | 2,419 | 1,601 (66.2%) | 818 (33.8%) | 0 | 536 / 271 |
| AbAgym Interface DMS | Cross-Modal | 16,754 | 2,420 (14.4%) | 14,334 (85.6%) | 0 | 847 / 10,689 |
| AbBiBench Enrichment | Cross-Modal | 8,634 | 8,634 (100.0%) | 0 (0.0%) | 0 | 7,077 / 4 |
| ELISA (AbDesign) | Cross-Modal | 2,517 | 2,517 (100.0%) | 0 (0.0%) | 0 | 670 / 13 |
| NbBench Galectin-3 VHH | Cross-Modal | 1,019 | 1,019 (100.0%) | 0 (0.0%) | 0 | 521 / 1 |
| AbDesign Mutational ΔΔ*G* | Cross-Modal | 938 | 938 (100.0%) | 0 (0.0%) | 0 | 327 / 18 |
| Cell-Surface *EC*<sub>50</sub> | Cross-Modal | 17 | 17 (100.0%) | 0 (0.0%) | 0 | 15 / 4 |
| Viral Neutralization *IC*<sub>50</sub> | Viral Transf. | 2,967 | 886 (29.9%) | 2,081 (70.1%) | 0 | 343 / 502 |
| SARS-CoV-2 RBD Escape | Viral Transf. | 8,336 | 0 (0.0%) | 8,336 (100.0%) | 0 | 546 / 1,785 |
| Within-Antigen VHH *K<sub>d</sub>* | VHH Dis./Tr. | 520 | 517 (99.4%) | 3 (0.6%) | 0 | 238 / 24 |
| **Within-Target Subtotal** | **Local / Panel** | **66,623** | **40,317<sup>\*</sup>** | **26,306** | **0** | **–** |

<sup>\*</sup>Suite-level totals count evaluation instances, including comparisons represented in more than one task. Exact deduplication by canonical within-target complex pair identifiers across all 13 within-target suites yields 38,947 unique Ab-Mut and 25,606 unique Ag-Mut pairs (64,553 unique within-target pairs total).

**Figure S13:**
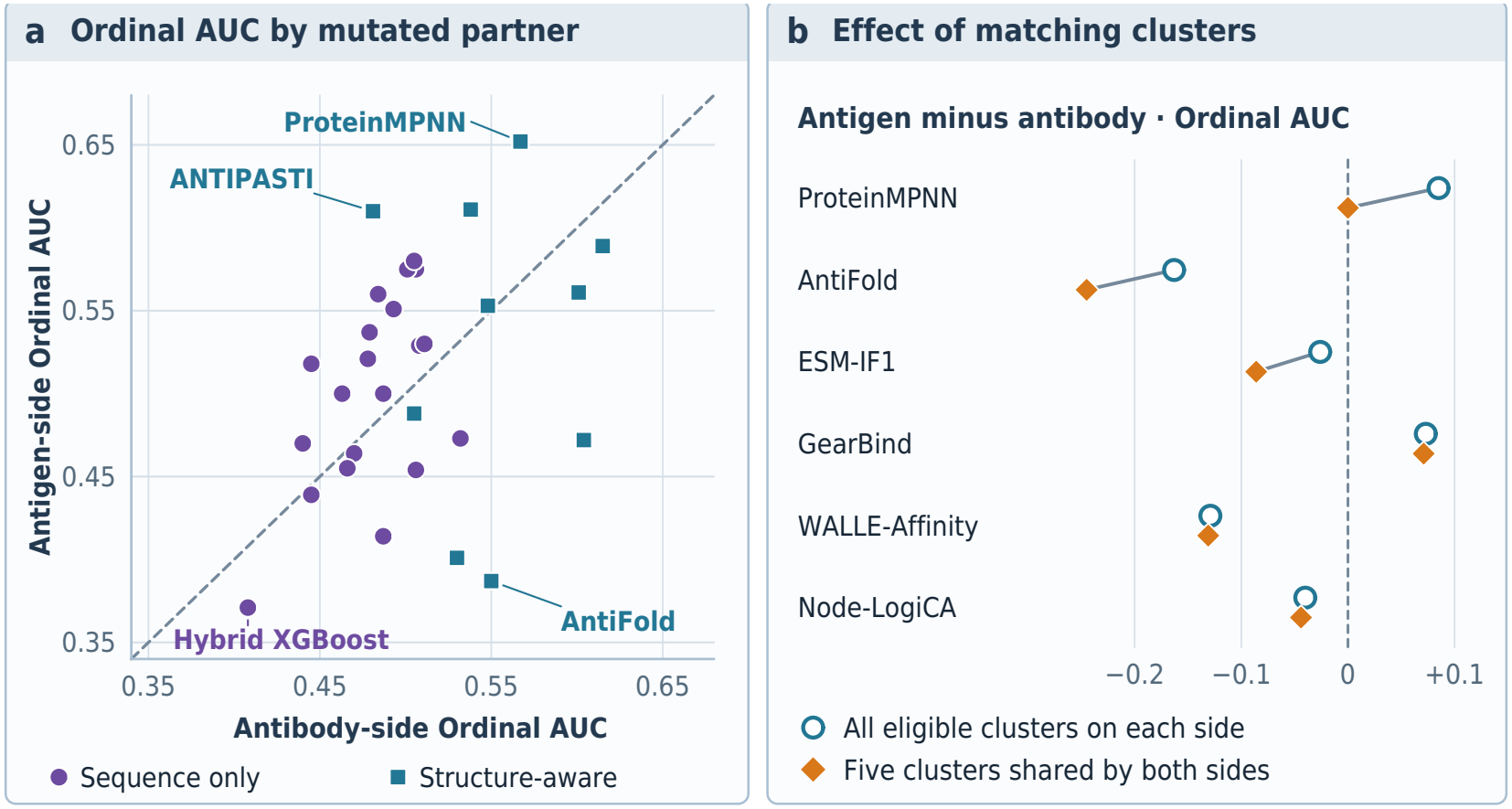
Mutation ranking by binding partner. **(a)** Each point compares one predictor’s Ordinal AUC on antibody-side and antigen-side edits. The diagonal marks equal scores. **(b)** For six structural predictors, we compare the antigen-minus-antibody difference across the eligible sets (nine and 18 clusters, respectively) and on five shared co-crystal clusters (Tables S33 and S34).

**Table S33:** Ranking by mutated partner. Cells give target-macro Sign / Ordinal AUC. The LOACO columns span 18 antibody-side and nine antigen-side clusters with at least five pairs of that type. The final block reports selected adaptation settings. Dashes indicate inapplicable comparisons.

| **Predictor** | **LOACO** |  | **SKEMPI 2.0** ΔΔ*G* |  | **AbAgym DMS** |  |
|  | **Ab (18)** | **Ag (9)** | **Ab-Mut** | **Ag-Mut** | **Ab-Mut** | **Ag-Mut** |
|---|---|---|---|---|---|---|
| Random reference | 0.50/0.500 | 0.50/0.500 | 0.50/0.500 | 0.50/0.500 | 0.50/0.500 | 0.50/0.500 |
| Biophys+AAC | 0.40/0.445 | 0.52/0.518 | 0.52/0.501 | 0.67/0.620 | 0.60/0.560 | 0.54/0.523 |
| *k*-mer Ridge | 0.45/0.470 | 0.45/0.464 | 0.64/0.612 | 0.58/0.563 | 0.59/0.556 | 0.55/0.529 |
| ESMC cosine ZS | 0.46/0.493 | 0.56/0.551 | 0.53/0.518 | 0.55/0.542 | 0.44/0.462 | 0.51/0.511 |
| ESM2 ZS | 0.48/0.484 | 0.59/0.560 | 0.52/0.502 | 0.57/0.538 | 0.48/0.485 | 0.52/0.514 |
| AbLang2 ZS | 0.49/0.487 | 0.50/0.500 | 0.47/0.492 | 0.50/0.500 | 0.47/0.484 | 0.50/0.500 |
| ESMC ZS | 0.49/0.506 | 0.61/0.575 | 0.55/0.536 | 0.61/0.563 | 0.47/0.483 | 0.52/0.514 |
| ESMC+AbLang2 ZS | 0.49/0.501 | 0.61/0.575 | 0.51/0.509 | 0.61/0.563 | 0.48/0.489 | 0.52/0.514 |
| ESM2 binary | 0.38/0.440 | 0.51/0.470 | 0.52/0.509 | 0.45/0.446 | 0.54/0.527 | 0.54/0.522 |
| AbLang2 binary | 0.43/0.463 | 0.50/0.500 | 0.36/0.409 | 0.50/0.500 | 0.63/0.577 | 0.50/0.500 |
| ESMC raw diff. binary | 0.47/0.487 | 0.34/0.414 | 0.56/0.535 | 0.46/0.467 | 0.53/0.519 | 0.52/0.513 |
| ESMC multiscale binary | 0.48/0.478 | 0.55/0.521 | 0.57/0.541 | 0.48/0.456 | 0.51/0.508 | 0.52/0.509 |
| Hybrid binary | 0.51/0.508 | 0.55/0.529 | 0.58/0.559 | 0.49/0.464 | 0.60/0.561 | 0.52/0.508 |
| ESMC three-state | 0.48/0.479 | 0.55/0.537 | 0.57/0.536 | 0.43/0.434 | 0.51/0.508 | 0.52/0.507 |
| Hybrid three-state | 0.51/0.511 | 0.54/0.530 | 0.58/0.562 | 0.44/0.440 | 0.59/0.557 | 0.52/0.507 |
| Hybrid XGBoost | 0.35/0.408 | 0.33/0.371 | 0.47/0.487 | 0.47/0.500 | 0.60/0.566 | 0.50/0.501 |
| Hybrid bilinear | 0.41/0.445 | 0.40/0.439 | 0.58/0.543 | 0.49/0.517 | 0.56/0.533 | 0.51/0.504 |
| Hybrid siamese | 0.44/0.466 | 0.42/0.455 | 0.58/0.546 | 0.55/0.534 | 0.54/0.524 | 0.52/0.509 |
| MINT ZS | 0.49/0.505 | 0.60/0.580 | 0.44/0.463 | 0.62/0.580 | 0.49/0.492 | 0.53/0.521 |
| MINT three-state | 0.55/0.532 | 0.49/0.473 | 0.66/0.618 | 0.62/0.588 | 0.61/0.566 | 0.49/0.494 |
| LogiCA | 0.50/0.506 | 0.44/0.454 | 0.54/0.538 | 0.53/0.506 | 0.59/0.554 | 0.52/0.513 |
| SaProt ZS | 0.57/0.548 | 0.55/0.553 | 0.55/0.552 | 0.57/0.560 | 0.46/0.478 | 0.51/0.510 |
| PRODIGY+SASA | 0.67/0.604 | 0.45/0.472 | 0.59/0.567 | 0.51/0.504 | 0.59/0.559 | 0.52/0.513 |
| ProteinMPNN | 0.62/0.567 | 0.71/**0.652** | 0.58/0.545 | 0.75/**0.681** | 0.62/0.572 | 0.61/**0.565** |
| AntiFold | 0.57/0.550 | 0.35/0.387 | 0.64/0.588 | 0.39/0.424 | 0.52/0.509 | 0.50/0.502 |
| ESM-IF1 | 0.67/**0.615** | 0.62/0.589 | 0.67/0.627 | 0.55/0.535 | 0.52/0.510 | 0.54/0.521 |
| SaProt three-state | 0.50/0.505 | 0.48/0.488 | 0.53/0.530 | 0.54/0.538 | 0.59/0.558 | 0.47/0.485 |
| ANTIPASTI | 0.48/0.481 | 0.71/0.610 | 0.66/0.588 | 0.45/0.451 | 0.64/0.586 | 0.55/0.532 |
| GearBind | 0.55/0.538 | 0.67/0.611 | 0.58/0.575 | 0.61/0.548 | 0.59/0.552 | 0.55/0.531 |
| WALLE-Affinity | 0.54/0.530 | 0.38/0.401 | 0.54/0.519 | 0.43/0.444 | 0.62/0.572 | 0.56/0.537 |
| Node-LogiCA | 0.67/0.601 | 0.65/0.561 | 0.63/0.583 | 0.66/0.605 | 0.59/0.557 | 0.55/0.529 |
| Hybrid *L*<sup>2</sup>-SP | – | – | 0.68/0.609 | 0.51/0.510 | 0.59/0.555 | 0.49/0.499 |
| Hybrid residual | – | – | 0.74/**0.643** | 0.65/0.587 | 0.48/0.486 | 0.47/0.484 |
| WALLE-Affinity *L*<sup>2</sup>-SP | – | – | 0.69/0.612 | 0.56/0.546 | 0.64/**0.587** | 0.50/0.506 |
| Node-LogiCA *K*<sub>*d*</sub> adapter | – | – | 0.71/0.631 | 0.59/0.581 | 0.51/0.506 | 0.53/0.523 |

For ProteinMPNN, the antigen-side advantage of 0.085 Ordinal AUC across eligible clusters disappears on the five shared clusters, where both scores are 0.587. Other predictors retain differences on the matched subset (Table S34). With only five clusters, these comparisons are descriptive. The identity of the mutated partner alone does not establish that the edit lies at the binding interface.

**Table S34:**
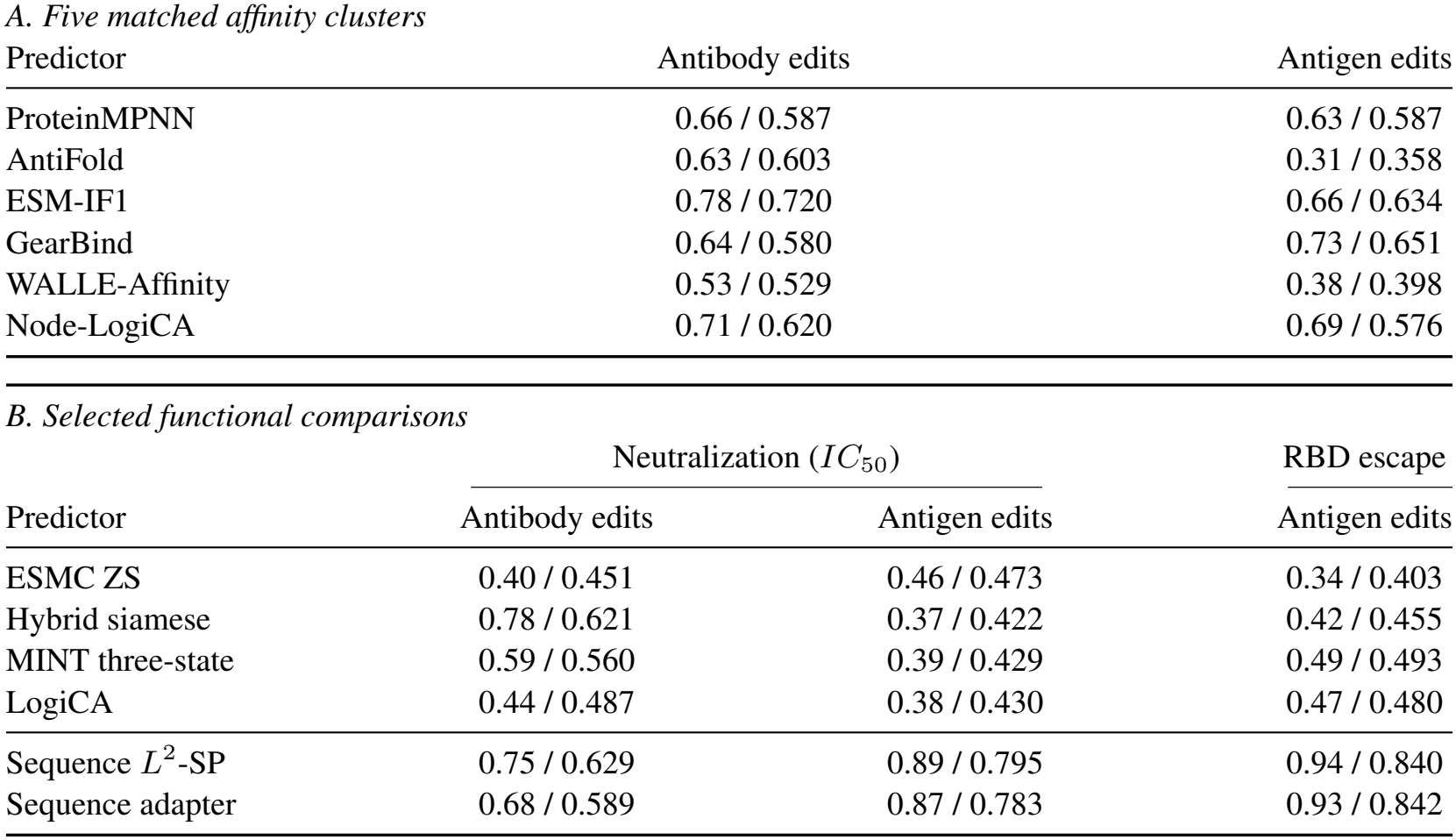
Matched affinity comparisons and selected functional results. Each cell gives Sign / Ordinal AUC. Panel A restricts both mutation types to the same five co-crystal clusters (AgClust-005, 018, 020, 022 and 027). Panel B uses the available functional comparisons and the indicated mutation side.

| *A. Five matched affinity clusters* |  |  |  |
| Predictor | Antibody edits | Antigen edits |  |
|---|---|---|---|
| ProteinMPNN | 0.66 / 0.587 | 0.63 / 0.587 |  |
| AntiFold | 0.63 / 0.603 | 0.31 / 0.358 |  |
| ESM-IF1 | 0.78 / 0.720 | 0.66 / 0.634 |  |
| GearBind | 0.64 / 0.580 | 0.73 / 0.651 |  |
| WALLE-Affinity | 0.53 / 0.529 | 0.38 / 0.398 |  |
| Node-LogiCA | 0.71 / 0.620 | 0.69 / 0.576 |  |
| *B. Selected functional comparisons* |  |  |  |
|  | Neutralization (*IC*<sub>50</sub>) |  | RBD escape |
| Predictor | Antibody edits | Antigen edits | Antigen edits |
| ESMC ZS | 0.40 / 0.451 | 0.46 / 0.473 | 0.34 / 0.403 |
| Hybrid siamese | 0.78 / 0.621 | 0.37 / 0.422 | 0.42 / 0.455 |
| MINT three-state | 0.59 / 0.560 | 0.39 / 0.429 | 0.49 / 0.493 |
| LogiCA | 0.44 / 0.487 | 0.38 / 0.430 | 0.47 / 0.480 |
| Sequence *L*<sup>2</sup>-SP | 0.75 / 0.629 | 0.89 / 0.795 | 0.94 / 0.840 |
| Sequence adapter | 0.68 / 0.589 | 0.87 / 0.783 | 0.93 / 0.842 |

### H.4 Summary of predictive performance across AbRank

Table S35 follows the same predictors across evaluations. Its first three columns keep the local ranking objective fixed and change the partitioning protocol. Each has a different observed leader. The remaining columns change the decision, the candidate population or the structural input.

**Table S35:** Predictive performance across benchmark settings. We report Ordinal AUC except for P20, the precision at a 20% budget. Fixed denotes the development split, R5 the joint split diagnostic and LOACO the primary maturation evaluation. Distant denotes the 19-cluster candidate comparison. The next three columns cover general screening and full or matched design verification. The last column uses the matched 40-pose ensemble. Direct scores for all seven transfer targets appear in the same row order in Table S30.

|  | Local ranking |  |  | Selection |  | Designs |  | Co-fold |
| Predictor | Fixed | R5 | LOACO | Distant | P20 | Full | Matched | 40 poses |
|---|---|---|---|---|---|---|---|---|
| Random reference | .500 | .500 | .500 | .500 | .214 | .500 | .500 | – |
| Biophys+AAC | .605 | .583 | .483 | .464 | .222 | .619 | .644 | – |
| *k*-mer Ridge | .503 | .560 | .445 | .479 | .150 | .528 | .504 | – |
| ESMC cosine ZS | .396 | .501 | .495 | .544 | **.284** | .567 | .566 | – |
| ESM2 ZS | .459 | .497 | .499 | .434 | .210 | .440 | .476 | – |
| AbLang2 ZS | .486 | .485 | .484 | .415 | .162 | .527 | .489 | – |
| ESMC ZS | .468 | .512 | .514 | .461 | .174 | .428 | .455 | – |
| ESMC+AbLang2 ZS | .493 | .505 | .506 | .433 | .188 | .489 | .453 | – |
| ESM2 binary | .574 | .582 | .445 | .494 | .274 | .595 | .681 | – |
| AbLang2 binary | .446 | .475 | .464 | .497 | .190<sup>†</sup> | .522 | .538 | – |
| ESMC raw diff. binary | .547 | .572 | .471 | .405 | .202 | .573 | .481 | – |
| ESMC multiscale binary | .710 | .574 | .497 | .432 | .236 | .600 | .558 | – |
| Hybrid binary | .682 | .528 | .503 | .446 | .238 | .571 | .567 | – |
| ESMC three-state | .711 | .576 | .498 | .453 | .229 | .607 | .550 | – |
| Hybrid three-state | .678 | .529 | .503 | .447 | .240 | .570 | .572 | – |
| Hybrid XGBoost | .667 | .499 | .404 | .435 | .210 | .531 | .558 | – |
| Hybrid bilinear | .598 | .517 | .460 | .446 | .194 | .507 | .636 | – |
| Hybrid siamese | .620 | .556 | .473 | .487 | .253 | .543 | .518 | – |
| MINT ZS | .555 | .512 | .513 | .446 | .158 | .491 | .490 | – |
| MINT three-state | .438 | .567 | .501 | .510 | .232 | **.635** | **.685** | – |
| LogiCA | .628 | .548 | .490 | .481 | .177 | .476 | .465 | – |
| SaProt ZS | .498 | .526 | .533 | .493 | .153 | – | .532 | .515 |
| PRODIGY+SASA | .633 | .566 | .562 | **.546** | .252 | – | .546 | .578 |
| ProteinMPNN | .572 | .604 | **.616** | .490 | .212 | – | .527 | .610 |
| AntiFold | .497 | .502 | .503 | .489 | .215 | – | .589 | .523 |
| ESM-IF1 | .461 | .565 | .574 | .533 | .278 | – | .492 | .591 |
| SaProt three-state | **.754** | .552 | .490 | .516 | .252 | – | .462 | .607 |
| ANTIPASTI | .667 | .606 | .528 | .509 | .195 | – | .395 | .632 |
| GearBind | .634 | .575 | .552 | .535 | .272 | – | .639 | .603 |
| WALLE-Affinity | .523 | .554 | .491 | .474 | .209 | – | .475 | .570 |
| Node-LogiCA | .660 | **.673** | .583 | .511 | .231 | – | .524 | **.673** |

<sup>†</sup>The archived scores give .186 under the tie order described in Table S25.
Hybrid denotes ESMC+AbLang2+LLR. Rules separate the random reference, 20 sequence predictors and 10 structural predictors. Dashes denote inapplicable inputs. Bold marks the highest observed score within this inventory. The two additional scalar controls are reported separately in Tables S18, S25, S26 and S27.

## I Reproducibility and limitations

### I.1 Data availability and reproducibility

The resources linked on the first page include curated measurements, structural inputs, benchmark partitions, reference implementations and aggregate scores. The analyses use release 7 of the measurements and release 1 of the co-folded structures. Tables S9 and S10 specify the required inputs and reference coverage.

The released summaries support comparisons of model scores and resampling of Track 2A panels. They provide the random regret benchmarks but do not specify the exact sampling procedure used to estimate them. Exact reconstruction of the historical runs is limited by the absence of individual out-of-fold predictions, complete feature-coverage masks for the selection cohorts and individual transfer fold assignments. We report the structural workload in Appendix C. Complete hardware and accelerator-hour records are unavailable.

### I.2 Limitations and scope of interpretation

#### Coverage and measurement uncertainty

Established oncology receptors and viral surface glycoproteins account for a large share of the available measurements. Sampling ceilings and equal target weights limit the influence of large campaigns but cannot supply missing biological diversity. Within-platform affinity measurements provide the strongest replicate support for the neutral margin. For other readouts, the margins define operational conventions whose experimental resolution can differ by platform.

#### Molecular novelty and prior exposure

Joint holdouts control specified forms of sequence overlap within the benchmark. Related folds and interfaces can remain across partitions, and external models may have encountered test molecules or structures during pretraining. The neutralization and escape evaluations cover only two and one eligible antigen groups, respectively. Their lineage holdouts support comparisons within those domains.

#### Dependence and statistical uncertainty

Several predictors share encoders or training data. Many pairwise comparisons involve the same predictor. Reversal counts and rank correlations therefore describe this reference suite. The leading maturation estimates have overlapping cluster-bootstrap intervals. Screening intervals quantify variation across the general panels, while matched design comparisons lack corresponding panel-level uncertainty. We examine the dependence between selection tracks in Appendix H.

#### Retrospective selection

The measured panels can omit failed expression, unquantified non-binders and candidates that were never assayed. Precision and regret are conditional on the available outcomes. The design evaluation does not establish an improvement over the generators’ own rankings. Prospective studies that record all attempted candidates are needed to estimate yield for an entire experimental campaign.

### I.3 Responsible use and licensing

AbRank contains experimentally characterized protein sequences and biochemical and functional measurements. The records contain no patient identifiers or human-subject data. The benchmark is intended for defensive biomedical research. Retrospective performance on published viral measurements does not establish the safety or efficacy of prospective applications. Use of these data remains subject to appropriate biosafety review.

AbRank’s contributions to the dataset are licensed under CC BY-NC-SA 4.0. The software is released under the MIT license. Each upstream source retains its own terms (Table S36).

**Table S36:**
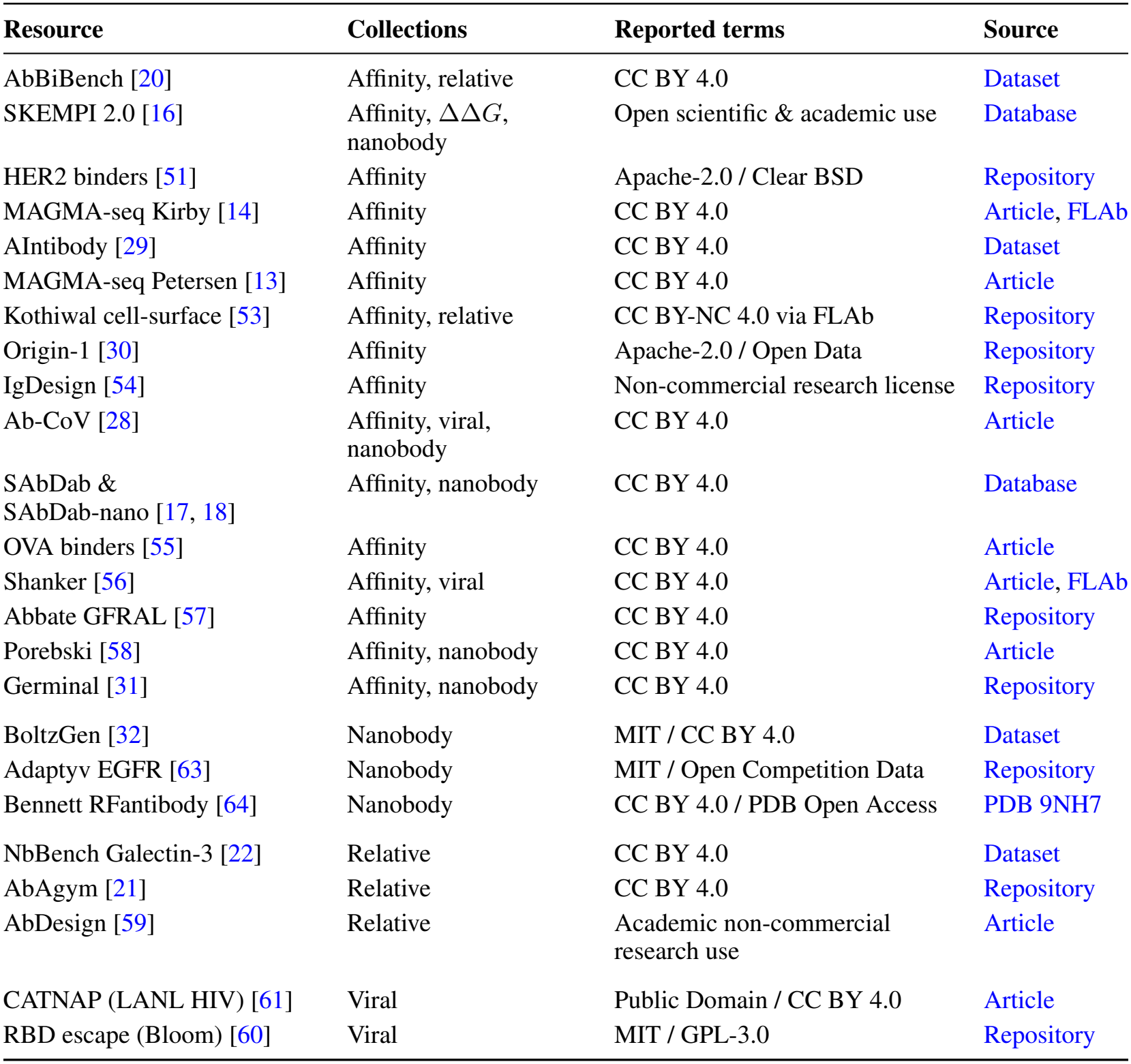
Sources and reported terms of use. The 24 resources contribute to one or more collections in Table S1. Affinity denotes paired-chain *K_d_* and nanobody denotes single-domain *K_d_*. Relative and viral refer to relative experimental readouts and functional viral measurements, respectively. The final column links to the resource or its publication.

